# When Do Benchmark Rankings Survive Scrutiny? Identifiability, Leakage, and Estimand Sensitivity in Multi-Source siRNA Potency Prediction

**DOI:** 10.64898/2026.12.30.777652

**Authors:** Bowen Liu, Deyou Tang

**Affiliations:** School of Mathematics, South China University of Technology; School of Software Engineering, South China University of Technology

**Keywords:** siRNA efficacy, benchmark evaluation, data leakage, identifiability, estimands, model selection

## Abstract

In small interfering RNA (siRNA) drug discovery, predictors help prioritize duplexes for experimental testing. Large studies can dominate pooled error estimates and influence which predictors advance to independent evaluation. Our five-step protocol audits source and dose coverage, record representation, split isolation and model selection. For fixed predictions on the same records, a shortlist remains uniquely selected under every mixture of specified weighting rules if and only if each selected model has lower mean absolute error than every excluded model under each rule. After finding duplex representation errors in a locked analysis, we retrospectively re-evaluated five models on 31,139 `CMsiRNAdb` records. As weighting shifted from patent families to sequence clusters, the two-model shortlist changed at about 8.2% cluster weight and the winner at 21.2%. Under equal family weights, omitting a single-record family from scoring changed the winner without establishing a material advantage. Among five eligible predictors on 3,051 `siRBench` records, one led across all mixtures of record, study and cluster weights. Its smallest lead was about 0.06 percentage points. Omitting one study reversed the record-weighted choice. Our open-source tool `bench-audit` compares rankings. We recommend reporting the minimum selection margin and identifying groups whose omission changes the choice.

**Key Points:**

- Specify whether the decision concerns one winner, a shortlist or the full ranking.
- Check which sources can be compared and which sequence clusters cross the split.
- Report the smallest lead over excluded models across the intended mean absolute error (MAE) weightings.
- Identify groups whose omission changes the choice and assess material advantage separately.

## 1 Introduction

A laboratory needs a predictor to prioritize small interfering RNA (siRNA) duplexes for experimental testing. A public benchmark lists several models in order of their average prediction error. If the laboratory can evaluate two of them independently, should it take the top two? If it can evaluate only one, how secure is the winner’s lead?

The answer depends on what the laboratory expects to screen. A patent reporting thousands of closely related duplexes can dominate the average error across records. Giving each patent family the same total weight lets a small program count as much as a large one. A team seeking broad sequence coverage might give each sequence neighborhood equal weight. Each choice defines an estimand, the average error the benchmark is meant to represent.

The public `CMsiRNAdb` database pools inhibition measurements across chemical modifications, assay systems, doses and patent filings [1]. Without a chain of shared doses connecting two sources, their effects are confounded with dose in an additive model. A benchmark that combines two distinct conjugates into one record can assess a prediction of their mean inhibition, but cannot tell a laboratory whether the model ranks the two conjugates correctly. Closely related sequences can also link training and test sets.

DataSAIL and SpanSeq construct splits to reduce similarity across partitions [2, 3]. Other audits have traced distortions in benchmark scores to data representation, shortcuts and evaluation code [4, 5]. These checks can improve a benchmark, but a well-isolated test set still leaves open the question of which observations should count most. As in studies with informative cluster size [6], averaging over individuals or groups can target different populations [7].

Even knowing how often models change rank may tell the laboratory little about its choice. A swap between second and third place changes a two-model shortlist while leaving the winner in place. A swap between first and second has the opposite effect. A count of reversals treats these events alike.

Our five-step protocol connects the design of a benchmark to the decision it supports. We identify which sources can be compared at the observed doses and calculate how many development records each fold must exclude to isolate its test clusters. For fixed predictions, we ask when a proposed shortlist survives changes in weighting, how small its lead can become and which groups can change the selection. Because differences in mean absolute error are linear in the weights, a finite set of comparisons gives the smallest gap between selected and excluded models over all mixtures of the specified rules.

Our starting point was a comparison conducted under a locked statistical analysis plan (SAP). An audit later uncovered two errors in how our software represented duplexes. We preserved the locked results and rebuilt the evaluation retrospectively. We assessed the consequences of that rebuild separately from the effects of rescoring fixed predictions. We then used third-party predictions from `siRBench` [8] to ask whether weighting could also change the shortlist without changing the winner on a different benchmark.

## 2 Materials and methods

### 2.1 Overview of the five-step audit

Here, potency prediction means predicting percentage inhibition at a specified dose. This measure of siRNA efficacy alone cannot identify a concentration–response curve or an IC_50_. We report mean absolute error (MAE) in percentage points (pp).

Three questions guide the audit (Figure 1).

**Figure 1:**
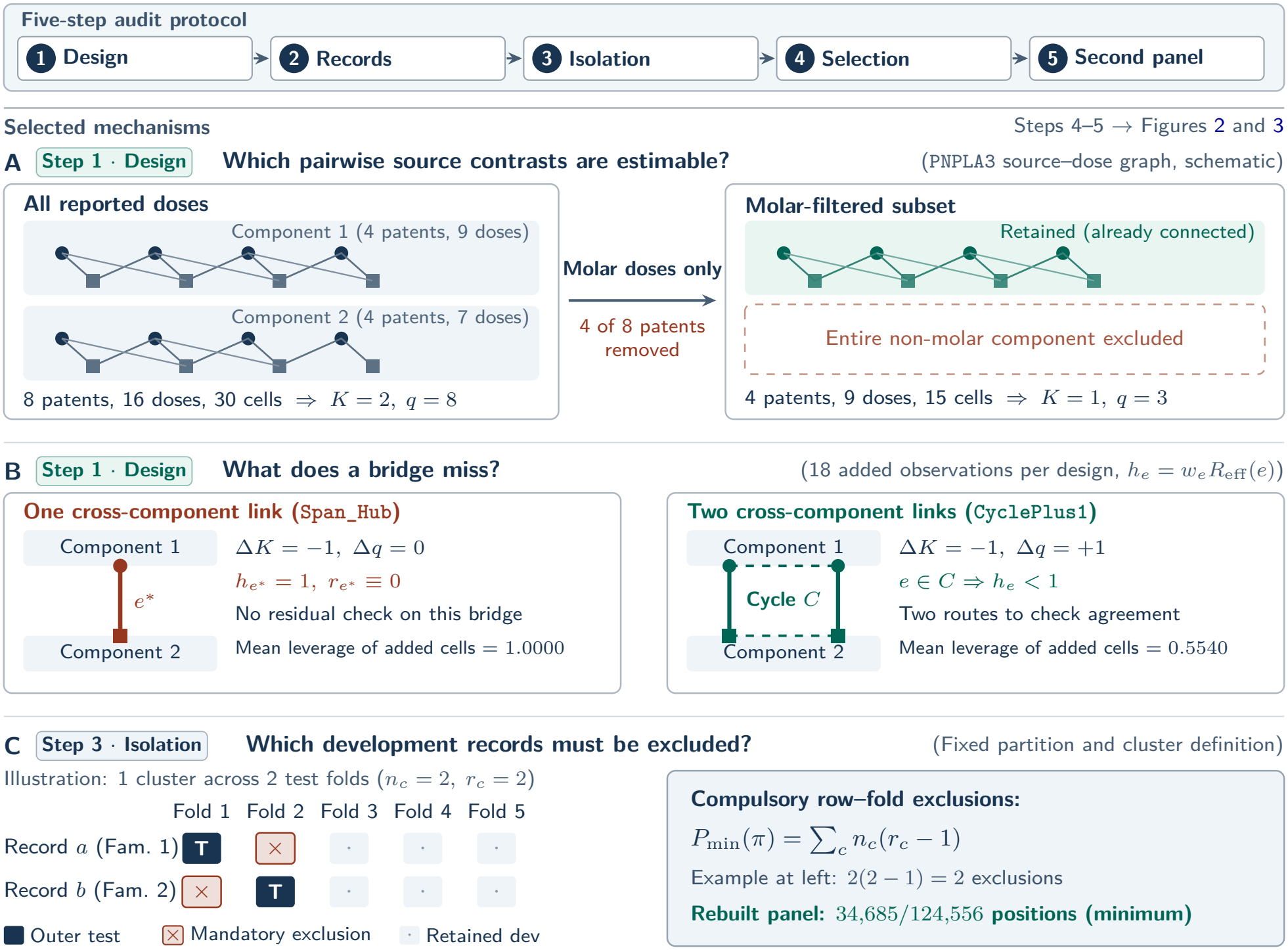
What can the benchmark compare? (A) Circles represent patents and squares represent doses. Restricting `PNPLA3` to molar doses removes four patents. (B) Simulated links retain all eight. A single bridge has unit leverage and zero cell-mean residual under unpenalized weighted least squares. A second link closes a cycle. (C) In the example, two records in one sequence cluster force two development exclusions across folds. **Alt text:** Filtering removes one component. One simulated link joins both components, and two links create a cycle. A fold matrix marks two compulsory exclusions.

#### Which comparisons do the data support?

Steps 1 and 2 examine the source–dose design and what each processed record represents.

#### What does a test fold hold out?

Step 3 checks whether related sequences cross the split and produces predictions for all models on the same test records.

#### Which selections survive?

In Step 4 we vary the scoring weights, measure the smallest lead over excluded models and identify groups whose omission changes the choice. We illustrate Steps 1–4 with `CMsiRNAdb`. In Step 5 we repeat the selection audit on a second prediction table from `siRBench`.

### 2.2 What comparisons can the data support?

#### Step 1. Check the observation design

If two patents report inhibition at different doses, how can we distinguish a source difference from a dose effect? A shared dose gives a direct comparison. A chain of shared doses through other patents can also suffice (Figure 1A).

For each target, draw a bipartite graph linking sources to the doses they report. Here each source is a patent and each edge represents one observed source–dose cell. For source *i*, dose *j* and replicate *k*, consider the additive model *y*_*ijk*_ = *α*_*i*_ + *β*_*j*_ + *ε*_*ijk*_. Within a connected component, adding a constant to all source effects and subtracting it from all dose effects preserves every fitted value. Conversely, any changes *u*_*i*_, *v*_*j*_ that preserve the fit must satisfy *u*_*i*_ + *v*_*j*_ = 0 on each observed edge. Following a path forces the same change at every source and its opposite at every dose. Each component therefore contributes exactly one undetermined shift. With *K* components, the design matrix *D* has dim ker *D* = *K*. A pairwise source contrast is estimable if and only if both sources lie in the same component [9, 10].

Connecting *K* components requires at least *K*−1 new source–dose cells because each can reduce the component count by at most one. If jointly feasible links span all components, *K* − 1 suffice. Each link in such a minimum set is a bridge. With *E* observed cells, |*I*| sources and |*J*| doses, the number of independent cycles is *q = E −* |*I*| *−* |*J*| *+ K*. Adding a bridge increases *E* by one and reduces *K* by one, leaving *q* unchanged.

A bridge connects sources without providing a check on the new comparison. To see why, remove the bridge and consider the two sides separately. Shifting source and dose effects in opposite directions on one side preserves every internal fit. When we restore the bridge, we can choose the shift to fit its cell mean exactly. In unpenalized least squares with positive cell weights, the bridge therefore has leverage 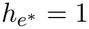 and zero cell-mean residual, even for a large interaction confined to that cell. A second route closes a cycle and gives each edge on that cycle leverage below one (Figure 1B).

We used the patent data to assess connectivity and redundancy. To test additivity in a controlled experiment with *N* observations, we can compare departures from the additive fit with variation among replicates in the same cell. Let *SS*_lack_ be the residual sum of squares of the cell means weighted by replicate counts and *SS*_pure_ the within-cell sum of squares. Under additivity,

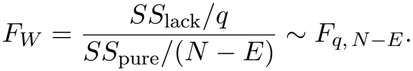

The additive fit leaves *q* degrees of freedom for lack of fit. Replication supplies *N* − *E* for pure error. With independent Gaussian errors of common variance and a shared mean within each cell, the two residual components are orthogonal and hence independent. The exact test requires *q* ≥ 1 and *N > E*. An interaction confined to bridges leaves the null distribution of *F*_*W*_ unchanged (proofs in Supplementary Note S2, simulations in Note S4). A single bridge can make a source contrast estimable, but even with replication this test needs a second path to detect an interaction confined to that cell (Figure 1B).

#### Step 2. Audit records before grouping

Even an estimable comparison depends on what counts as a distinct observation. Check the label range and dose units, then inspect records that become indistinguishable after parsing. For prediction, we required positive molar doses and excluded inhibition values outside [0, 100], including mildly negative readings that may reflect assay variability (Supplementary Note S4.2). In the locked analysis, our parser shifted base positions near an abasic site and truncation displaced cross-strand edges. We revised base extraction and antiparallel alignment.

We averaged inhibition over records with the same grouping key, defined by patent, strand sequences, modifications and assay conditions (Supplementary Note S6.1). This removed dependence on file order but could obscure chemical differences. If two distinct conjugates share a key, exchanging their unequal inhibition values reverses their order but leaves their mean unchanged. The mean alone cannot reveal which conjugate was more active. Trace merged records back to their chemical descriptions before interpreting a family-level result. When families receive equal weight, counting the average as one record can affect model selection (Section 3.2).

### 2.3 From isolated folds to matched predictions

#### Step 3. Define and verify isolation

To hold out entire patent families, we first had to infer which patents belonged together. We linked patents sharing a title of at least eight characters or at least five distinct guide sequences. We used no inhibition values to infer these links. Connected components defined the families. We then linked these families to the doses they reported. We retained the component with the most families and assigned each family in it to one of five test folds (Supplementary Note S6.1).

Duplexes in different families may still share long sequence segments. To detect such overlap, we collected every contiguous 15-base segment (15-mer) from the guide and passenger strands of each record. We pooled segments from the cleaned sequences and their revised representations. We linked records sharing any of these 15-mers. Connected components of these links defined the sequence clusters. In each fold we removed all development records that belonged to a test cluster.

We count exclusions in row–fold positions. Each record belongs to one outer test fold, but its cluster may span several. Let *n*_*c*_ be the number of records in cluster *c* and *r*_*c*_ the number of outer test folds it reaches under partition *π*. Each record is already in the test set once. It must be removed from development in each of the other *r*_*c*_ − 1 folds that test a member of its cluster. Thus

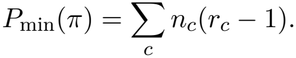

Removing exactly these positions leaves no development record in a test cluster, so the bound is attainable. Two records in a two-member cluster assigned to different test folds force two exclusions, one in each direction (Figure 1C). A deletion count can equal the bound even if the wrong records were removed. Verify isolation directly before claiming minimality for the fixed partition and cluster definition (Supplementary Note S2.4).

#### Generating matched predictions

We applied five compact predictors to the same folds so we could examine how scoring affects model selection. B3 is a multilayer perceptron on summary features and B4 processes positions along each strand. M1 is a graph model with cross-strand edges. M2 masks chemical features at the nodes and merges backbone relations. M3 removes cross-strand messages. M1 and M3 differ in both connectivity and active capacity, so their comparison cannot isolate the biological value of a single relation.

For each fold, we used the same nine seeds across models. For each seed we reserved about 15% of the remaining clusters for validation and selected the epoch with the lowest validation MAE. We standardized tabular and dose covariates using the entire outer development set, including validation covariates. The outer test records contributed to neither standardization nor epoch selection. We scored out-of-fold predictions separately by seed and averaged the scores (Supplementary Note S6 and Table S21).

### 2.4 When does a shortlist survive reweighting?

#### Step 4. Choose the scoring unit and audit the selection

Two laboratories can start with the same prediction table and give different weights to the errors. Equal-Row MAE gives every record the same weight, preserving the observed assay mix. Equal-Family MAE averages the within-family MAEs, giving each inferred patent family equal weight. Equal-Cluster MAE does the same for sequence neighborhoods. Choose the primary rule to reflect intended use and specify how many models can advance.

For any two weighting rules on the same records, denote the MAE of model *m* by *L*_*m*_(0) and *L*_*m*_(1). With fixed predictions, assigning fraction *λ* of the score to the second rule gives

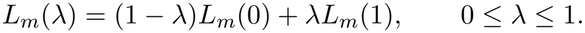

A pairwise gap is affine in *λ*. Its sign is strictly preserved on the closed interval exactly when its endpoint values have the same nonzero sign. For endpoints with opposite signs, the tie occurs at *λ*^*∗*^ = *d*(0)*/*[*d*(0) − *d*(1)], where *d* is the gap for that pair. A tie between two shortlisted models leaves membership intact. A tie at the cutoff removes the unique choice.

**Selection rule for fixed predictions**

Fix the competing models and a proposed top-*k* set *S* with *k* ≥ 1 and at least one model outside *S*. Let *W* be a nonempty finite set of nonnegative weight vectors on the same records, each summing to one. For model *m, L*_*m*_(*w*) averages its fixed absolute errors with weights *w*. At each rule, compare the largest MAE among selected models with the smallest among excluded models. The smallest signed gap is

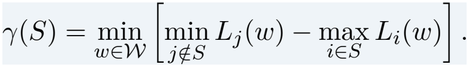

The convex hull conv(*W*) consists of all mixtures of the specified rules. The minimum signed gap for *S* over this hull is exactly *γ*(*S*). Thus, *S* remains uniquely selected throughout the hull if and only if *γ*(*S*) *>* 0. A positive margin means that under every such mixture, even the weakest shortlisted model beats the strongest excluded one. Zero marks a tie at the cutoff under at least one rule. A negative value means an excluded model beats a selected one under at least one rule.

To see why checking *W* suffices, fix a selected model and an excluded rival. Under any mixture, the rival’s MAE minus the selected model’s MAE is a weighted average of their gaps under the specified rules. It cannot fall below the smallest of those gaps. This holds for every such pair, and each specified rule itself belongs to the hull. The closest rival may change along the way (Supplementary Note S6.2). A single winner must beat every rival. A strict full ranking requires every pair to retain its order.

#### Influence of individual families

Changing the scoring unit can move two model pairs in opposite directions. To explain the shift, let *d*_*g*_ denote the first model’s MAE minus the second model’s MAE within family *g*. Let *n*_*g*_ be the family size and 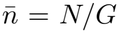 the mean size across *G* families with *N* records in total. Write Δ_macro_ for the equal-family mean of these differences and Δ_row_ for their size-weighted mean. With predictions fixed,

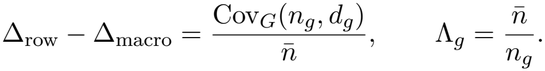

Expanding the covariance with divisor *G* gives the first identity. A negative value means the first model fares relatively better in larger families, so weighting by records moves the comparison in its favor. The ratio Λ_*g*_ gives each record’s weight under Equal-Family scoring relative to Equal-Row scoring. We can calculate this leverage ratio before fitting. The direction of the shift depends on the errors for the specific model pair. The same reasoning applies to clusters if we regroup the records by sequence.

To measure a family’s influence, omit it from Equal-Family scoring while keeping predictions fixed. For *G >* 1 families, let Δ_*−g*_ denote the contrast after omission. Rearranging the family mean gives

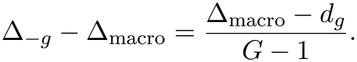

Even a family with high weight per record may have little influence if its contrast is close to the overall mean. For each omission, we separately track changes in shortlist membership, the winner, the sign of a specified contrast and its interval-based decision.

#### Evidence for a material advantage

A model can lead under every weighting by a very small amount. The selection margin *γ*(*S*) measures the smallest gap at the cutoff. It does not quantify uncertainty or tell us how large an advantage would justify switching models. The criterion applies to unrounded MAEs. Medians and refitted models require separate checks.

The historical SAP specified two family-weighted comparisons and an operational tolerance of *δ*_0_ = 0.50 pp for model selection. We retained this tolerance to interpret the rebuilt results. It has no presumed clinical significance. For a difference in MAE (first model minus second), an interval entirely below −0.50 pp supports a material advantage for the first model. An interval entirely above +0.50 pp supports a material disadvantage. An interval strictly inside the band supports practical equivalence. Otherwise the decision is inconclusive.

We report two-sided marginal 97.5% paired *t*_8_ intervals assuming the nine paired seed differences are independent and identically distributed Gaussian variables. The Bonferroni guarantee of at least 95% joint coverage applies only to the two original prespecified comparisons. All comparisons on the rebuilt panel are exploratory. We chose B3 versus B4 after examining the rankings. Intervals describe training variation conditional on the observed benchmark and splits. They do not account for sampling new families or selecting a contrast after inspection, and they give no simultaneous coverage guarantee across weights.

### 2.5 Selection on a second benchmark

#### Step 5. Repeat the selection audit

We can repeat the audit with different predictors and sources because the criterion requires only matched losses and specified weights within each panel. We used the grouped test predictions released with `siRBench` v4 for unmodified siRNAs. We retained the five predictors eligible for its primary ranking, excluding two with reported training overlap. We compared equal weights for records, source studies and sequence clusters (Figure 3).

We then omitted each study in turn, retaining the predictions and renormalizing record or study weights. We checked whether the original winner still led. This measures sensitivity to the composition of the test panel without retraining. A separate analysis of historical checkpoints distinguishes zero-shot prediction from supervised recalibration, which requires target labels (Supplementary Note S5).

## 3 Results

### 3.1 Comparability of patents and isolation of test records

When we included all reported doses, the patent–dose graph was disconnected for seven of the 13 targets in `CMsiRNAdb`. For `PNPLA3`, 30 observed cells across eight patents and 16 dose conditions formed two components with eight independent cycles. Restricting the graph to molar doses left four patents, nine conditions and 15 cells. The remaining patents were already connected. The restriction removed the entire second component and reduced the cycle rank to three (Figure 1A).

We simulated additional measurements to connect the two groups while retaining all eight patents. On the original graph, allocating 18 observations to one bridging cell connected both components while leaving the cycle rank at eight. Splitting the same budget across two links raised it to nine. Mean leverage across the added cells fell from 1.0000 to 0.5540 (Supplementary Table S4). The additional cycle allowed a check of agreement between routes (Figure 1B).

The simulations concerned `PNPLA3` alone. Within a target, the additive model cannot estimate differences in patent effects across disconnected components. We needed no such contrast to measure prediction error on the observed records pooled across targets in Step 3. The rebuilt panel contained 31,139 records in 48 inferred patent families and 1,189 duplex sequence clusters. The recorded purge removed 34,685 development row–fold positions, the minimum under the declared partition and component rule. The execution report showed no remaining 15-mer overlap between retained development and outer test records. From the archived outer assignments we independently verified family isolation and recovered the same minimum deletion count. The original inner memberships were not archived. Deterministic reconstruction of all 45 fold–seed splits yielded zero cluster overlap between fitting and validation sets (Supplementary Note S6.3).

### 3.2 The shortlist changed before the winner

We next held the predictions from all 225 fits fixed to distinguish changes in scoring from changes in training. B4 had the lowest mean MAE under both family and row weighting. The choice of a second predictor depended on the scoring unit. M3 ranked second under family weighting and B3 under row weighting. Under cluster weighting B3 led, followed by M1. Across the three MAE rankings, 7*/*10 distinct model pairs changed order at least once.

How secure was B4’s lead between the family and row endpoints? Under family weighting, B4 led M3 by 0.1006 pp. Under row weighting its closest rival was B3, only 0.0188 pp behind. Over all mixtures of these two rules, *γ*({B4}) ≈ +0.0188 pp. For the family shortlist {B4, M3} the selection margin was −0.0508 pp. Under row weighting, B3 beat M3 by that amount. Reporting only the gap between second and third place would have given a positive value under both rules and concealed the change in membership. We calculated these differences from the unrounded scores underlying Supplementary Table S21.

Giving larger families more influence narrowed the B3 minus B4 difference from +0.1672 to +0.0188 pp without changing its sign. The covariance term in Step 4 was therefore about −0.1484 pp.

Switching from family to cluster weighting changed the winner (Figure 2A). For B3 minus B4 the family difference was +0.1672 pp and the cluster difference was −0.6223 pp. Setting their weighted average to zero puts the crossover at approximately 21.2% cluster weight. Checking the other models confirmed that B3 and B4 tied for first place there. We calculated all crossings post hoc from the unrounded endpoint scores.

**Figure 2:**
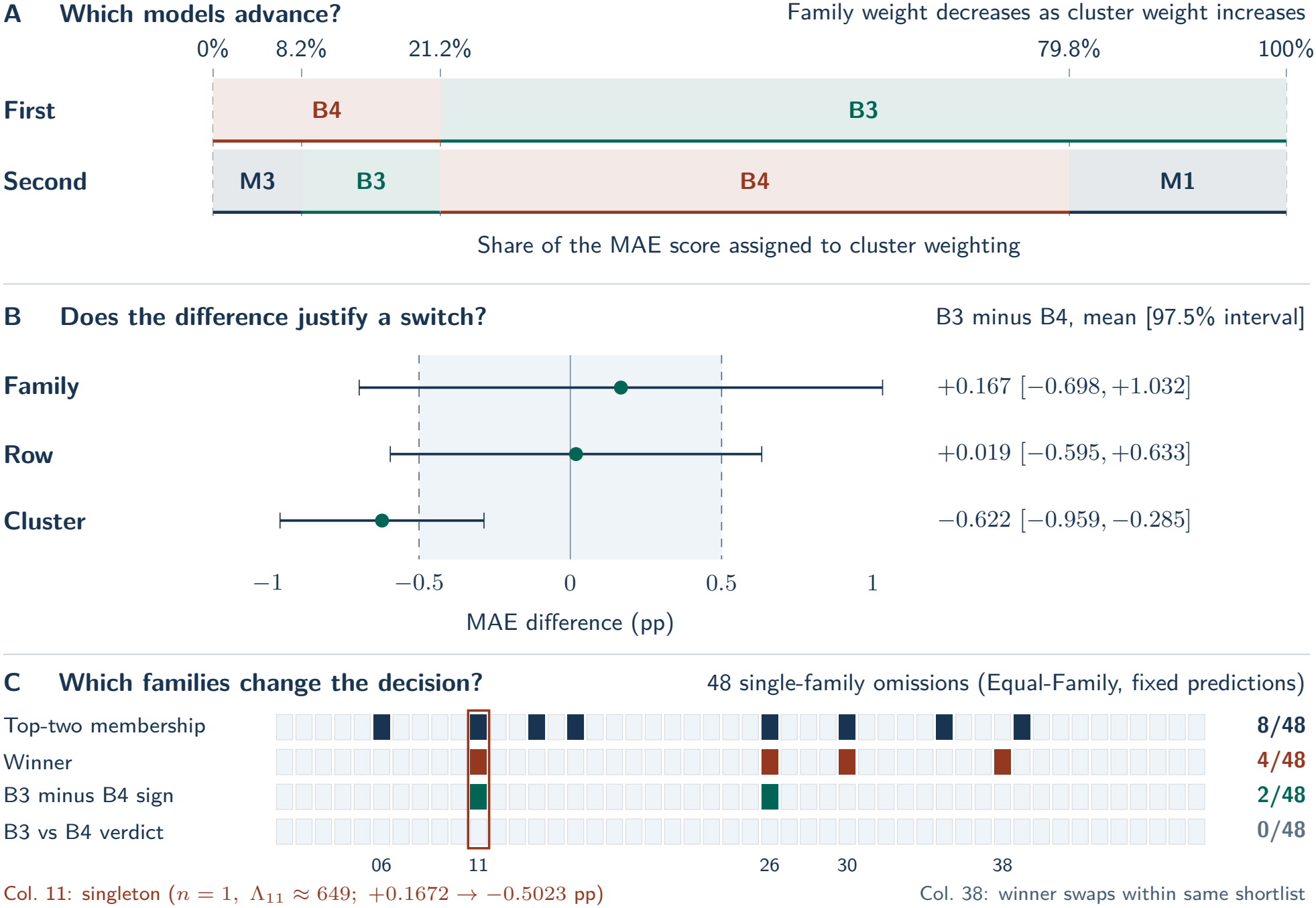
The shortlist changes before the winner. (A) Each marked boundary is a tie. The middle crossing exchanges first and second place. (B) Negative differences favor B3. The shaded band marks the operational tolerance of ± 0.50 percentage points. Row weighting lies outside the path in A. Intervals are exploratory and conditional on the rebuilt panel. (C) Each column omits one family from scoring with predictions fixed. Filled cells indicate changes from the full panel. **Alt text:** B3 enters the shortlist before taking first place. Only the cluster interval excludes zero. Omitting family 38 changes the winner within the same shortlist. All 48 B3 versus B4 decisions remain inconclusive.

**Figure 3:**
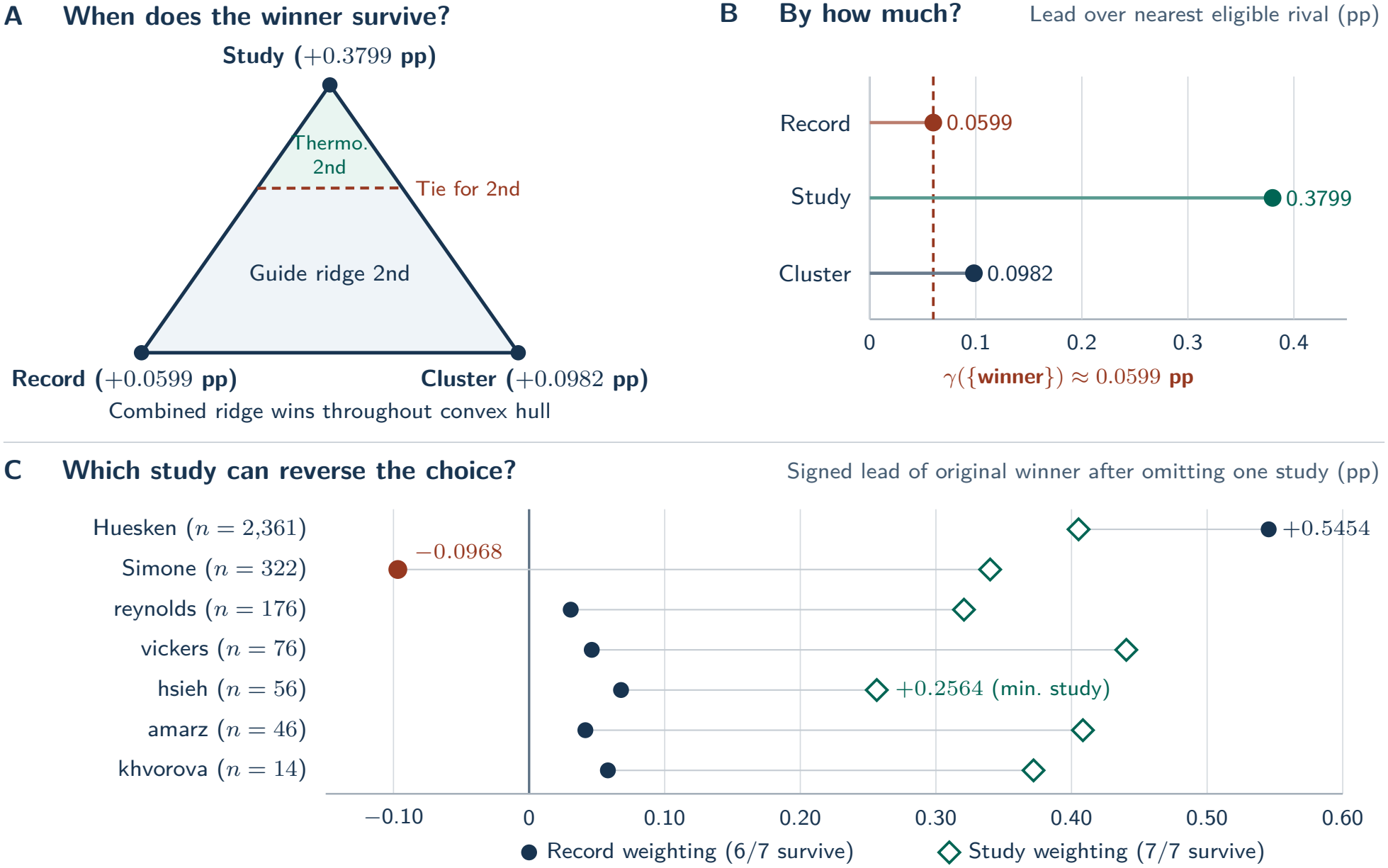
A narrow win across weightings can depend on one study. (A) Each point represents a mixture of three scoring rules for the five eligible `siRBench` predictors. The line marks a tie for second. (B) The smallest lead occurs under record weighting. (C) Each row omits one study from scoring. The signed lead equals the best rival’s mean absolute error minus that of the original winner, in percentage points. Negative values indicate a new winner. **Alt text:** One predictor wins throughout the triangle. The runner-up changes. Only omission of Simone reverses the record-weighted lead.

The first change in the two-model shortlist came earlier, at about 8.2%, when B3 overtook M3. At 15%, for example, B4 still led but the shortlist already contained B3. At about 79.8%, M1 replaced B4 in the top two. These rounded percentages describe how we weighted the score. They do not estimate the prevalence of any biological subgroup. Of six pairwise crossings, only three affected the winner or the top two (Supplementary Note S6.2). At the middle of these three crossings, the winner changed but the shortlist stayed the same.

To examine how individual families contributed to the B3 minus B4 contrast (Figure 2B), we returned to equal family weights and omitted one family at a time from scoring (Figure 2C).

#### How a small family changes the choice

Two distinct conjugates from patent `CN114685585A`, `GLY-Ac` and `GLY-iBu`, shared a normalized record key. Averaging their inhibition measurements yielded the sole evaluation record in one inferred patent family. Equal-Family weighting gave this record approximately 649 times its row weight. Omitting this family from scoring alone changed the B3 minus B4 difference from +0.1672 to −0.5023 pp and moved B3 from third to first. The same omission increased the M1 minus B4 difference from +0.1743 to +0.2846 pp. The shifts thus had opposite signs. For B3 minus B4 the change of −0.6695 pp took the point estimate below −0.50 pp, yet its 97.5% interval [−1.0999, +0.0953] pp still included zero.

Across the 48 omissions from Equal-Family scoring, the shortlist changed in 8*/*48 cases and the winner in 4*/*48 (Figure 2C). Omitting family 38 put M3 first while retaining both shortlisted models. Omitting family 06 changed the shortlist while B4 remained first. The B3 minus B4 difference changed sign in 2*/*48 cases. Its materiality decision remained inconclusive in all 48. The 47 non-singleton omissions gave point estimates from −0.0779 to +0.4825 pp (Supplementary Note S6.1).

### 3.3 Why rank and statistical evidence can diverge

B3 and B4 switched order, but the evidence for a material advantage remained inconclusive under all three rules. The cluster-weighted interval for B3 minus B4 excluded zero but crossed −0.50 pp (Figure 2B).

Rescoring the locked predictions changed the decision even though M1 still trailed B4. The family-weighted gap was +1.136 pp, with the entire interval above +0.50 pp. Under row weighting the gap fell to +0.155 pp and the interval crossed both tolerance limits (Supplementary Note S5.3).

Neither original family-weighted decision survived the rebuild (Table 1). Both intervals had been above +0.50 pp. Both now spanned zero and +0.50 pp, so the comparisons were inconclusive. Neither established equivalence. The joint rebuild precludes attributing the change to any one repair.

**Table 1:** Do the original decisions survive rebuilding? Equal-Family MAE differences in pp, with marginal 97.5% paired intervals across nine seeds. Positive values favor the comparator. Family membership, representation, outcome aggregation and splits changed together. Each column compares models within its own panel.

| Contrast | Original locked analysis | Retrospective reanalysis |
|---|---|---|
| M1 − B4 | +1.1357 [+0.5888, +1.6826] | +0.1743 [−0.3831, +0.7317] |
| M1 − M3 | +1.0820 [+0.5828, +1.5811] | +0.0737 [−0.4310, +0.5784] |
| Both comparisons | Material inferiority of M1 | Inconclusive |

### 3.4 A stable winner and a changing shortlist on the second benchmark

We next asked whether weighting by study would also affect the choice of a second predictor. In the `siRBench` grouped test panel, one of seven studies contributed 2,361 of 3,051 records. Among the five eligible predictors, the ridge model combining guide and thermodynamic features achieved the lowest MAE under record, study and sequence-cluster weighting. The guide-only and thermodynamic-only ridge models exchanged second and third place between record and study weighting (Table S12).

The combined ridge model led its nearest eligible rival by 0.0599 pp under record weighting, 0.3799 pp under study weighting and 0.0982 pp under cluster weighting. The smallest of these leads gives *γ* ≈ 0.0599 pp across their convex hull (Figure 3A,B). The guide-only and thermodynamic-only models tie along a line inside the triangle. Crossing it changes the shortlist while preserving the winner.

Every mixture of these three rules assigns positive weight to each study. Omitting a study puts zero weight on all its records and takes the comparison outside that hull. With predictions fixed, the combined model retained first place in 7*/*7 omissions under study weighting, with a minimum lead of 0.2564 pp. Under record weighting it retained first place in 6*/*7 (Figure 3C).

The reversal came from a smaller study. Omitting the largest study, `Huesken`, widened the record-weighted lead to 0.5454 pp. Removing `Simone` (*n* = 322) put the guide-only ridge model first by 0.0968 pp. Within-study concordance placed the MAE winner third (Table S12). This last comparison changes the metric itself and falls outside the MAE guarantee.

## 4 Discussion

### When do benchmark rankings survive scrutiny?

With fixed predictions, a shortlist remains the unique choice across all mixtures of the specified MAE weights exactly when each selected model beats every excluded rival under each rule. The boundary depends on how many models can advance. On both benchmarks, moving from equal record weights to equal family or study weights preserved the winner and changed the second choice. Reporting only the winner would have hidden that change.

At the middle crossing in Figure 2A, B3 overtook B4 without changing the shortlist. Only the team with one slot would reconsider its choice. A laboratory expecting the observed mix of records may favor row weighting. One seeking balanced performance across sequence neighborhoods may prefer cluster weighting. A different shortlist may be appropriate when the intended screening population changes. Specify the primary weighting rule before examining the scores.

### Reweighting and study omission

On `siRBench`, every mixture gave each study positive weight, so the guarantee of a stable winner did not cover study omissions. The largest shift in the record-weighted lead came from omitting `Huesken`, which widened the gap. Omitting `Simone` produced a smaller shift in the opposite direction, enough to change the winner (Figure 3C). An audit that examined only the largest source would have missed the reversal.

### Leverage and influence

On the patent benchmark, we could flag a potentially influential family even before fitting. Two chemically distinct conjugates contributed to a single record that carried the weight of an entire family. The family size told us how much weight the record carried. Only the observed errors revealed that removing it would move two model contrasts in opposite directions. No weighting scheme can recover the lost ordering of the conjugates. Check the chemical descriptions and the intended unit of evaluation before deciding whether exclusion is justified. A rank change alone supplies no reason to discard a record.

### What evidence justifies a switch?

B3 and B4 exchanged first place without resolving whether either held a material advantage. In the locked analysis, changing from family to row weighting preserved the order of M1 and B4 but weakened the evidence against M1. The row-weighted interval no longer supported a claim of material inferiority. Keeping the locked record alongside the retrospective analysis also shows which decisions depended on the evaluation pipeline. Reproducing the original scores would have left the representation errors in place.

### Applying the protocol

The open-source `bench-audit` tool is available on `PyPI` as `benchlint`. Before fitting, use `design` to check source–dose connectivity, `contract` to flag out-of-range values and shared items, and `leverage` to quantify each group’s weight. After fitting, match test identifiers and outcomes across runs. Use `bench-audit rankings` to compare rankings and identify the groups whose omission most affects pairwise differences in group-averaged MAE. We computed *γ*(*S*) separately from the resulting scores (Supplementary Notes S3 and S6.2).

### Scope

In the historical analysis, we assessed computational reproducibility by rerunning three models and comparing aggregate errors. To examine one aspect of replicability, we asked whether the same decision pattern recurred with different predictors on a second benchmark. Reweighting and group omission tested robustness within each panel. Our study covers compact predictors in a single domain. Pretraining overlap and input requirements complicate comparisons with larger models such as OligoFormer [8, 11]. These audits cannot establish performance in a new assay or exclude overlap outside the declared sequence rule. Our retrospective analysis leaves open whether preregistering the checks helps teams allocate experimental resources.

## 5 Conclusion

A recommendation to evaluate one predictor can survive a change in weighting that alters a two-model shortlist. For each proposed selection, report the competing models, the number of places available and the scoring rules. Give the minimum selection margin, identify groups whose omission changes the choice and assess the evidence for a material advantage separately.

## Data and code availability

The SAP, historical predictions, software, rebuilt split and raw-input SHA-256 manifests, canonical training script, and numerical summary of the retrospective reanalysis are at https://github.com/MatFaye/lab. The public seed-level scores reproduce the weighting path and intervals for the three MAE rules, and `make verify-arm-c-splits` certifies outer five-fold family isolation and the outer-test-derived minimum purge (*P*_min_ = 34,685*/*124,556). The 21 MB row-level rebuilt prediction archive (1,401,255 out-of-fold predictions) is deposited under companion Zenodo dataset concept DOI `10.5281/zenodo.25760332` (linked to the software concept DOI `10.5281/zenodo.25621488`) and can be replayed with `make replay-arm-c`; runtime inner fitting and validation memberships were not archived row by row, but `reviewer/reconstruct_arm_c_inner_splits.py` deterministically reconstructs all 45 fold–seed inner splits with zero cluster overlap (summarized in `arm_c_inner_splits_reconstructed_summary.csv`, labeled `reconstructed`). The historical v1.2.2 archive is `10.5281/zenodo.25652557`. The companion software is at https://github.com/MatFaye/bench-audit. Inputs are public `CMsiRNAdb` [1] and `siRBench` v4 [12].

## Acknowledgements and Use of Generative AI Tools

Generative AI tools assisted with code implementation, unit testing, numerical cross-checks, manuscript revision and diagram coding (Supplementary Note S3). The authors conceived the study, supervised and reviewed the AI-assisted work, and take responsibility for the analyses and manuscript.

## Supplementary material

### Guide to the evidence

For the rebuilt panel and the shortlist calculation, go directly to Note S6 and Table S21. For the second benchmark, see Table S12. Notes S1–S5 preserve the historical designs, mathematical results, software instructions and sensitivity analyses. The original family and cluster labels refer to that earlier panel unless explicitly stated otherwise.

## Supplementary Note S1: Roster Reconciliation and Secondary Track 2 Audit

### Benchmark A (CMsiRNAdb)

The full 69.55 MB public TSV [1] contains 43,153 raw records deduplicating by unique ID to 43,078 distinct rows across 90 patents and 13 clinical targets (68 duplicate IDs, zero `Inhibition` conflicts; Supplementary Note S1.1). Cleaning (`S0`→`S2`) removes 5,076 negative-inhibition rows (worst outlier: −7,103,597% in `CN115176007A`), retaining 38,002 in-range [0, 100] rows. Validity gates then define `S1` (59 molar-unit patents), `S5` (25,221 standard rows), and `S5_mod` (31,138 audited rows on Windows; 31,139 on Linux). The Windows merge retained a truncated bulk record over its complete per-gene copy. The truncated record failed validity filtering (Supplementary Note S1.1). Patents are grouped into *G* = 45 operationally inferred patent families via Union-Find (shared title ≥8 chars, ≥5 antisense sequences, or exact antisense with matching rounded inhibition; dropping the inhibition rule yields 48 families and leaves `FAM_10` unchanged; Supplementary Note S1.1), and sequences into *C* = 1,253 15-mer Union-Find clusters.

### Benchmark B (Authoritative Zenodo v4 siRBench, *N* = 4,098)

We retrieved the authoritative Zenodo v4 archive (`doi:10.5281/zenodo.23457018` [12], `corrected-v1/records_features.csv`; *N* = 4,098 unmodified *in vitro* records), which adds 762 records and replaces 611 relative to the legacy Hugging Face mirror (3,947 rows; Supplementary Note S1.2). Cross-panel 15-mer screening against `CMsiRNAdb` flagged 4 overlapping rows (0.10%), leaving a guide-15-mer-disjoint zero-shot subset of *N*_*B*_ = 4,094 records.

### S1.1 CMsiRNAdb One-Row Roster Provenance Reconciliation (31,138 vs. 31,139)

The locked SAP specifies 31,139 rows from the full 69.55 MB Linux TSV (used in Ridge Experiment 1), whereas the Windows RTX 4080 runs (neural Extension A, Gate 3, and Arm A/B) evaluated 31,138 rows (roster ID SHA-256 `546af921`…). The 18,857,727-byte Windows bulk file matches the SHA-256 of the corresponding prefix of the 69,550,545-byte full export. The partial file ends inside field 17 of 26 of record 10,908 (`PNPLA3, CN115176007A, FAM_12, 011-04-02-03888-1n-24h-32.32`). The merge read the bulk file first and then 12 gene files (43,078 unique IDs). First-ID retention skipped the complete copy at record 1,722 of the `PNPLA3` file. The truncated entry lacked concentration and inhibition and failed the `S5_mod` filter. Neither copy contained an embedded newline. The cause of truncation is unknown. File digests are in `ae2_a5_provenance_audit.json` and the CPU replay script. Because the Linux (31,139 rows; 34,371 purged positions) and Windows (31,138 rows; 34,406 purged positions) rosters differ slightly in fold composition and purge counts, the confirmatory numerical verdict is conditional on the executed 31,138-row Windows roster rather than assumed invariant to this 1/31,139 (0.0032%) roster difference. Crucially, the affected record belongs to the large family `FAM_12` (*n*_12_ = 5,792 rows on Windows vs. 5,793 on Linux, rather than the singleton `FAM_10`), so it represents 0.017% of `FAM_12` and carries an Equal-Family weight share of only (1*/*45)*/*5,793 = 3.8×10^*−*6^. Empirically, our zero-tuning `B3_MLP_SeqMod` run on the 31,139-row macOS/Linux roster matches the 31,138-row locked Windows archive within 0.085 pp Equal-Family (22.495 ± 0.474 vs. 22.580± 0.438 pp) and 0.094 pp Equal-Row (24.231 ± 0.261 vs. 24.137 pp), well inside the seed SD. Because the 3.8×10^*−*6^ bound governs direct evaluation weight only and does not bound retraining, fold-reassignment, or hardware differences, we retain the conditional 31,138-row interpretation rather than claiming invariance across rosters. *Patent-family grouping sensitivity (no inhibition-matching rule)*. Dropping the third Union-Find merge criterion (exact antisense sequence with matching rounded inhibition) splits only three of the 45 families (`FAM_01: CN101484588B/CN109957567B; FAM_17`: the `K4` matching pair `CN116940681A/WO2023109935A1; FAM_38: WO2023175091A2` separated from `WO2023049871A2/WO2023154900A2`), yielding 48 families while leaving the singleton `FAM_10 (CN114685585A`, *n* = 1) unchanged (weight 1*/*48 = 2.083%, Λ_10_ = 648.71×). Reweighting the frozen Track 1 out-of-fold predictions under this 48-family partition (without refitting) shifts `M1` − `B4` from +1.1357 [+0.5888, +1.6826] to +1.0271 [+0.4851, +1.5691] pp and `M1` − `M3` from +1.0820 [+0.5828, +1.5811] to +0.9884 [+0.4322, +1.5446] pp, preserving the positive direction while illustrating sensitivity near the +0.50 pp confirmatory margin. *Raw ID deduplication and analytical-unit replicate audit*. The full TSV has 43,468 lines including the header and quoted line breaks, 43,153 records and 43,078 unique non-empty IDs (68 duplicate IDs dropping 75 excess rows; column conflicts occur only in `Time_of_administration` [63], SD [25], and `The_name_of_double_helix` [1], with zero `Inhibition` conflicts). For `PNPLA3`, one ID at 8 and 22 days counts once. Excluding 1,696 missing doses from 11,896 IDs leaves 10,200 observations, including 1,740 negative values before outcome filtering. Prior to first-row-wins analytical-unit deduplication across all targets (`ukey` over patent, cleaned strands, modification strings, normalized dose, cell type, and administration time), 32,542 valid molar [0, 100] rows reduce to 31,139 unique keys (dropping 1,403 rows); all 1,316 multi-row `ukey` groups (2,719 rows) exhibit differing `Inhibition` values (within-group range: median 11.46, mean 17.13, P90 39.59, max 87.28 pp; 627 groups differ in `The_name_of_double_helix` and 689 share the same name).

### S1.2 siRBench Archive Reconciliation (Zenodo v4 4,098 vs. Hugging Face 3,947)

A line-by-line comparison between Zenodo v4 (`corrected-v1/records_features.csv`, *N* = 4,098) and Hugging Face `dimostzim/siRBench-data` (2,776 + 275 + 896 = 3,947) identified 762 Zenodo-only records (`Takayuki`: 702 with `sequence_correction`, plus 60 additional `hela_aligned` records: `Shabalina` 45, `ui-tei` 10, `harborth` 5) replacing 611 legacy Hugging Face rows (net +151). All historical transfer metrics (Table S19) use the authoritative 4,098-row Zenodo v4 release.

### S1.3 Secondary Track 2 Three-Population Transparency, Provenance Timeline, and Ridge *λ*

In Track 2 the archived outer-split roster records only the combined development set, that is the fitting rows together with the inner validation rows. We therefore reconstructed each seed’s 15% 15-mer-isolated inner validation holdout deterministically from the released prediction and split exports, and verified every fold size and the per-fold maximum number of missing families (0, 2, 2, 1, 4) against the split certificates. Three families (`FAM_08, FAM_19, FAM_10`) lacked development support, and five more lost fitting support in at least one fold–seed combination, so 37 of 45 families had support throughout. The sensitivity analysis excludes only the 41 affected family–fold–seed combinations, retaining 278,073 of 280,242 row–seed pairs per model and 41–42 families per seed, with hierarchical weights recomputed within each seed (Table S1). The chronological decision timeline was: (1) viewing the single `M2` console progress line during initial GPU training (`fold=0 seed=127 ep=16 ho_mae=21.66`; in the released trainer `ho_mae` logs outer-test MAE at the validation-selected epoch, though historical launch provenance is unlogged, so the SAP conservatively discloses it as potential held-out exposure and forbids using it for any selection); (2) locking the pre-unblinding SAP (finalized `2026-12-24T08:49:26Z` in the SAP record and deposited at `2026-12-24 08:49:30 UTC`) fixing all primary contrasts, margins, and models before inspecting completed 450-run outputs; (3) re-running Track 1 (`M1, M2, B4`) to archive frozen checkpoints; and (4) first accessing `siRBench` labels for zero-shot evaluation and cross-fitted L1 recalibration. Execution provenance is established by the archived `stage5_oof_predictions.csv.gz, stage5_split_rosters.csv.gz, and stage5_split_certificates.json`, whereas raw per-run GPU console logs are not archived. Experiment 1 fixed Ridge penalties a priori across arms (*λ* = 25 for `B1`, 50 for `B2`) without arm-specific tuning. In an additional Track 1 pooling diagnostic, the constant training-median baseline `B0_ConstMedian` (27.618 pp) shows a negative pooled out-of-fold Spearman correlation of −0.2165 even though its within-fold rank correlation is undefined (`NA`), a leave-family-out Simpson artifact; similarly, within-fold Spearman advantage over `B3` attenuates from Track 2 to Track 1 (`M3`−`B3`: +0.0292 → +0.0055; `M1`−`B3`: +0.0235 → +0.0010).

**Table S1:** Secondary Track 2 comparisons (pp). The singleton deletion and the support restriction answer different questions. With seed-specific fitting support, descriptive hierarchical differences were −1.1018 for `M1`−`B4` and −1.9525 for `M1`−`M2`. Track 1 uses family-macro weighting.

| **Contrast** | **Track 2 Full (45 fam)** | **Track 2 excl.** FAM_10 **(44 fam)** | **Track 1 Reference (45 fam)** |
|---|---|---|---|
| M1 − B4 | −0.088 (Inconclusive) | −0.940 [−1.331, −0.550] (desc.) | +1.136 [+0.589, +1.683] (Conf. Inf.) |
| M1 − M2 | −0.930 [−1.778, −0.082] (desc.) | −1.699 [−2.194, −1.203] (desc.) | +0.036 [−0.515, +0.587] (Inconclusive) |

**Table S2:**
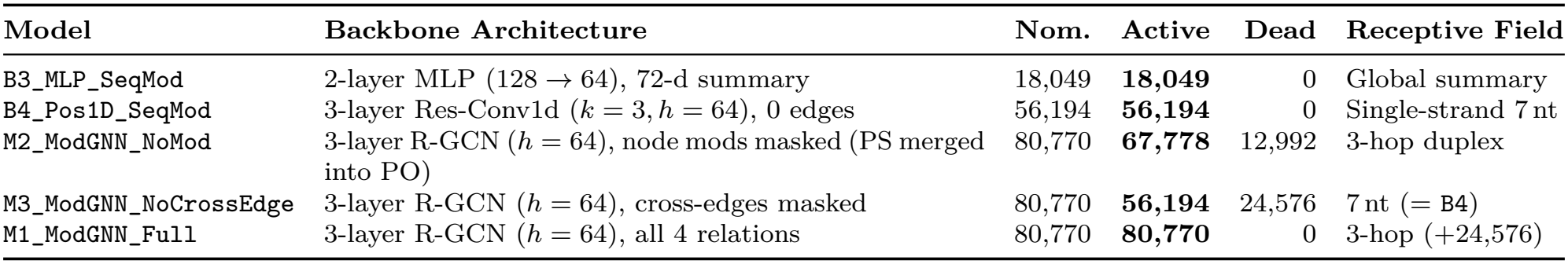
Five-model architecture comparison in the original panel. All neural rungs consume the identical [50, 22] per-position tensor (or its 72-d summary for `B3`). `B4` and `M3` match exactly in active parameters and receptive field.

## Supplementary Note S2: Complete Proofs and Design Intuition

The theorem statements and proofs use the notation of the unified mathematical compendium (`MATHEMATICAL_FRAMEWORK_UNIFIED_20261224.md` in `MatFaye/lab`, which also collects extended derivations and worked boundary examples).

### Gate 1: Bipartite Identifiability and Redundant-Cycle Design

Building on classical network fixed-effects and optimal-design theory [9, 10], we restate standard identifiability, spanning-forest, and lack-of-fit results in bipartite graph language as practical experimental-design diagnostics (proofs and extended design intuition in Supplementary Note S2). Consider the source×dose bipartite graph *G*_sc_ = (*I* ⊔ *J, E*) with |*I*| sources, |*J*| dose conditions, *E* observed cells, *K* connected components, and cycle rank *q* = *E* − |*I*| − |*J*| + *K*.

#### Theorem 1

(Connectedness and Gauge Invariance). *Under the additive source*×*dose model y*_*ijk*_ = *α*_*i*_ + *β*_*j*_ + *ε*_*ijk*_ *(y* = *Dθ* + *ε, θ* = (*α*^*⊤*^, *β*^*⊤*^)^*⊤*^), dim ker(*D*) = *K. Every pairwise source contrast* 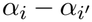 *and dose contrast* 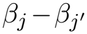*is linearly estimable if and only if K* = 1. *(Proof: Supplementary Note S2*.*1*.)

*Joint feature-absorption boundary*. Under *y* = *Dθ* + *Xγ* + *ε* with covariates *X* ∈ ℝ^*N×p*^, unbiased estimability of *a*^*⊤*^*θ* requires 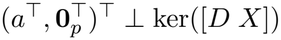, so *K* = 1 is necessary but not sufficient whenever source-specific protocols lie in col(*X*) (Supplementary Note S2.2).

#### Theorem 2

(Effective-Resistance Variance and Cut-Edge Blindness). *Let B be the signed cell-incidence matrix of G*_sc_ (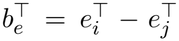 *for e* = (*i, j*), *ϕ* = (*α*^*⊤*^, −*β*^*⊤*^)^*⊤*^*) and L* = *B*^*⊤*^*WB the cell-count weighted Laplacian (W* = diag(*n*_*e*_) *under independent homoscedastic replicate errors with* 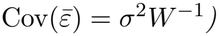*) with pseudoinverse L*^+^. *On a connected component (K* = 1*): (i) for b = e*_*u*_ *− e*_*v*_, 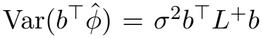 *and cell leverage* 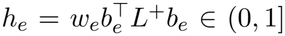 *(ii) any minimal spanning bridge (cut edge e*^*∗*^, Δ*q* = 0*) satisfies* 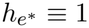 *with identically zero exact WLS residual—completely blind to source*×*dose interaction* 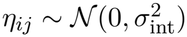 *(iii) an edge satisfies h*_*e*_ *<* 1 *if and only if it belongs to a cycle. Adding a cycle need not change the leverage of bridges elsewhere. A nonzero residual signal requires Q*_*W*_*W* ^1*/*2^*η*≠0, *with Q*_*W*_ *defined in Theorem 4. (Proof: Supplementary Note S2*.*3*.)

#### Theorem 3

(Minimum Anchor Budget for Full Identifiability). *Adding m* ≥ 0 *new anchor cells between existing vertices of a K-component graph G*_sc_ *leaves K*^*′*^ ≥max(1, *K*−*m*) *components, so gauge-invariant functionals keep codimension K*^*′*^ − 1 ≥ max(0, *K* −1 − *m*). *Form a graph on the original components, joining two whenever at least one scientifically admissible anchor cell connects them. Assuming these cells are jointly available, full connectivity is attainable exactly when this graph is connected. In that case a spanning tree achieves m* = *K* − 1, *the minimum. Every anchor in a minimum connecting set is a cut edge, leaving q*^*′*^ = *q unchanged. (Proof: Supplementary Note S2*.*8*.)

#### Theorem 4

(Exact Weighted Cycle-Space *F*-Test for Non-Additivity). *Let y*_*ek*_ = (*Bϕ*)_*e*_ + *η*_*e*_ + *ε*_*ek*_ *(k* = 1, …, *n*_*e*_ ≥ 1, *fixed* 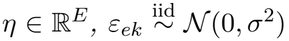*), N* = ∑_*e*_ *n*_*e*_, *and Q*_*W*_ = *I*_*E*_ − *W* ^1*/*2^*BL*^+^*B*^*⊤*^*W* ^½^ *(orthogonal projector onto W*^*−*1*/*2^ ker(*B*^*⊤*^), *rank q). Then: (i)* 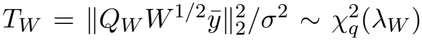 *with* 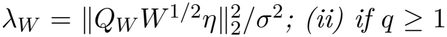 *and N > E, with pooled within-cell variance* 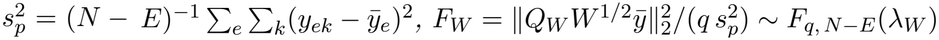 *exactly for arbitrary unbalanced W; (iii) λ*_*W*_ = 0 ⇔ *η* ∈ col(*B*). *(Proof: Supplementary Note S2*.*9*.)

#### Corollary 1

(Cut-Edge Blindness of the Cycle-Space Test). *If q* ≥ 1, *N > E and η is supported on cut edges of G*_sc_, *then Q*_*W*_ *W* ^1*/*2^*η* = 0 *and λ*_*W*_ = 0, *so the test F*_*W*_ *> F*_*q, N−E*; 1*−α*_ *has power exactly α for any such η. (Proof: Supplementary Note S2*.*9*.)

### Gate 2. Purge bound and historical deletion policies

Let *G*_FC_ denote the bipartite incidence graph between the *G* = 45 patent families and *C* = 1,253 15-mer clusters. For a fixed *F*-fold family partition *π* : *ℱ* → {1, …, *F*} in Track 1 (leave-patent-family-out CV), enforcing zero family overlap and zero declared antisense 15-mer cluster overlap requires purging at least

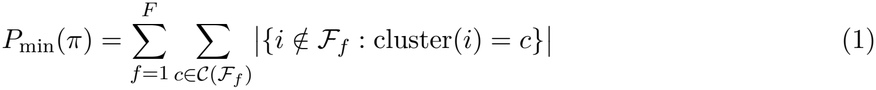

development row–fold positions (i ∉ *ℱ*_*f*_ abbreviates family(i) ∉ *ℱ*_*f*_; proof and tightness in Supplementary Note S2.4). After direct isolation checks, RealizedPurge −*P*_min_(*π*) = 0 certifies minimality solely for fixed *π* and the declared overlap relation (residual sense-strand overlap is audited in Note S5.6).

On a fixed outer test set *I*, we compare three training arms: `Original` (Δ_orig_, retaining overlap), `Purged` (Δ_purged_, removing the *m* overlapping rows), and `Matched` (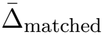, removing *m* randomly chosen non-overlapping rows so outer development counts match exactly, |*T*_matched_ | = |*T*_purged_|, though arm- and seed-varying 15% cluster-blocked inner validation produces unequal fitting counts in all 45 fold–seed pairs, by up to 1,665 rows; Supplementary Table S8):

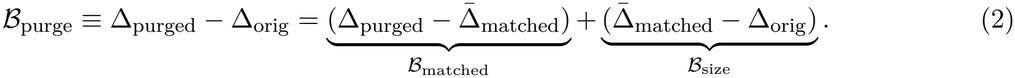

Ridge (`B2`−`B1`, 20 seeds) ran on the 31,139-row Linux roster, whereas neural contrasts (9 prime seeds/arm) and Gate 3 ran on the 31,138-row Windows roster (Supplementary Note S1.1). We interpret ℬ_matched_ strictly as a contrast between two equal-size deletion policies rather than ceteris paribus sample-size control [2].

### Gate 3. Historical SAP, model comparison and estimand algebra

#### Pre-Unblinding Lock and Measurement Instruments

All primary hypotheses, margins, and resampling streams were locked in a pre-unblinding SAP (`MatFaye/lab`, 24 December 2026) before completed 450-run outputs were unblinded, conservatively disclosing one prior console progress line for secondary model `M2_ModGNN_NoMod` (Supplementary Note S1.3). The original deterministic primary statistics were cross-checked in `sap_evaluator` (Supplementary Note S3).

The original design crossed five models with 2 tracks (Track 1: leave-family-out; Track 2: within-family cluster-blocked) × 5 folds × 9 prime seeds (101..139) under identical optimization (`SmoothL1Loss`(*β* = 0.08), `AdamW lr` = 1.5 × 10^*−*3^, weight decay 10^*−*3^, 40 epochs, cosine schedule, batch size 256, 15% 15-mer-isolated inner validation; architecture table in Supplementary Table S2). Positional models consume identical [50, 22] duplex tensors while `B3_MLP_SeqMod` (18,049 params) consumes a 72-d summary. `M3_ModGNN_NoCrossEdge` matches `B4_Pos1D_SeqMod` exactly in active parameters (56,194) and pre-pooling reach (7 nt), whereas `M1_ModGNN_Full` adds cross-strand R-GCN edges [13] jointly with +24,576 active parameters (3-hop duplex reach), making `M1` − `M3` a joint architecture ablation. `M2_ModGNN_NoMod` zeroes the 11 node-level chemical channels ([5:16]) and merges `BACKBONE_PS` into `BACKBONE_PO` after per-relation degree normalization, so we treat M2 as *node-modification-masked* rather than strictly modification-blind.

#### Conditional Confirmatory Rule

For the two primary Track 1 contrasts *j* ∈ {1, 2} (`M1` − `B4`, `M1` − `M3`), the confirmatory estimand is the conditional expected seed-level contrast *d*_*j*_(*H*) = *E*_*U*_ [*D*_*j*_ | *H*] given frozen benchmark *H* under Equal-Family weighting. Under i.i.d. Gaussian paired seed differences (*R* = 9), two-sided 97.5% marginal intervals (*t*_8,0.9875_ = 2.7515236) give Bonferroni simultaneous 95% coverage against practical margin *δ*_0_ = 0.50 pp (a prespecified operational tolerance for model selection, about 2% of a historical 25-pp MAE, not a biological threshold). *L*_*j*_ *>* +0.50 establishes `MATERIAL_INFERIORITY`, *U*_*j*_ *<* −0.50 `MATERIAL_SUPERIORITY`, [*L*_*j*_,*U*_*j*_] ⊂ (−0.50, +0.50) `PRACTICAL_EQUIVALENCE`, and otherwise `INCONCLUSIVE`.

#### Estimand Algebra and Leverage-Bounded EB Weighting

Let *n*_*g*_ and *d*_*g*_ denote row count and paired MAE contrast for family *g* ∈ {1, …, *G*}, with 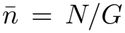. Equal-Row averages over observed rows. Equal-Family gives each inferred family the same share regardless of filing volume, and Equal-Cluster gives each sequence cluster the same share. Three identities govern weighting reversals and single-family leverage (derivations in Supplementary Notes S2.5–S2.7):

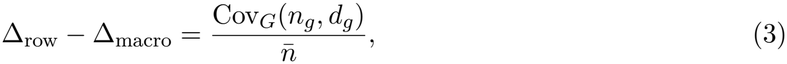

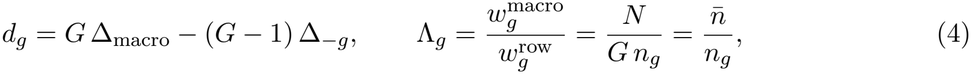

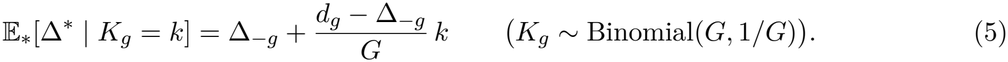

For two models with fixed predictions and family membership, let 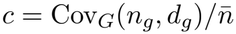. By Eq. (3), their strict MAE ordering survives a switch from Equal-Family to Equal-Row weighting if and only if

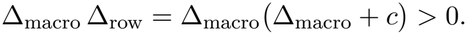

A negative product means reversal and zero means a tie under at least one weighting. When *c* opposes the original contrast, a reversal requires |*c*| *>* |Δ_macro_|. Use unrounded values. Inspect 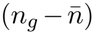(*d*_*g*_− Δ_macro_)*/N* for each family to locate the largest contributions to the shift (Supplementary Note S2.5). We calculate Equal-Cluster MAE and MedAE separately. Following Owen [14], we compare interval widths (paired *t*_8_, seed-only, family-only and crossed pigeonhole bootstrap, 20,000 draws) without decomposing variance additively.

To interpolate between Equal-Row and Equal-Family endpoints under a working precision model 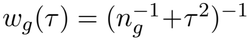, write share *s*_*g*_(*τ*) = *w*_*g*_(*τ*)*/* ∑_*h*_ *w*_*h*_(*τ*), leverage Λ_*g*_(*τ*) = *s*_*g*_(*τ*)*/*(*n*_*g*_*/N*), harmonic mean 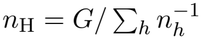, and size-biased mean 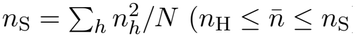.

##### Proposition 1

(Leverage-Bounded EB Weighting Interpolation). *Suppose the n*_*g*_ *are not all equal. (i) Each s*_*g*_(*τ*) *is continuous on τ* ^2^ ∈ [0, ∞] *with s*_*g*_(0) = *n*_*g*_*/N (Equal-Row) and s*_*g*_(∞) = 1*/G (Equal-Family). (ii)* 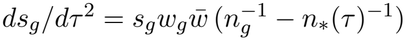 *where* 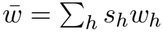*and* 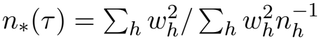 *decreases strictly from n*_S_ *to n*_H_. *(iii) s*_*g*_ *increases strictly when n*_*g*_ ≤ *n*_H_, *decreases strictly when n*_*g*_ ≥ *n*_S_, *and is strictly unimodal with an interior maximum exceeding* max(*n*_*g*_*/N*, 1*/G*) *when n*_H_ *< n*_*g*_ *< n*_S_. *(iv) For a singleton (n*_*g*_ = 1), Λ_*g*_(*τ*) = *Ns*_*g*_(*τ*) *increases strictly from* 1 *to* 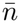, *so* Λ_*g*_(*τ*) *<* 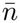 *for every finite τ* ^2^. *(Proof: Supplementary Note S2*.*10*.)

Proposition 1 bounds shares and leverage only, not bootstrap interval widths.

#### Design Intuition for Gate 1

Concretely, each patent acts as a laboratory and each dose as an assay condition. If two groups of patents never share a dose, a difference in readout between the groups could reflect either the patents or the doses, and the design cannot tell them apart (*K* ≥ 2, Theorem 1). The feature-absorption boundary adds that a connected graph is still not enough when a source-specific protocol is fully captured by the sequence or chemistry features. Theorem 2 concerns how the groups are connected: a minimal bridge is used up entirely in aligning the two groups, so its fitted value matches the observed cell mean and nothing remains to test additivity. Spending the same budget on a loop gives two separate routes between the groups that disagree in expectation whenever the interaction projects onto the cycle space. Theorems 3 and 4 thus separate two budgets: when a feasible spanning tree exists, identifiability costs *K*− 1 anchor cells (cut edges with *h*_*e*_ = 1 and no power beyond size *α* against bridge-confined non-additivity when the test exists; Corollary 1), while each further cell inside a connected component raises *q* by one and adds one degree of freedom to the cycle-space test.

### S2.1 Proof of Theorem 1 (Connectedness and Gauge Invariance)

*Restatement*. Under *y*_*ijk*_ = *α*_*i*_ + *β*_*j*_ + *ε*_*ijk*_ (*y* = *Dθ* + *ε, θ* = (*α*^*⊤*^, *β*^*⊤*^)^*⊤*^) on *G*_sc_ = (*I* ⊔ *J, E*) with *K* connected components, dim ker(*D*) = *K*, and every pairwise contrast 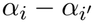 and 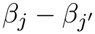 is linearly estimable iff *K* = 1.

*Proof*. A vector *θ* = (*α*^*⊤*^, *β*^*⊤*^)^*⊤*^ lies in ker(*D*) iff *α*_*i*_ + *β*_*j*_ = 0 for every observed edge (*i, j*) ∈ *E*, equivalently *α*_*i*_ = −*β*_*j*_ along every edge. Along any path in a connected component *c* ∈ {1, …, *K*} with vertex bipartition *I*_*c*_ ⊔ *J*_*c*_, this relation forces *α*_*i*_ = *t*_*c*_ for all *i* ∈ *I*_*c*_ and *β*_*j*_ = −*t*_*c*_ for all *j* ∈ *J*_*c*_ for a single scalar *t*_*c*_ ∈ R. Because distinct components share no edges, the scalars (*t*_1_, …, *t*_*K*_) vary freely, so ker(*D*) = span{*v*^(1)^, …, *v*^(*K*)^} where 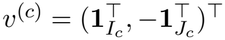, giving dim ker(*D*) = *K*. By the standard estimability criterion for linear models, a contrast *a*^*⊤*^*θ* is linearly estimable iff *a* ∈ row(*D*) = ker(*D*)^*⊥*^, i.e., *a*^*⊤*^*v*^(*c*)^ = 0 for all *c*. For 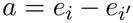 (*i,i*^*′*^ ∈ *I*), *a*^*⊤*^*v*^(*c*)^ = **1**{*i* ∈ *I*_*c*_} − **1**{*i*^*′*^ ∈ *I*_*c*_}, which vanishes for all *c* iff *i* and *i*^*′*^ lie in the same component (and analogously for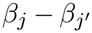). Hence all pairwise contrasts are estimable iff *K* = 1.

### S2.2 Derivation of the Joint Feature-Absorption Boundary

*Restatement*. Under *y* = *Dθ* + *Xγ* + *ε*, a contrast *a*^*⊤*^*θ* is unbiasedly estimable iff 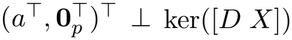.

*Proof*. Write the joint model as *y* = *Mψ* + *ε* with *M* = [*D X*] and *ψ* = (*θ*^*⊤*^, *γ*^*⊤*^)^*⊤*^. A linear functional *u*^*⊤*^*ψ* admits a linear unbiased estimator *w*^*⊤*^*y* iff *E*[*w*^*⊤*^*y*] = *w*^*⊤*^*Mψ* = *u*^*⊤*^*ψ* for all *ψ*, i.e., *u* ∈ row(*M*) = ker(*M*)^*⊥*^. Setting 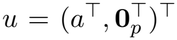 yields the stated equivalence. In particular, if a source indicator *d*_*i*_ lies in col(*X*) (say *d*_*i*_ = *Xδ*), then 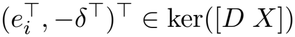, and any contrast *a*^*⊤*^*θ* with *a*_*i*_≠0 fails orthogonality to ker([*D X*]) even when *K* = 1.

### S2.3 Proof of Theorem 2 (Effective-Resistance Variance and Cut-Edge Blindness)

*Restatement*. Let *B* ∈ *ℝ*^*E×*(|*I*|+|*J*|)^ be the signed cell-incidence matrix 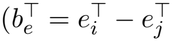 for *e* = (*i, j*)), *ϕ* = (*α*^*⊤*^, −*β*^*⊤*^)^*⊤*^, *W* = diag(*n*_*e*_) with diagonal entries *w*_*e*_ = *n*_*e*_, and *L* = *B*^*⊤*^*WB*. On a connected component (*K* = 1): (i) 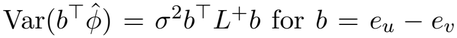 (ii) the cell-level leverage is 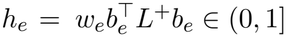 (iii) any cut edge *e*^∗^ satisfies 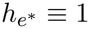 and has zero exact WLS residual; and (iv) any edge *e* belonging to a cycle satisfies *h*_*e*_ *<* 1, with non-zero expected cycle-space residual projection whenever the interaction vector *η* has a non-zero projection onto that cycle space.

*Proof*.

i. Reducing to cell means 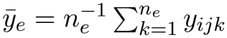 suffices for estimating *ϕ*: the cell-mean vector 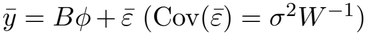 is a sufficient statistic under homoscedastic Gaussian errors, and WLS with *W* = diag(*n*_*e*_) reproduces the full-data BLUE. Exact WLS minimizes 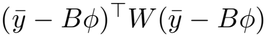, yielding normal equations 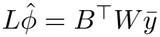. Because *K* = 1, ker(*L*) = ker(*W* ^1*/*2^*B*) = ker(*B*) = span(**1**) (by Theorem 1 under the sign change *ϕ* = (*α*^*⊤*^, −*β*^*⊤*^)^*⊤*^), so 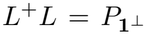, where 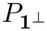 denotes the orthogonal projection onto **1**^*⊥*^. Any contrast *b = e*_*u*_*−e*_*v*_ satisfies *b*^*⊤*^**1** = 0, hence *b*^*⊤*^*L*^+^*L* = *b*^*⊤*^; therefore 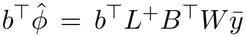 is invariant to the choice of solution, unbiased 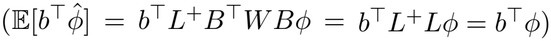, and has Gauss–Markov variance

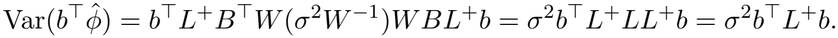
ii. The symmetrized WLS hat matrix *P* = *W* ^1*/*2^*BL*^+^*B*^*⊤*^*W* ^1*/*2^ is the orthogonal projection onto col(*W* ^1*/*2^*B*), so its *e*-th diagonal entry satisfies 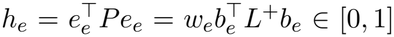 moreover *h*_*e*_ *>* 0 because 0 ≠ *b*_*e*_ ∈ col(*B*^*⊤*^) = col(*L*) (as *W* ≻ 0 implies col(*B*^*⊤*^*WB*) = col(*B*^*⊤*^)) and *L*^+^ ≻ 0 on col(*L*).
iii. If *e*^*∗*^ = (*u, v*) is a cut edge, deleting *e*^*∗*^ partitions the vertex set into two disconnected components *V*_1_ ∋ *u* and *V*_2_ ∋ *v*, giving 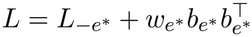, where 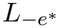 is the weighted Laplacian of *G*_sc_ with *e*^*∗*^ deleted. Define *z* ∈ R^|*I*|+|*J*|^ by *z*_*s*_ = 1 for *s* ∈ *V*_1_ and *z*_*s*_ = 0 for *s* ∈ *V*_2_. Every edge *e* ≠ *e*^*∗*^ lies wholly within *V*_1_ or *V*_2_, so 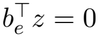 for all *e* ≠ *e*^*∗*^ and 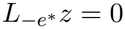, whereas 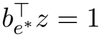 Hence 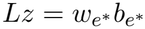, so 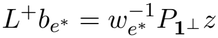. Because 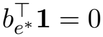,

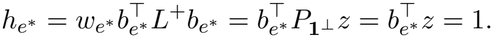

Since *P* is a symmetric projection with 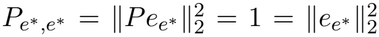, we have 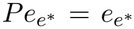. By symmetry of *P*, the *e*^*∗*^-th row of *P* is 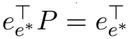 since *H* = *BL*^+^*B*^*⊤*^*W* = *W*^*−*1*/*2^*PW* ^1*/*2^, the *e*^*∗*^-th row of *H* equals 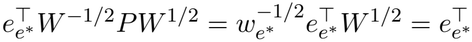. Thus 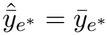 and the exact WLS residual 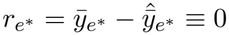 identically for every 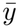, including under arbitrary interaction *η*.
iv. Conversely, if *e* belongs to a cycle *C* of *G*_sc_, let *ξ* ∈ *ℝ*^*E*^ be its signed edge-orientation vector (*ξ* ≠ 0, supp(*ξ*) ⊆ *C, ξ*_*e*_≠0, and *B*^*⊤*^*ξ* = 0, i.e., *ξ* ∈ ker(*B*^*⊤*^)). Then *W*^*−*1*/*2^*ξ* ∈ ker(*B*^*⊤*^*W* ^1*/*2^) = col(*W* ^1*/*2^*B*)^*⊥*^. If *h*_*e*_ = 1, then *e*_*e*_ ∈ col(*W* ^1*/*2^*B*) (as in (iii)), which would force 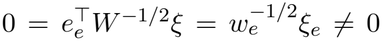,a contradiction; hence *h*_*e*_ *<* 1. Furthermore, under 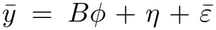 the WLS residual 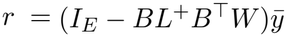 satisfies

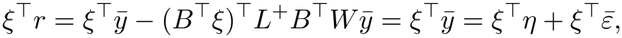

because *ξ*^*⊤*^*B* = 0. Therefore *E*[*ξ*^*⊤*^*r*] = *ξ*^*⊤*^*η*≠0 whenever *ξ*^*⊤*^*η*≠0.

### S2.4 Proof of Equation (1) (Exact Purge Lower Bound and Tightness)

*Restatement*. For a fixed *F*-fold family partition *π* : ℱ→ {1, …, *F*}, enforcing zero family overlap and zero 15-mer cluster overlap requires purging at least 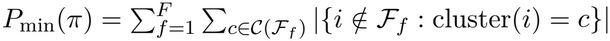 development row–fold positions, where *i* ranges over rows and *i* ∉ ℱ_*f*_ abbreviates family(*i*) ∉ *ℱ*_*f*_.

*Proof*. Fix fold *f* ∈ {1, …, *F*} with held-out family set *ℱ*_*f*_ and held-out cluster set C(*ℱ*_*f*_) = {cluster(*j*) : family(*j*) ∈ *ℱ*_*f*_}. Any development row *i* satisfies family(*i*) ∉ *ℱ*_*f*_, and zero cluster overlap with fold *f* requires removing every such row with cluster(*i*) ∈ *C*(*ℱ*_*f*_). Because each row belongs to a unique cluster, the sets {*i* ∉ *ℱ*_*f*_ : cluster(*i*) = *c*} are pairwise disjoint over *c* ∈ *C*(*ℱ*_*f*_), so fold *f* requires purging at least ∑_*c*∈_*C*(*ℱ*_*f*_) |{*i* ∉ *ℱ*_*f*_ : cluster(*i*) = *c*}| rows. Summing over all *F* disjoint folds yields *P*_min_(π). Tightness holds because removing exactly these row–fold positions leaves every retained development row *i* in fold *f* with both family(*i*) ∉ *ℱ*_*f*_ and cluster(*i*) ∉ *C*(*ℱ*_*f*_), achieving RealizedPurge = *P*_min_(π).

### S2.5 Derivation of Equation (3) (Exact Row-vs-Macro Covariance Identity)

*Restatement*. With 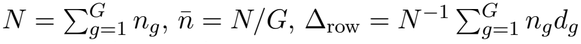 and 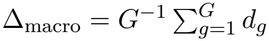 we have 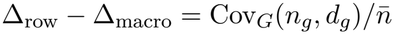.

*Proof*. By definition of the finite-population covariance across the *G* families,

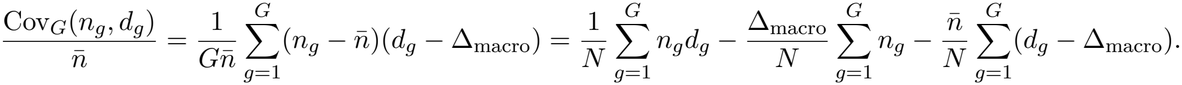

The second term equals −Δ_macro_ (since Σ _*g*_ *n*_*g*_ = *N*) and the third vanishes (since Σ _*g*_(*d*_*g*_−Δ_macro_) = 0), leaving Δ_row_ − Δ_macro_.

### S2.6 Derivation of Equation (4) (Exact LOFO Inversion and Weight Amplification)

*Restatement*. For any family *g* with Δ_*−g*_ = (*G* − 1)^*−*1^ Σ_*h* ≠ *g*_ *d*_*h*_, *d*_*g*_ = *G*Δ_macro_ − (*G* − 1)Δ_*−g*_ and 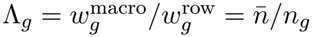.

*Proof*. Splitting the sum 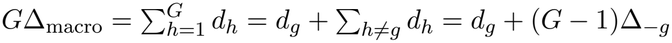 immediately gives 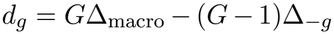. For weights, 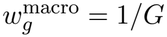 and 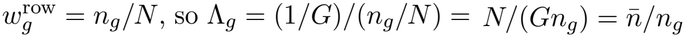.

### S2.7 Derivation of Equation (5) (Binomial Family-Bootstrap Multiplicity Law)

*Restatement*. Under nonparametric resampling of *G* families with replacement, the multiplicity of family *g* obeys *K*_*g*_ ~ Binomial(*G*, 1*/G*) and 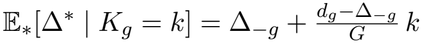.

*Proof*. Each of the *G* independent draws selects family *g* with probability 1*/G*, so *K*_*g*_ ~ Binomial(*G*, 1*/G*). Conditional on *K*_*g*_ = *k*, the remaining *G* − *k* draws are independent and uniform over {1, …, *G*} \ {*g*}, so each has conditional expectation Δ_*−g*_. By linearity of expectation,

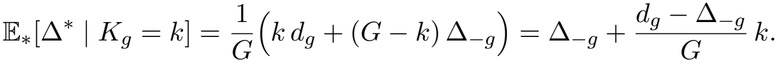

### S2.8 Proof of Theorem 3 (Minimum Anchor Budget for Full Identifiability)

*Restatement*. Adding *m* cells to a graph *G*_sc_ with *K* components, each containing an observed cell, leaves *K*^*′*^ ≥ max(1, *K* − *m*) components; all pairwise contrasts are estimable exactly when *K*^*′*^ = 1, which requires *m* ≥ *K* − 1. A jointly feasible spanning tree of the components achieves this bound with *K* − 1 anchors. Every anchor of a minimum set is a cut edge, so *q*^*′*^ = *q*.

*Proof*. Let *V* = |*I*|+|*J*| and 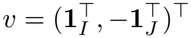. (a) *Lower bound*. A new cell (*i, j*) merges the components of *i* and *j* if they differ and changes no other component, so each anchor lowers the component count by at most one, and *m* anchors leave *K*^*′*^ ≥ max(1, *K* − *m*) components. For the augmented design *D*^*′*^, Theorem 1 gives dim ker(*D*^*′*^) = *K*^*′*^, and *v* ∈ ker(*D*^*′*^) because (*α*_*i*_ + 1) +(*β*_*j*_ − 1) = *α*_*i*_ + *β*_*j*_ on every cell. The estimable functionals row(*D*^*′*^) = ker(*D*^*′*^)^*⊥*^ therefore form a subspace of dimension *V* − *K*^*′*^ inside the gauge-invariant space *v*^*⊥*^ of dimension *V* − 1, with codimension *K*^*′*^ − 1 ≥ max(0, *K* − 1 − *m*). Every pairwise source contrast 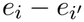 and condition contrast 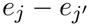 lies in *v*^*⊥*^, and by Theorem 1 all of them are estimable if and only if *K*^*′*^ = 1, which requires *m* ≥ *K* − 1.

*(b) Sufficiency with feasibility constraints*. Contract the original connected components. For each pair of components join them in the candidate graph if an admissible source–condition cell can link them. If this graph is disconnected, no subset of the admissible cells can connect it. Otherwise take a spanning tree and choose one feasible cell for each tree edge. In any order, each addition joins distinct components of the partial forest. Thus *K* − 1 additions suffice. This argument assumes that the selected cells are jointly feasible and that the original vertices are fixed.

*(c) Minimum anchors are cut edges*. Let A be any set of *K*−1 anchors with *K*^*′*^ = 1. Deleting one anchor *a* ∈ *A* leaves the original graph plus *K* − 2 anchors, which by (a) has at least two components, so *a* is a cut edge of the augmented graph. Anchors join existing vertices, so *q*^*′*^ = (*E* +*K* − 1) − *V* +1 = *E* − *V* + *K* = *q*. By Supplementary Note S2.3(iii) each such anchor has *h*_*e*_ = 1 and zero exact WLS residual, and by Corollary 1 it provides no power beyond size against departures supported only on these cut edges. Conversely, a cell added inside an already connected component raises *E* by one without changing *K*, and so raises *q* by exactly one.

### S2.9 Proof of Theorem 4 and Corollary 1 (Exact Weighted Cycle-Space *F*-Test and Cut-Edge Blindness)

*Restatement*. Under *y*_*ek*_ = (*Bϕ*)_*e*_ + *η*_*e*_ + *ε*_*ek*_ with Gaussian errors and arbitrary *n*_*e*_ ≥ 1, *Q*_*W*_ = *I*_*E*_ − *W* ^1*/*2^*BL*^+^*B*^*⊤*^*W* ^1*/*2^ has rank *q*, 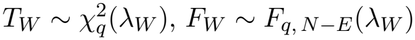 when *N > E*, and *λ*_*W*_ = 0 if and only if *η* ∈ col(*B*), in particular whenever *η* is supported on cut edges.

*Proof*. Let *A* = *W* ^1*/*2^*B*, so that *L* = *A*^*⊤*^*A* and *I*_*E*_ − *Q*_*W*_ = *AL*^+^*A*^*⊤*^. Because *L*^+^*L* is the orthogonal projector onto col(*L*) = row(*A*), we have *AL*^+^*L* = *A*; hence *AL*^+^*A*^*⊤*^ is symmetric and idempotent and fixes col(*A*), so it is the orthogonal projector onto col(*A*), and *Q*_*W*_ projects onto col(*A*)^*⊥*^ = ker(*A*^*⊤*^) = ker(*B*^*⊤*^*W* ^1*/*2^) = *W*^*−*1*/*2^ ker(*B*^*⊤*^). Since (*Bz*)_*e*_ = *z*_*i*_ − *z*_*j*_ vanishes for every cell exactly when *z* is constant on each component, dim ker(*B*) = *K*, and rank(*Q*_*W*_) = *E* − rank(*A*) = *E* − rank(*B*) = *E* − (|*I*| + |*J*| − *K*) = *q*.

i. The cell means satisfy 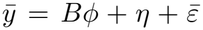 with independent 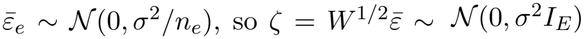. Since 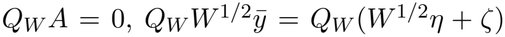. Write *Q*_*W*_ = *UU*^*⊤*^ with *U* ∈ ℝ^*E×q*^ and *U*^*⊤*^*U* = *I*_*q*_. Then 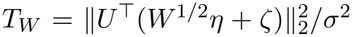 with *U*^*⊤*^(*W* ^1*/*2^*η* + *ζ*)*/σ* ~ N (*U*^*⊤*^*W* ^1*/*2^*η/σ, I*_*q*_), so 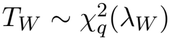 with 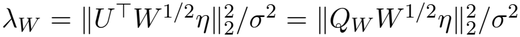. Note also that 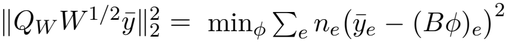 is the weighted residual sum of squares of the additive fit, so *F*_*W*_ is the classical lack-of-fit statistic.
ii. Within cell 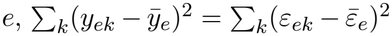 because (*Bϕ*)_*e*_ + *η*_*e*_ cancels; for a normal sample this sum is distributed as 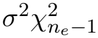 and is independent of 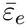 (it is zero when *n*_*e*_ = 1). Independence across cells gives 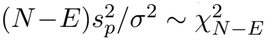, independent of 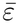 and hence of *T*_*W*_. Therefore 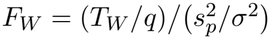 is the ratio of independent 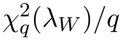 and 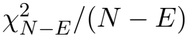 variables, that is, *F*_*W*_ ~ *F*_*q, N−E*_(*λ*_*W*_) for any *n*_*e*_ ≥ 1 with *N > E*.
iii. *Q*_*W*_ *W* ^1*/*2^*η* = 0 if and only if *W* ^1*/*2^*η* ∈ col(*A*) = *W* ^1*/*2^ col(*B*), that is, if and only if *η* ∈ col(*B*), because *W* ^1*/*2^ is invertible.

*Corollary*. Let *e*^*\**^ be a cut edge, and as in Supplementary Note S2.3(iii) let *z* equal 1 on the side of *e*^*\**^ that contains its source endpoint within its component and 0 elsewhere. Every other edge lies within one side or in another component, so 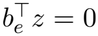 for *e* ≠ *e*^*\**^ and 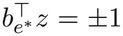; thus 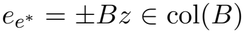. An *η* supported on cut edges is a linear combination of such vectors, so *η* ∈ col(*B*) and *λ*_*W*_ = 0 by (iii). Whenever the test is defined (*q* ≥ 1 and *N > E*), *F*_*W*_ ~ *F*_*q, N−E*_ exactly, and the rejection probability equals *α* for every magnitude of *η*: non-additivity confined to a bridge is indistinguishable from a shift of all main effects on one side of it.

### S2.10 Proof of Proposition 1 (Leverage-Bounded EB Weighting Interpolation)

*Restatement*. For 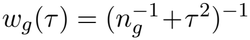 with the *n*_*g*_ not all equal, the shares *s*_*g*_ interpolate continuously between *n*_*g*_*/N* and 1 */G*, with 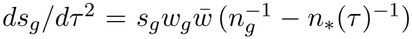) for a threshold *n*_*_ that decreases strictly from *n*_S_ to *n*_H_; the resulting increasing, decreasing, and unimodal cases and the singleton bound 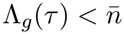 follow.

*Proof*. Write 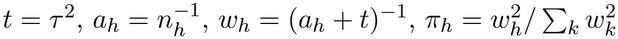, and *ā* (*t*) = Σ _*h*_ *π*_*h*_*a*_*h*_ = *n*_*\**_(*τ*)^*−*1^.

i. Each *s*_*g*_ is a ratio of positive rational functions of *t*, hence continuous on [0, ∞), and *s*_*g*_(0) = *n*_*g*_*/ Σ*_*h*_ *n*_*h*_ = *n*_*g*_*/N*. As *t* → ∞, *tw*_*h*_ = *t/*(*a*_*h*_ + *t*) → 1 for every *h*, so *s*_*g*_ = *tw*_*g*_*/Σ* _*h*_ *tw*_*h*_ → 1*/G*; setting *s*_*g*_(∞) = 1*/G* makes *s*_*g*_ continuous on [0, ∞].
ii. Since *d* log *w*_*h*_*/dt* = −(*a*_*h*_ + *t*)^*−*1^ = −*w*_*h*_ and *d* log 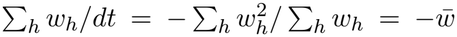, we have *d* log 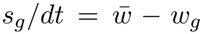. Using 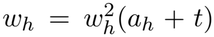 gives 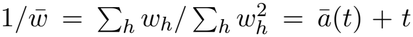 so 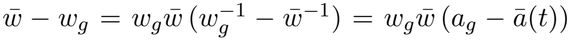 which is the stated derivative. For the threshold, *d* log *π*_*h*_*/dt* = −2*w*_*h*_ + 2 Σ_*k*_ *π*_*k*_*w*_*k*_, so

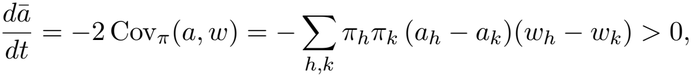

because *w* is a strictly decreasing function of *a* (every term is ≤ 0) and the *a*_*h*_ are not all equal (some term is *<* 0). Thus *n*_*\**_ = 1*/ā* is continuous and strictly decreasing. At 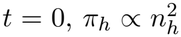 gives 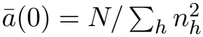, so *n*_*\**_(0) = *n*_S_; as *t* → ∞, *π*_*h*_ → 1*/G* gives *ā*→ *G*^*−*1^ Σ_*h*_ *a*_*h*_, so *n*_*\**_ → *n*_H_.
iii. Here 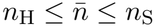, with equality only when all *n*_*h*_ coincide. If *n*_*g*_ ≤ *n*_H_, then *n*_*g*_ *< n*_*\**_(*τ*) for every finite *τ* ^2^, so *s*_*g*_ increases strictly from *n*_*g*_*/N* to 1*/G*; because 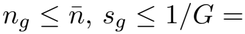 max(*n*_*g*_*/N*, 1*/G*). The smallest family qualifies because a harmonic mean is at least the minimum. If *n*_*g*_ ≥ *n*_S_, then *n*_*g*_ *> n*_*\**_(*τ*) for every *τ* ^2^ *>* 0, so *s*_*g*_ decreases strictly from *n*_*g*_*/N* to 1*/G*; because 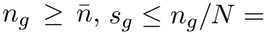 max(*n*_*g*_*/N*, 1*/G*). The largest family qualifies because *n*_S_ = Σ_*h*_(*n*_*h*_*/N*) *n*_*h*_ ≤ max_*h*_ *n*_*h*_. If *n*_H_ *< n*_*g*_ *< n*_S_, continuity and strict monotonicity of *n*_*\**_ give a unique 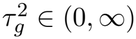 with *n*_*\**_(*τ*_*g*_) = *n*_*g*_; *s*_*g*_ increases strictly on 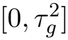 and decreases strictly on 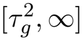, so *s*_*g*_(*τ*_*g*_) *> s*_*g*_(0) = *n*_*g*_*/N* and *s*_*g*_(*τ*_*g*_) *> s*_*g*_(∞) = 1*/G*.
iv. A singleton has *n*_*g*_ = 1 ≤ *n*_H_, because every *n*_*h*_ ≥ 1 and a harmonic mean is at least the minimum. By (iii) *s*_*g*_ increases strictly, so Λ_*g*_ = *s*_*g*_*/*(1*/N*) = *Ns*_*g*_ increases strictly from 1 to 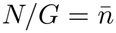 and is below 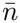 for every finite *τ* ^2^.

## Supplementary Note S3: One-Command Reproducibility and Software Quickstart

Table checks and unit tests run on CPU from the public repository (https://github.com/MatFaye/lab; Python ≥ 3.10; `requirements.txt` sets minimum dependency versions and installs the three CLI packages):

1. **Clone and install:** git clone https://github.com/MatFaye/lab.git && cd lab && pip install -r requirements.txt
2. **Verify the numerical summaries:** `make verify (runs methods/ multi-source-regression/reviewer/verify_tables.py --strict;` checks 879 historical entries, then runs `verify_arm_c.py` on the rebuilt summary).
3. **Run all 315 unit tests:** `make test` (runs `pytest –q` on `sap_evaluator, tabular-audit`, and `sirna-audit` in turn; expected: 200 `passed, 63` passed, `52 passed`).
4. **Reusable CLI entry points:**

- `sirna-audit bipartite data.csv --source-col lab --cond-col dose` (components and minimum bridge count);
- `tabular-audit duplicates data.csv --source-col lab --item-col seq` (domain-agnostic multi-source table auditing);
- `sap-eval leverage --sizes sizes.csv` (columns `family_id,n_g`, Equal-Family by default). For standardized post-unblinding files use `sap-eval --predictions preds.csv --splits splits.csv`. For the public compressed archives use `python reviewer/replay_public_oof.py` from `methods/multi-source-regression`. This checks the outer test rosters and both primary contrasts. It cannot certify inner splits. The Python API `sap_evaluator.transfer` handles external calibration.
5. **Public source data (no private inputs):** `CMsiRNAdb` 69.55 MB public TSV [1] and Zenodo v4 `siRBench` (doi:10.5281/zenodo.23457018 [12]); six executed walkthrough notebooks (Notebooks 01–06, including Notebook 06 for the rebuilt Arm C panel) live in `methods/multi-source-regression/reviewer/`.

### Applying the audit to another prediction table

Use a single-track CSV with one row per model, seed and test item. Verify matched item IDs and outcomes across runs. Install the optional companion and run

~~~
python -m pip install benchlint==0.1.0
bench-audit rankings preds.csv --model-col model --seed-col seed \
 --group-col family_id --cluster-col cluster_id \
 --y-true-col y_true --y-pred-col y_pred
~~~

Each reversal record compares row weighting with one alternative for MAE or MedAE. For Table S17, Notebook 05 uses the `bench_audit` Python API, filters Track 1, compares all three MAE orders and counts each reversing pair once. With the three references included, 14*/*28 pairs change order, 6 involving `M1`. The concentration of reversals around `M1` thus depends on the candidate set. Notebook 05 checks the frozen scores, not the repaired runs or confidence intervals. The optional `make notebooks` target runs all six notebooks separately from `make all` (see REPRODUCIBILITY.md).

### Scope and checkpoint note

`make verify` reconciles the 879 selected numerical entries against the archived evaluation outputs, and `make` test exercises the released software; neither re-runs the GPU training grids. The historical archive `stage5_oof_predictions.csv.gz` contains 2,989,248 predictions across two tracks, including 2,802,420 neural predictions and 186,828 from B0–B2. Track 1 contributes 1,494,624 rows. Historical training code and outer split rosters are public. Binary checkpoints are excluded. To target the historical panel, use the 31,138-row roster described in Note S1.1 and the runners in `stage5_top_tier/README.md`. The ≤ 0.0246 pp agreement applies only to 135 matched Track 1 fits of `M1, M2` and B4 on RTX 4080 CUDA.

### Rebuilding the selection paths

Run all commands from the repository root. For a summary check, run `python methods/multi-source-regression/reviewer/verify_arm_c.py` with `ARM_C_OOF_PATH` unset. Run `make verify-arm-c-splits` to check the outer split and purge flags and inspect the structure of the raw-input checksum manifest. For a row-level replay, download `arm_c_oof_predictions.csv.gz` from Zenodo (version DOI `10.5281/zenodo.25760333`), place it in the repository root and run `make replay-arm-c OOF=arm_c_oof_predictions.csv.gz.` This checks the archive’s SHA-256 digest and replays all 1,401,255 predictions. Both Make targets fail if either manifest is missing.

### Software and editorial assistance

The authors used Google Gemini, Anthropic Claude, OpenAI GPT, OpenAI Codex and DeepSeek to assist with software implementation, testing, numerical consistency checks and manuscript editing. The CPU workflow checks table identifiers, numerical transcriptions and figure references (Figure S1 separates external raw inputs and GPU grids from hash-verified archived outputs and one-command CPU verification). The pre-lock command and the public outer-roster replay are separate checks. Neither reconstructs unobserved training assignments. Codex also assisted with the post hoc Ridge sensitivity analysis, pair-count replay, selection-boundary calculations, text editing and organization during revision, and TikZ code for diagrams.

## Supplementary Note S4: Extended Empirical Audits, Diagnostics, and Provenance Tables

### S4.1 Gate 1 Extended Anchor Budgets, Simulation Metrics, and GLS Sensitivity

Five of the seven disconnected all-dosed graphs (`PNPLA3, APP, MAPT, CTNNB1, MSTN`) have *K* = 2 and need exactly one cross-component anchor cell, and the other two (`AGT, ANGPTL3`) have *K* = 3 and need exactly two, so nine targeted anchor cells represent the algebraic minimum for connectivity if comparable cells are feasible (Supplementary Table S3); for `CTNNB1` and `MSTN`, where *q* = 0, the test of Theorem 4 remains unavailable until at least one further cell is placed inside an already connected component. On `PNPLA3` (Supplementary Table S4), `CyclePlus2` has max *R*_eff_ = 6.587 (slightly above `CyclePlus1’s` 6.538), confirming that max-resistance reduction is empirical rather than monotone. Applying Theorem 4 to the 200 replicates (`compute_pnpla3_ftest_power.py` regenerates the archived simulation byte for byte) holds nominal size in minimal-bridge designs (empirical size 0.045; 0.055 unbridged) and, with all-cell non-additivity, rejects in at least 0.970 of replicates at *σ*_int_ = 3 pp. When non-additivity is confined to bridging cells, the minimal-bridge designs reject at only 0.030, whereas redundant cycles reject at 0.175 / 0.430 (`CyclePlus1`) and 0.275 / 0.545 (`CyclePlus2`). Unmodeled batch random effects on bridging cells cause the inflated size of `CyclePlus2` (0.105). Under exact known diagonal cell-mean variances (*V*_*e*_ = 36*/n*_*e*_ original, 64*/n*_*e*_ independently batched bridging cells; Supplementary Table S5), 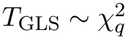 restores calibrated null size across all five designs (0.040–0.050) and confirms higher bridge-only power for `CyclePlus2` over `CyclePlus1` (0.400 vs. 0.290).

**Figure S1:**
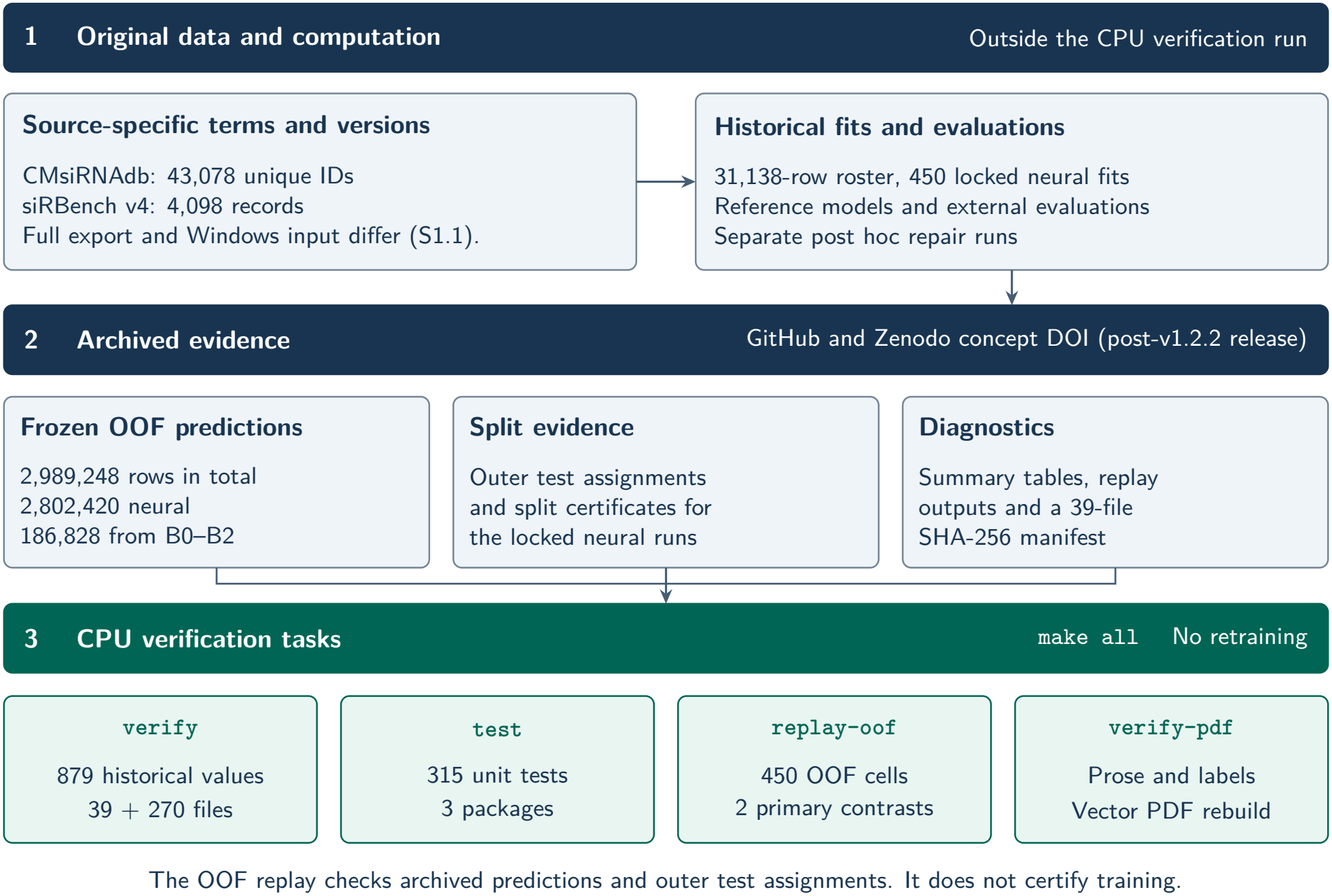
Historical panel and CPU checks. The four `make` targets use archived evidence or package tests. Table S14 maps claims to inputs. Notebook 05 separately replays the ranking audit using `bench-audit`. **Alt text:** Historical training supplies predictions, split records and diagnostics. Local checks cover the tables, packages, frozen predictions and PDF.

### S4.2 Gate 2 Negative-Row Distribution, Duplicate Tiers, and Ridge Granularity

In Fold 0 the −7,103,597% outlier lies in the test set (clean-row MedAE 19.07 pp), whereas in Folds 1– 4 it enters training and MedAE rises to 353–458 pp. Among the 5,076 excluded negative rows (median −9.70%), 51.79% (2,629) lie in [−10, 0), 41.02% (2,082) in [−50, −10), 5.18% (263) in [−100, − 50), 1.95% (99) in [−1000, −100), and 0.06% (3) below −1000. Supplementary Table S6 details `K1–K4` cross-patent duplicates, Supplementary Table S7 provides 20-seed *t*_19_ CIs for Ridge `B2−B1`, and Supplementary Table S8 lists the Gate 2 assumption ledger. Under random whole-cluster deletion, Ridge Family-Macro *ℬ*_matched_ shrinks from +0.4777 ± 0.1638 to +0.0307 ± 0.4128 pp while Row-Weighted (+0.5570 ± 0.2099) and MedAE (+0.9955 ± 0.1973) remain positive.

### Single-record sensitivity (post hoc)

A separate Ridge control (*λ* = 25) uses the public `B1` features with an indicator for unavailable molar doses (both dose terms then set to zero). It holds the five `S0` patent folds fixed and scores the same 38,002 in-range rows. MedAE was 521.33 pp with all training labels, 21.88 pp omitting only the −7,103,597% record and 22.33 pp excluding all negatives. Errors above 300.39 pp fell from 23,946 (63.01%) to zero under either deletion. The source patent was held out in Fold 0, where the single deletion left predictions unchanged. This control changes the historical feature specification. It isolates one record’s influence within the control and does not establish that mildly negative measurements are erroneous (`reviewer/ridge_extreme.py`).

### S4.3 Gate 3 Per-Seed Contrasts, Binomial Multiplicity, and EB Specification Curve

Supplementary Table S9 lists the nine paired per-seed contrasts behind Table S18. Under *K*_10_ ~ Binomial(45, 1*/*45), `FAM_10` is absent in 36.38% of bootstrap draws (E_*\**_[Δ^*\**^ | *K*_10_ = 0] = +0.357 pp), appears once in 37.20% (+1.136 pp), and appears twice or more in 26.42% (E_*\**_[Δ^*\**^ | *K*_10_ = 2] = +1.915 pp; E_*\**_[Δ^*\**^ | *K*_10_ ≥ 2] = +2.208 pp). For the post hoc EB specification curve (Supplementary Table S10, Figure S2), DerSimonian–Laird estimates are 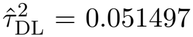 for `M1−B4` and 0.093414 for `M1−M3` (evaluating `M1−M3` at 0.093414 likewise spans zero: +0.3377 pp, [−0.0437, +0.7191]). `FAM_10` leverage rises strictly from Λ_10_ = 1.00 at *τ* ^2^ = 0 toward 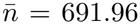 at 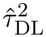 it is 42.48× rather than the 691.96× of Equal-Family weighting (share 2.2222% to 0.1364%). Note on rounding precision: the exact leverage-cap inverse satisfying Λ_10_(*τ* ^2^) ≤ 42.48 on the 45-family roster is *τ* ^2^ = 0.05149586804068377 at full internal precision, whereas evaluating Λ_10_ at the six-decimal rounded DL estimate 0.051497 gives 42.4808× (which displays as 42.48× but exceeds a strict unrounded cap of 42.48). Family-bootstrap widths narrow by 52.2% for `M1−B4` (3.403 → 1.627 pp) and 43.8% for `M1−M3` (2.719 → 1.529 pp), while point estimates shrink to +0.2578 pp ([−0.1559, +0.6715]) for `M1−B4` and +0.2419 pp ([−0.1513, +0.6352]) for `M1−M3`; the lower limit clears +0.50 pp only at *τ* ^2^ = ∞ for `M1−B4` and only at *τ* ^2^ ∈ {5, ∞} for `M1−M3`.

### S4.4 External Validity Details, LightGBM_L1 Control, and Third-Party siRBench Sensitivity

The `M2–M1` concordance difference was +0.0221 (exploratory paired component-bootstrap 95% CI [+0.0063, +0.0378]), conditional on the frozen fits and observed target panel. In the unified 5/5 replay (Table S19, Supplementary Table S11), `M2` leads post hoc `B3` on *A*_*h*_ = 0.6256 vs. 0.6158 (+0.0098 [−0.0099, +0.0330]) and affine recalibrated MAE (15.11 vs. 15.38 pp) (−0.265 pp [−0.466, −0.103]), while `M3` tracks `B4` (0.5735 vs. 0.5699; affine 15.90 vs. 15.95 pp); all four contrasts preserve sign in 11/11 leave-one-stratum-out folds. Fitting a post hoc 400-tree L1-loss gradient-boosted tree (`LightGBM_L1; plan_b_gbdt_exploratory.json`) on identical Track 1 splits (*N* = 31,138, 72-d features, 9 seeds) yields Equal-Family MAE 23.45 ± 0.14 pp (worse than `B3` by +0.87 pp [+0.42, +1.31]; inconclusive vs. `B4` −0.04 [−0.52, +0.44] and `M3` −0.10 [−0.54, +0.35]). Against `M1, LightGBM_L1` reproduces the same reversal: −1.18 pp ([−1.50, −0.85]) Equal-Family, −0.54 ([−0.84, − 0.23]) at *τ* ^2^ = 0.051497, attenuating to −0.29 ([−0.62, +0.03]) upon `FAM_10` deletion, and flipping under Equal-Row (+0.15) and Equal-Cluster (+0.28 pp); on `siRBench` it achieves *A*_*h*_ = 0.6023 ± 0.0326 (affine MAE 15.70 ± 0.41 pp). On official `siRBench` v4 baselines (Supplementary Table S12), including both iscore_2007 predictors in the 7-predictor sensitivity additionally flips Rank 1 and Rank 2 between Equal-Row and Equal-Source MAE (`iscore_2007_calibrated 11.99` vs. `guide_thermodynamic_ridge` 12.24 pp → 20.41 vs. 20.05 pp), yielding 6 tabulated loss-based inversions (plus 4 untabulated Equal-Cell-Line) and 8 *A*_*h*_ inversions.

### S4.5 Extended Post-Hoc Representation and Overlap Audit

A companion nine-point audit across all 59 `S5_mod` patents and Zenodo v4 siRBench confirms zero strand-orientation reversals (v2 mean 18.92±0.20*/*19 Watson–Crick pairs across 59/59 patents), zero sparse `ModMapper` maps, zero `mg/kg` leakage, strictly 19-nt `siRBench` guides (4,098*/*4,098), and exact full-precision Table S12 rankings, while accounting for four residual items: 3 rows (5 strands) exceeding 27 nt (0.0096%), 9 `Adenine` tokens in `FAM_38`(0.029%), sense-strand 15-mer overlap (Windows 31,138 locked parser, cap 25 nt: Track 1 585*/*31,138 = 1.88% [15 exact], Track 2 564*/*31,138 = 1.81% [44 exact]; Linux 31,139 full-string reconstruction: Track 1 583*/*31,139 = 1.87% [6 exact], Track 2 949*/*31,139 = 3.05% [37 exact]; full cleaned Windows passenger strings: 579 and 554 rows; locked parser guide overlaps: 4 and 15), and ukey first-row-wins order dependence (854*/*1,316 = 64.9% conflict groups change *y* under canonical ID sort; 3,421 adjacent ID inversions). Replacing first-row-wins with order-invariant group-mean *y* (Arm B; Supplementary Table S13) changes the two reported Equal-Family contrasts by *<* 0.08 pp each (`M1`−`B4` −0.19, `M1`−`M3` −0.25 pp; LOFO +0.03/+0.02 pp).

**Table S3:** Gate 1: Minimum Anchor Budgets for the Seven Disconnected All-Dosed Graphs (Theorem 3). Counts from `cmsirnadb_13genes_cycle_rank.csv`; *q* = *E* –| *I*| −| *J*| + *K* in every row, and a minimum anchor set leaves *q* unchanged.

| **Graph** | **Sources** \|*I*\| | **Conditions** \|*J*\| | **Cells** *E* | **Components** *K* | **Cycle rank** *q* | **Min. anchors** *K* − 1 |
|---|---|---|---|---|---|---|
| PNPLA3 | 8 | 16 | 30 | 2 | 8 | 1 |
| AGT | 17 | 43 | 76 | 3 | 19 | 2 |
| APP | 3 | 5 | 8 | 2 | 2 | 1 |
| MAPT | 5 | 11 | 16 | 2 | 2 | 1 |
| CTNNB1 | 2 | 4 | 4 | 2 | 0 | 1 |
| ANGPTL3 | 17 | 13 | 31 | 3 | 4 | 2 |
| MSTN | 2 | 4 | 4 | 2 | 0 | 1 |

**Table S4:**
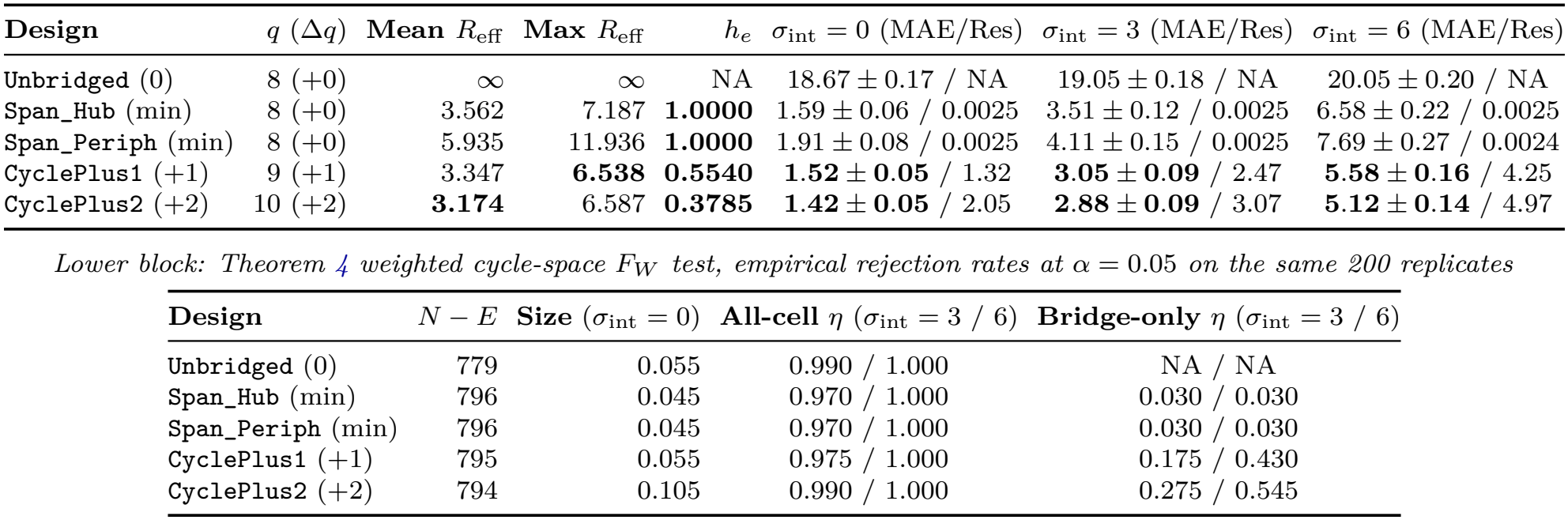
Gate 1: Equal-Budget (18-Obs) Bridging Study on Disconnected All-Dosed PNPLA3 (8 × 16, *E* = 30, *K* = 2, *q* = 8; 200 MC replicates). Mean *R*_eff_ is anchor-to-source mean resistance and Max *R*_eff_ is across all source pairs under design-precision weights, whereas simulated MAE comes from the separately fitted additive estimator (with 10^*−*4^ ridge regularization). Minimal bridges (*h*_*e*_ = 1.0000) are blind to additivity failure; redundant cycles (Δ*q* ≥ 1) lower bridge leverage (*h*_*e*_ *<* 1) and trigger residual alarms, while max-resistance reduction is an empirical, non-monotone property. The lower block gives empirical rejection rates of the weighted cycle-space *F*_*W*_ test (Theorem 4, *α* = 0.05) on the same 200 replicates, with non-additivity *η* on every cell (as in the upper block) or only on the bridging cells (Corollary 1); the Monte Carlo SE is about 0.015 near a rate of 0.05. Bridging cells carry batch random effects that Theorem 4 does not model, so size and power are approximate for designs with bridging cells.

**Table S5:**
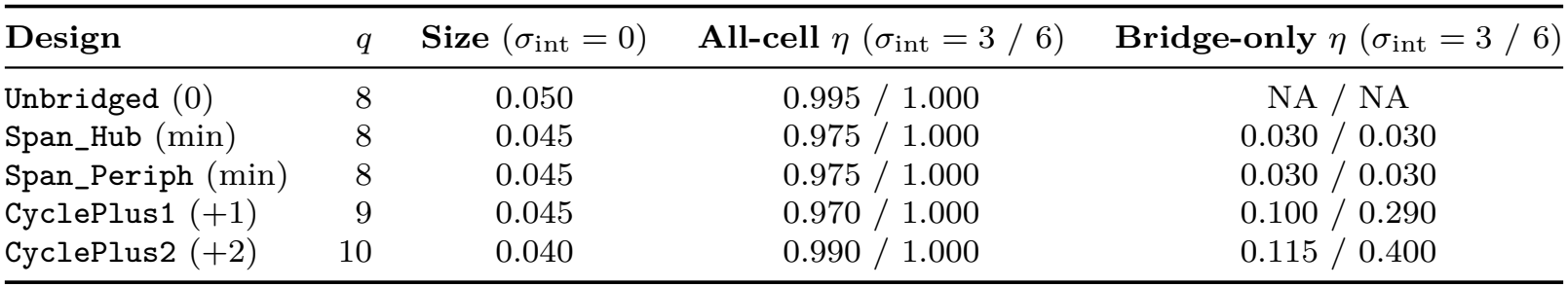
Gate 1 (Post Hoc Simulation Sensitivity): Batch-Aware GLS 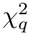 Rejection Rates on PNPLA3 (*α* = 0.05, 200 replicates; source pnpla3_ftest_rejection_rates.json). Uses the exact known simulation cell-mean variances (*V*_*e*_ = 36*/n*_*e*_ on original cells and 64*/n*_*e*_ on batched bridging cells) so that 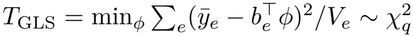 under the additive null; MCSE is ≈ 0.015 near 0.05 and ≤ 0.035 near 0.40. Known-variance GLS sanity check (simulation only); variance estimation for real data remains open.

**Table S6:** Gate 2: Stratified Cross-Patent Duplicate Forensics on Raw CMsiRNAdb (*N* = 43,078 rows, 90 patents). Displays the broadest (`K1`) and strictest (`K4`) tiers; intermediate tiers in `cmsirnadb_43078_duplicate_stratified.csv` are `K2` (antisense + rounded inhibition: 11 pairs, 158 keys, 322 rows / 0.75%) and `K3` (duplex + rounded inhibition: 7 pairs, 148 keys, 300 rows / 0.70%). `K4` matches cleaned strand sequences, trimmed modification strings, normalized concentration and inhibition rounded to two decimals. A match alone cannot establish duplicate filings.

| **Tier** | **Matching Key Definition** | **Pairs** | **Keys** | **Rows (%)** | **Representative Pairs** |
|---|---|---|---|---|---|
| K1 | Exact antisense (≥ 15 nt) | 77 | 262 | 4,721 (10.96%) | Broad cross-patent sequence reuse |
| K4 | 6 normalized fields | 2 | 138 | 276 (0.64%) | CN116940681A/WO2023109935A1 (68); WO2023088427A1/WO2023138663A1 (70) |
| Control | PNPLA3 shared seqs (K4= 0) | 1 | 89 | — | CN115176007A vs. WO2022256395A1 (K4 absent) |

**Table S7:** Ridge B2−B1 incremental overlap-removal shift across 20 matched seeds (pp). Mean ℬ_matched_, seed SD, and *t*_19_ 95% CI, computed as mean 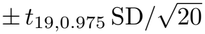 with *t*_19,0.975_ = 2.093024. Means and SDs reproduce Table S16.

| **Metric** | **Mean** ℬ<sub>matched</sub> | **Seed SD** | *t*<sub>19</sub> **95% CI** |
|---|---|---|---|
| Family-Macro MAE | +0.4777 | 0.1638 | [+0.4010, +0.5543] |
| Row-Weighted MAE | +0.5060 | 0.0657 | [+0.4752, +0.5367] |
| MedAE | +0.9409 | 0.0858 | [+0.9007, +0.9810] |

**Table S8:** Gate 2 Three-Arm Audit Assumption Ledger. Summarizes fixed versus arm-varying components across `Original`, `Matched`, and `Purged` neural training arms on Track 1.

| **Component** | **Status** | **Implication for** ℬ<sub>matched</sub> **(Eq. 2)** |
|---|---|---|
| Outer test IDs | Fixed | All three arms are scored on identical held-out outer folds. |
| Outer dev count | Equalized | \|𝒯<sub>matched</sub>\| = \|𝒯<sub>purged</sub>\| before inner validation splitting. |
| Inner val clusters (15%) | Arm/seed-varying | Gradient-training count differences (Matched minus Purged) ranged from −1,585 to +1,665 rows across 45 fold–seed pairs (0 ties, median absolute difference 660). |
| Family / target / dose mix | Varying | Family-Macro M1−B4 seed SD was 0.91 pp for Matched and 0.36 pp for Original. Composition effects are not separately identified. |
| Neural seeds | Paired | Nine prime seeds paired across arms; identifies deletion-policy contrast rather than ceteris paribus sample-size control. |

**Table S9:** Track 1 paired per-seed contrasts under Equal-Family MAE (pp). Their means and *t*_8,0.9875_ simultaneous intervals are the confirmatory entries of Table S18.

| **Seed** | M1−B4 | M1−M3 |
|---|---|---|
| 101 | +1.3235 | +0.5799 |
| 103 | +1.6670 | +1.4654 |
| 107 | +0.0565 | +1.0692 |
| 109 | +1.2970 | +1.7072 |
| 113 | +1.0800 | +1.8678 |
| 127 | +0.4126 | +0.3044 |
| 131 | +0.8896 | +0.8396 |
| 137 | +1.7685 | +0.5881 |
| 139 | +1.7268 | +1.3160 |

**Table S10:** Gate 3 (Post Hoc): Leverage-Bounded Empirical-Bayes Specification Curve for the Two Primary Track 1 Contrasts. (pp; source `v120_cpu_diagnostics_and_a2.json`). Intervals are SAP-style simultaneous *t*_8,0.9875_ intervals over the nine paired seeds. *W*_FB_ is the width of a separate 20,000-draw weighted family-bootstrap interval that reweights out-of-fold predictions from 135 frozen Track 1 fits (`M1`, `B4`, `M3`) with *τ* ^2^ held fixed at each grid value; at *τ* ^2^ = ∞ it is close to, but not identical with, the locked family-only widths of Table S18. ER and EF denote the Equal-Row and Equal-Family endpoints, and DL denotes 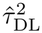 for `M1`−`B4` (rounded to six decimals; at 0.051497 unrounded Λ_10_ = 42.4808×, whereas the exact Λ_10_ ≤ 42.48 cap inverse is *τ* ^2^ = 0.05149586804068377).

| *τ*<sup>2</sup> | *s*<sub>10</sub> (%) | Λ<sub>10</sub> | M1−B4 (simultaneous 95%) | *W*<sub>FB</sub> | M1−M3 (simultaneous 95%) | *W*<sub>FB</sub> |
|---|---|---|---|---|---|---|
| 0 (ER) | 0.0032 | 1.00 | +0.1549 [−0.5334, +0.8431] | 0.769 | +0.0346 [−0.5741, +0.6432] | 1.145 |
| 0.01 | 0.0363 | 11.31 | +0.1023 [−0.4096, +0.6142] | 1.396 | +0.0297 [−0.4098, +0.4692] | 1.470 |
| 0.051497 (DL) | 0.1364 | 42.48 | +0.2578 [−0.1559, +0.6715] | 1.627 | +0.2419 [−0.1513, +0.6352] | 1.529 |
| 0.25 | 0.4866 | 151.52 | +0.4690 [+0.0505, +0.8874] | 1.866 | +0.5080 [+0.1281, +0.8879] | 1.655 |
| 0.5 | 0.7841 | 244.16 | +0.5969 [+0.1535, +1.0403] | 2.068 | +0.6353 [+0.2402, +1.0305] | 1.778 |
| 1 | 1.1497 | 358.01 | +0.7404 [+0.2680, +1.2128] | 2.375 | +0.7627 [+0.3436, +1.1818] | 1.985 |
| 5 | 1.8681 | 581.68 | +1.0073 [+0.4840, +1.5306] | 3.050 | +0.9809 [+0.5094, +1.4524] | 2.461 |
| ∞ (EF) | 2.2222 | 691.96 | +1.1357 [+0.5888, +1.6826] | 3.403 | +1.0820 [+0.5828, +1.5811] | 2.719 |

**Figure S2:**
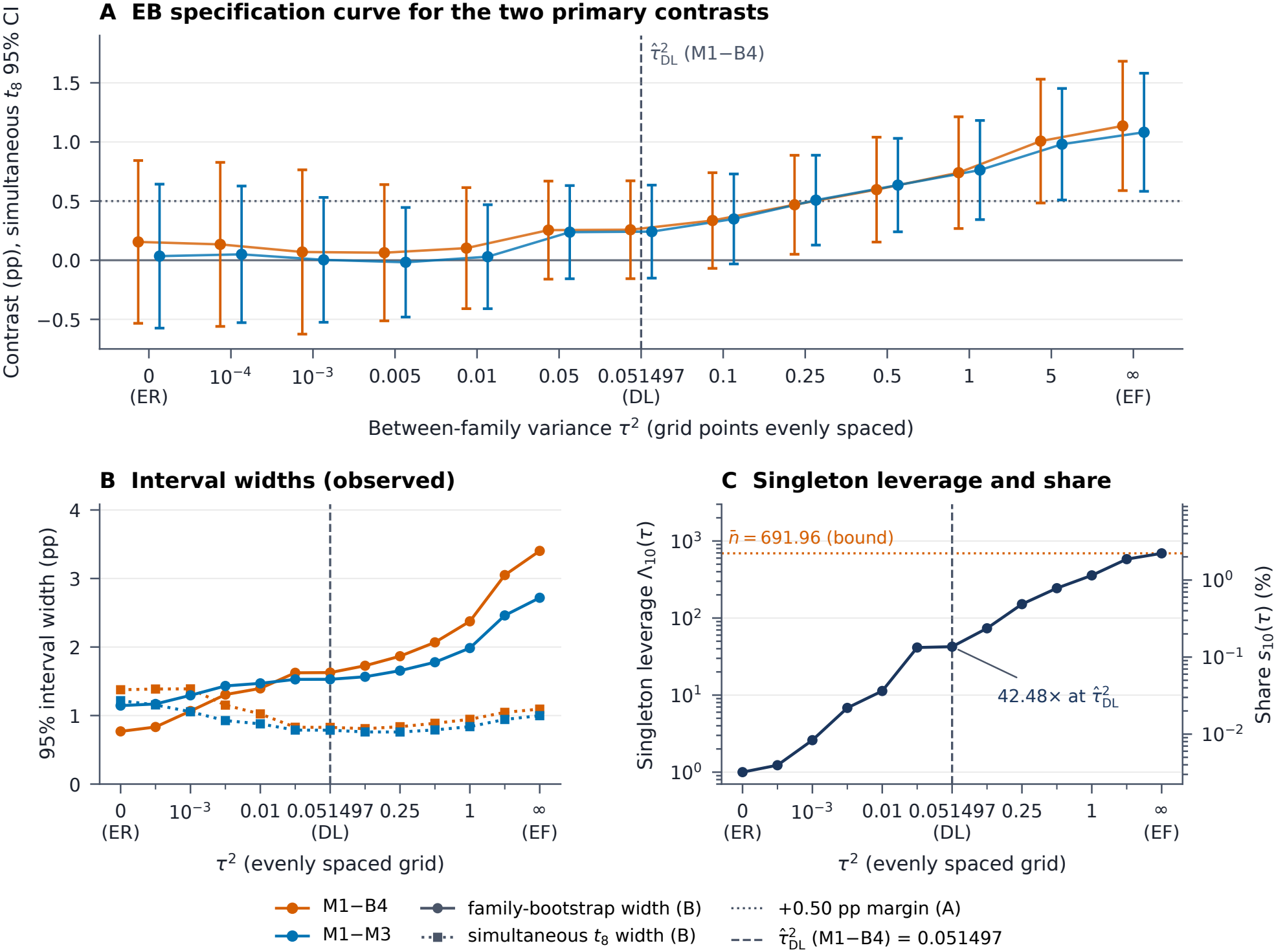
Leverage-Bounded Empirical-Bayes Specification Curve (Post Hoc). Each horizontal axis places the 13 grid values of *τ* ^2^ at even spacing, from Equal-Row weighting (*τ* ^2^ = 0, ER) to Equal-Family weighting (*τ* ^2^ = ∞, EF); the dashed line marks 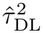 for `M1`−`B4`. **A**. Primary contrasts with SAP-style simultaneous *t*_8_ intervals; dotted line marks +0.50 pp. **B**. Observed widths of the 20,000-draw weighted family-bootstrap intervals (solid) and simultaneous *t*_8_ intervals (dotted). **C**. Singleton leverage Λ_10_(*τ*) (left axis, log scale) and share *s*_10_(*τ*) (right axis); dotted line marks 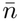 (Proposition 1(iv)).

**Table S11:**
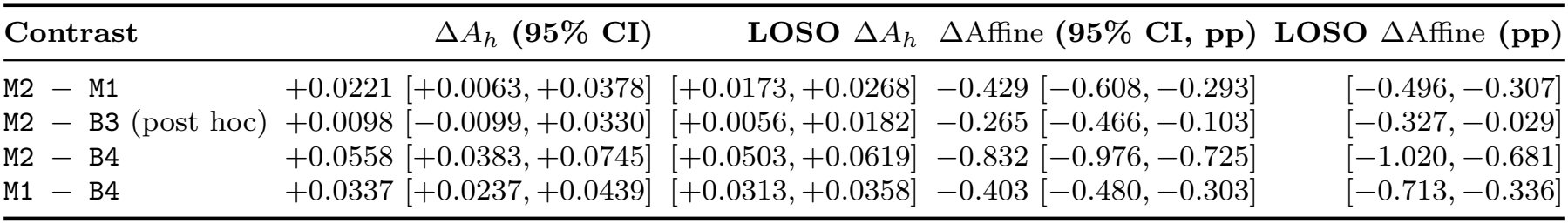
External Validity on Zenodo v4 siRBench (*N*_*B*_ = 4,094): Paired 15-mer-Component Bootstrap CIs and 11-Stratum Leave-One-Source-Out (LOSO) Sensitivity (source ext_b_all5_unified_replay.json). All four contrasts preserve their sign across all 11/11 leave-one-stratum-out folds on both Δ*A*_*h*_ (*>* 0 favors the first model) and ΔAffine MAE (*<* 0 favors the first model). `M2`−`B3` is post hoc exploratory (outside SAP §12). Paired 15-mer-component bootstrap intervals (2,000 draws across 1,989 guide-15-mer components with identical multiplicities across models and fits) quantify target-cluster resampling uncertainty conditional on the 45 frozen fits, the 11 observed siRBench strata, and (for L1 affine MAE) the frozen cross-fitted OOF calibration maps; the 11/11-stratum leave-one-source-out sign preservation complements this at the study/stratum level. Concordance was averaged over eligible strata within each bootstrap draw (9–11 strata). Intervals are exploratory, marginal percentile intervals without multiplicity adjustment. Source deletions retain the frozen calibration maps.

**Table S12:**
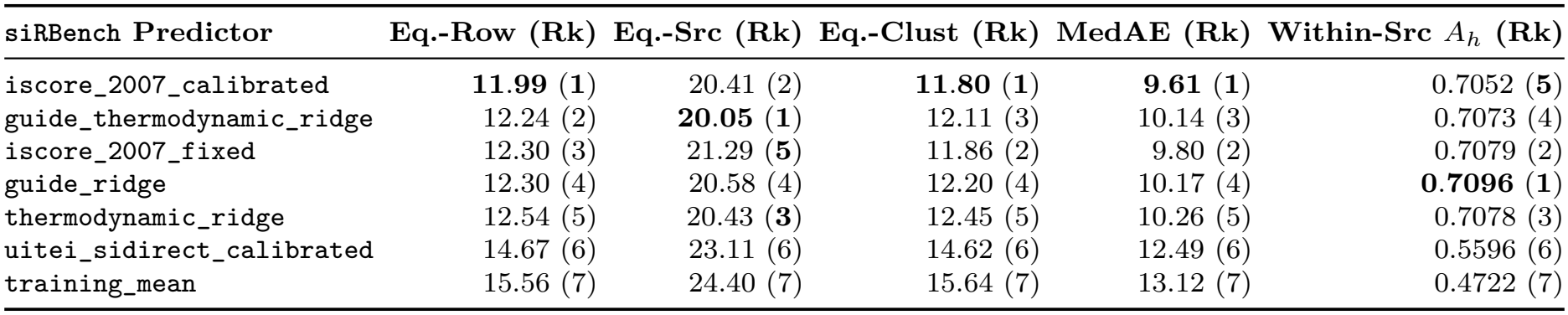
Zero-Training Third-Party Estimand Audit on Official siRBench v4 Baseline Predictions (grouped outer-test panel, *N* = 3,051, 1,687 15-mer clusters, 7 source studies: `Huesken` 2,361 [77.4%], `Simone` 322, `Reynolds` 176, `Vickers` 76, `hsieh` 56, `amarz` 46, `khvorova` 14; source `plan_a_sirbench_baselines_v1_audit.json` derived from `siRBench-data/evaluation/baselines-v1/predictions.csv`). Entries show value and rank out of 7 on identical frozen predictions (ranks computed prior to two-decimal rounding: `iscore_2007_fixed` 12.296 vs. `guide_ridge` 12.302); the `training_mean` baseline is constant within each outer fold but varies across folds. Switching from Equal-Row MAE produces 6 loss-based pairwise rank inversions across the MAE/MedAE columns shown (Equal-Source: 4; Equal-Cluster: 1; MedAE: 1; plus 4 under Equal-Cell-Line MAE, not separately tabulated) and, separately, 8 metric-shift inversions under scale-free within-source concordance *A*_*h*_. The two `iscore_2007` predictors are excluded from `siRBench`’s own primary ranking because of Huesken training-data overlap [8]; on the five remaining predictors, loss-based weighting preserves Rank 1 (`guide_thermodynamic_ridge`) while still swapping Ranks 2 and 3 under Equal-Source MAE (1 tabulated loss-based inversion, plus 1 under untabulated Equal-Cell-Line MAE), and switching to within-source *A*_*h*_ produces 2 metric-shift inversions that drop Equal-Row Rank 1 `(guide_thermodynamic_ridge`, *A*_*h*_ = 0.7073) to Rank 3 behind guide_ridge (0.7096) and `thermodynamic_ridge` (0.7078). Among the five eligible predictors, archived four-decimal MAEs give Rank 1–2 and Rank 2–3 gaps of 0.0599/0.2398 pp (Equal-Row), 0.3799/0.1507 pp (Equal-Source) and 0.0982/0.2409 pp (Equal-Cluster), yielding a minimum winner margin of *γ* ≈ 0.0599 pp; under fixed-prediction 7-study LOSO, Rank 1 survives 7*/*7 omissions under Equal-Source (min lead 0.2564 pp, dropping `hsieh`) and 6*/*7 under Equal-Row (dropping `Huesken` widens lead to +0.5454 pp; without Simone, `guide_ridge` leads by 0.0968 pp).

| siRBench **Predictor** | **Eq.-Row (Rk)** | **Eq.-Src (Rk)** | **Eq.-Clust (Rk)** | **MedAE (Rk)** | **Within-Src** *A<sub>h</sub>* **(Rk)** |
|---|---|---|---|---|---|
| iscore_2007_calibrated | **11.99** (**1**) | 20.41 (2) | **11.80** (**1**) | **9.61** (**1**) | 0.7052 (**5**) |
| guide_thermodynamic_ridge | 12.24 (2) | **20.05** (**1**) | 12.11 (3) | 10.14 (3) | 0.7073 (4) |
| iscore_2007_fixed | 12.30 (3) | 21.29 (**5**) | 11.86 (2) | 9.80 (2) | 0.7079 (2) |
| guide_ridge | 12.30 (4) | 20.58 (4) | 12.20 (4) | 10.17 (4) | **0.7096** (**1**) |
| thermodynamic_ridge | 12.54 (5) | 20.43 (**3**) | 12.45 (5) | 10.26 (5) | 0.7078 (3) |
| uitei_sidirect_calibrated | 14.67 (6) | 23.11 (6) | 14.62 (6) | 12.49 (6) | 0.5596 (6) |
| training_mean | 15.56 (7) | 24.40 (7) | 15.64 (7) | 13.12 (7) | 0.4722 (7) |

**Table S13:** Post-Hoc Input-Representation and Deduplication Sensitivity Audit on Track 1 (CMsiRNAdb, *N* = 31,138, 1,253 15-mer clusters, initial 315 RTX 4080 fits before the B3 extension) (strictly post hoc exploratory; locked pre-unblinding v1.2.2 outputs remain unmodified; source `ae2_posthoc_sensitivity_4080.json`, archiving all 45 families in `per_family_delta_pp`). Arm A fixes Bug #1 (`ModMapper`-first base parsing, restoring singleton `FAM_10` from 10*/*19 to 18*/*19 Watson–Crick pairs + 1 Abasic) and Bug #2 (27-nt slots + 2D antiparallel alignment, cutting rows with *<* 15 Watson–Crick pairs from 1,917 to 56 and improving 1,882*/*31,138 [6.04%] rows by ≥ 2 pairs, led by 1,605 rows in `FAM_06`) on locked *y*; cross-edge-free `B4/M3` serve as descriptive references (see Note S5.6). Arm B additionally replaces raw-TSV first-row-wins deduplication (854*/*1,316 = 64.9% order-dependent conflict groups; 3,421 adjacent ID inversions) with order-invariant ukey group-mean *y* across `B4, M3`, and `M1` (`M2` not run in Arm B). Intervals are exploratory paired marginal 97.5% *t*_8,0.9875_ intervals over nine prime seeds (Bonferroni simultaneous 95% coverage applies only to a two-contrast family; negative favors `M1`); EB evaluates the shared `M1`−`B4` grid point 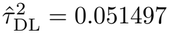. Companion nine-point audit: 59/59 patents zero strand-orientation reversal (v2 mean 18.92 ± 0.20*/*19 WC); zero `mg/kg` leakage; `siRBench` 4,098/4,098 strictly 19-nt; strand-specific overlap is detailed in `reviewer/v127/overlap.csv`; 3 rows (5 strands) *>* 27 nt (0.0096%) and 9 `Adenine` tokens (0.029%).

| **Arm & Contrast (pp)** | **Eq.-Fam (97.5%** *t*<sub>8</sub>**)** | **LOFO** −FAM_10 | FAM_10 | FAM_06 | **Eq.-Row** | **Eq.-Clust** | **EB** |
|---|---|---|---|---|---|---|---|
| Arm A: M1 − B4 (locked *y*) | −0.27 [−0.55, +0.01] | −0.07 | −9.02 | −1.11 | +0.04 | +0.02 | −0.01 |
| Arm A: M1 − M3 (locked *y*) | −0.33 [−0.77, +0.11] | −0.01 | −14.42 | +0.33 | −0.04 | −0.02 | −0.09 |
| Arm A: M1 − M2 (locked *y*) | −1.12 [−1.67, −0.57] | −1.06 | −3.58 | +2.95 | −0.02 | −0.72 | −0.88 |
| Arm B: M1 − B4 (ukey mean) | −0.19 [−0.68, +0.30] | +0.03 | −9.70 | −0.84 | +0.10 | −0.05 | +0.07 |
| Arm B: M1 − M3 (ukey mean) | −0.25 [−0.93, +0.43] | +0.02 | −12.16 | +0.82 | −0.04 | −0.12 | −0.08 |

**Table S14:** Panel-level provenance ledger across all analyses. Historical keys map to repository paths and SHA-256 digests in `reviewer/v127/manifest.csv`; rebuilt Arm C files live in `reviewer/arm_c_*` and the companion Zenodo dataset (`10.5281/zenodo.25760332`). The historical v1.2.2 DOI covers the original release, while the Zenodo concept DOI (`10.5281/zenodo.25621488`) and GitHub archive the subsequent CPU diagnostics, representation replay, and rebuilt manifests.

| Claim | Panel (*N*) | Data and processing | Keys | Scope |
|---|---|---|---|---|
| Gate 1 (S3–S5) | CMsiRNAdb (43,078) | 13 targets, all doses and molar subset | G1–G4 | Graph audit and simulations. S5 uses known variances. |
| Gate 2 (S16, S6–S7, S15) | Hist. Linux (31,139) | Full export for cleaning, 31,139 for Ridge split audit | D1–D6 | Diagnostic. Split audit uses 20 matched seeds. |
| Gate 2 (S16, S8, S15) | Hist. Win (31,138) | Locked Windows roster, three neural arms | N1–N2, L2 | Nine seeds. S15 also checks 270 fold files via verify_tables.py. |
| Gate 3 (S17–S18, S1, S9) | Hist. Win (31,138) | 45 inferred families, 1,253 clus-ters | L1–L5 | Two locked Track 1 con-trasts. Post hoc counts (Note-book 05). Track 2 is sec-ondary. |
| S1.1 and Table S10 | Hist. Win (31,138) | 48-family reweighting and EB grid | W1–W3 | Exploratory, fixed predictions |
| Transfer (S19, S11) | siRBench disj. (4,094) | 4,094 disjoint of 4,098 v4 rows, original checkpoints | E1–E2 | SAP §12 subset plus ex-ploratory B3 and M3 |
| External controls | Win / siRBench (3,051) | LightGBM (S4.4) and 3,051 grouped baseline rows (S12) | X1–X2 | Exploratory controls; 7-study LOSO on grouped panel |
| Replay (S20, S13) | Arm A/B (31,138) | Revised parser, locked *y* in A, group means in B | R1–R5 | Post hoc, five models in A and four in B |
| Input and split audit | Hist. Win / Linux | Windows merge, original and revised parsing | P1–P4 | Conditional on archived splits |
| Rebuilt (Fig. 2, Tab. 1, S21) | Arm C (31,139) | 48 families, 1,189 dual-15mer clusters, 225 fits | arm_c_* | Retrospective main panel; outer splits + summary public, OOF in companion deposit |

**Table S15:** Gate 2: Absolute MAE and MedAE Across the Three Controlled Training Arms (pp). Complements the pairwise contrast decomposition in Table S16. Ridge (`B1, B2`; 20 matched seeds, 31,139-row Linux roster) comes from `exp1_controlled_audit_intervention.json`; neural models (`B3, B4, M1`; 9 prime seeds/arm, 31,138-row Windows roster) come from archived per-fold predictions (`ext_a_original, ext_a_matched`, and `stage5_oof_predictions.csv.gz`). Entries report mean ± seed SD (deterministic for Ridge `Original` and `Purged`).

| **Model** | **Metric** | Original | Matched | Purged |
|---|---|---|---|---|
| Ridge B1 | Fam-Macro | 24.0739 | 23.9168 ± 0.0402 | 24.5162 |
| Ridge B1 | Row-Wtd | 24.8560 | 25.0962 ± 0.0398 | 24.6102 |
| Ridge B1 | MedAE | 23.6261 | 23.6881 ± 0.0395 | 23.2973 |
| Ridge B2 | Fam-Macro | 22.2485 | 22.3628 ± 0.1586 | 23.4399 |
| Ridge B2 | Row-Wtd | 24.7198 | 24.9896 ± 0.0651 | 25.0097 |
| Ridge B2 | MedAE | 21.7284 | 21.8489 ± 0.0769 | 22.3990 |
| B3_MLP_SeqMod | Fam-Macro | 21.3074 ± 0.6775 | 21.6355 ± 0.2307 | 22.5798 ± 0.4381 |
| B3_MLP_SeqMod | Row-Wtd | 24.5152 ± 0.3679 | 24.8276 ± 0.4036 | 24.1371 ± 0.3181 |
| B3_MLP_SeqMod | MedAE | 20.8212 ± 0.4248 | 21.3434 ± 0.3052 | 20.9767 ± 0.2829 |
| B4_Pos1D_SeqMod | Fam-Macro | 22.7913 ± 0.6610 | 22.7655 ± 0.6137 | 23.4905 ± 0.4968 |
| B4_Pos1D_SeqMod | Row-Wtd | 25.2494 ± 0.5322 | 25.4723 ± 0.5627 | 24.5718 ± 0.4581 |
| B4_Pos1D_SeqMod | MedAE | 21.4615 ± 0.5387 | 21.8565 ± 0.5820 | 21.2193 ± 0.4054 |
| M1_ModGNN_Full | Fam-Macro | 24.1054 ± 0.5375 | 23.8632 ± 0.4876 | 24.6263 ± 0.3731 |
| M1_ModGNN_Full | Row-Wtd | 25.7624 ± 0.3432 | 26.2244 ± 0.3828 | 24.7266 ± 0.5741 |
| M1_ModGNN_Full | MedAE | 21.7244 ± 0.6489 | 22.3433 ± 0.3282 | 21.0125 ± 0.4905 |

## Supplementary Note S5: Historical results and fixed-split sensitivities

These results document the original analysis and the intermediate repairs that kept its folds. The rebuilt comparisons appear in Note S6. Numerical agreement with the locked fits establishes the reproducibility of specific scores on the original records. It cannot validate the representation used to construct those records.

### S5.1 Source–dose connectivity and simulations

Across all 13 clinical targets in `CMsiRNAdb`, 7/13 are disconnected (*K* ≥ 2) under all-dosed observations (Supplementary Table S3). Harmonized molar filtering connects the pooled 13-target graph (*E* = 261, |*I*|= 59, |*J*| = 69, *K* = 1, *q* = 134), yet 6/13 individual targets remain disconnected (e.g., `HSD17B13`, `AGT`). `PNPLA3` (8× 16, *E* = 30, *K* = 2, *q* = 8 all-dosed) becomes connected after molar filtering (4 × 9, *K* = 1, *q* = 3) solely because all four patents in its second component use non-molar doses and are dropped wholesale. By Theorem 3, five disconnected graphs have *K* = 2 and two (`AGT, ANGPTL3`) have *K* = 3, so nine targeted anchor cells are the algebraic minimum for connectivity, conditional on feasible and scientifically comparable cross-component cells (which may be infeasible across non-molar strata). Because minimum anchors are cut edges 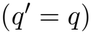, the cycle-space test, when defined, has power *α* against departures confined to them (Corollary 1).

In simulation we fixed an 18-observation bridging budget on `PNPLA3`’s real all-dosed topology across 200 Monte Carlo replicates (Figure S3; full metrics in Supplementary Table S4). A minimal spanning bridge (`Span_Hub`, Δ*q* = 0) restores connectivity (*K* : 2 → 1) but pins leverage at *h*_*e*_ = 1.0000 with near-zero residuals (0.0025 pp from 10^*−*4^ ridge regularization even at *σ*_int_ = 6 pp). Reallocating the same 18 observations into one redundant cycle (`CyclePlus1`, Δ*q* = +1) lowers worst-case effective resistance by 9.0% (7.187 → 6.538) and bridge leverage to *h*_*e*_ = 0.5540, cuts misspecified source-offset MAE by 13.1% (*σ*_int_ = 3) and 15.2% (*σ*_int_ = 6), and raises residuals well above the additive-null baseline (1.32 → 2.47*/*4.25 pp). Under the Theorem 4 cycle-space *F*_*W*_ test (Supplementary Table S4, lower block), minimal bridges remain blind to bridge-only non-additivity (rejection rate 0.030), whereas redundant cycles reject at 0.175*/*0.430 (`CyclePlus1`) and 0.275*/*0.545 (`CyclePlus2`) at *σ*_int_ = 3*/*6 pp. Because bridging cells carry unmodeled batch random effects (inflating `CyclePlus2` null size to 0.105), a post hoc known-variance diagonal GLS sensitivity (*V*_*e*_ = 36*/n*_*e*_ original, 64*/n*_*e*_ independently batched bridging cells, zero cross-cell covariance; Supplementary Table S5 and Note S4.1) restores calibrated null size (0.040–0.050), keeps minimal bridges blind (0.030), and confirms higher bridge-only power for `CyclePlus2` over `CyclePlus1` at *σ*_int_ = 6 pp (0.400 vs. 0.290).

### S5.2 Historical cleaning and deletion policies

#### Contamination Propagation (S0 → S2) and Purge Certificates

Fitting 5-fold leave-patent-out Ridge (*λ* = 25) on raw S0 data (including the −7,103,597% outlier in `CN115176007A`) yields a full-support S0 MedAE of `300.39` pp. On the same 38,002 in-range rows, MedAE was 298.42 pp under `S0` and 22.32 pp under `S2`. Under `S0`, errors for 18,934/38,002 (49.82%) exceeded 300.39 pp and those for 28,842 (75.90%) exceeded 50 pp (0 rows *>* 200 pp under `S2`; fold tracing and a separate single-record deletion control in Supplementary Note S4.2). Stratified duplicate forensics across all 43,078 raw rows separates broad antisense reuse (K1: 4,721 rows, 10.96%) from normalized six-field matches across filings (`K4:` 276 rows, 0.64%; Supplementary Table S6). Under the original guide-overlap rule, all five Track 1 folds pass *G*_FC_ isolation certificates with zero excess purge: *P*_min_ = 34,406 ≡ RealizedPurge = 34,406 (27.62% of nominal development support).

##### Comparison of deletion policies

Table S16 and Figure S4 report the fixed-test-set decomposition (2):

1. **Neural Family-Macro contrasts are inconclusive**. Across all three neural pairs (`M1`−`B4`, `B4`−`B3`, `M1`−`B3`; 9 seeds/arm), the interval for ℬ_matched_ spans zero (M1−B4: +0.0381, 97.5% *t*_8_ CI [−0.9523, +1.0285]). Seed SD was 0.91 pp for `Matched` and 0.36 pp for `Original`. From `Matched` to `Purged`, family-macro MAE rose by 0.7631 pp for `M1` and 0.7250 pp for `B4` (Supplementary Table S15). The two increases largely cancel in the contrast. The interval leaves the direction of the shift uncertain and does not establish that overlap is irrelevant (Table S16).
2. **Some secondary intervals exclude zero**. Under Row-Weighted MAE and MedAE, overlap-targeted removal shifts `M1`−`B4` by −0.5972 [−1.0693, −0.1252] and −0.6935 [−1.0561, −0.3310] (reversing MedAE from +0.2629 to −0.2068 pp), and shifts `M1`−`B3` MedAE by −0.9641 [−1.7260, −0.2023].
3. **Direction depends on contrast type, deletion granularity, and estimand**. For deterministic Ridge `B2`−`B1` (20 matched seeds), overlap-targeted removal shifts all three metrics significantly *positive* (Family-Macro 20-seed *t*_19_ 95% CI +0.4777 [+0.4010, +0.5543]; Supplementary Table S7), reversing Row-Weighted MAE from −0.1362 to +0.3994 pp (77.8% from non-overlapping test rows via global refitting; whole-cluster deletion reduces the Family-Macro shift to +0.0307 pp, Supplementary Note S4.2). Because model class and contrast type are confounded between Ridge and neural comparisons, purge-induced bias in the neural regime remains under-identified; our strongest Gate 2 evidence is the exact *P*_min_ certificate, the 49.82% contamination propagation, and the deterministic Ridge sign reversal.

**Figure S3:**
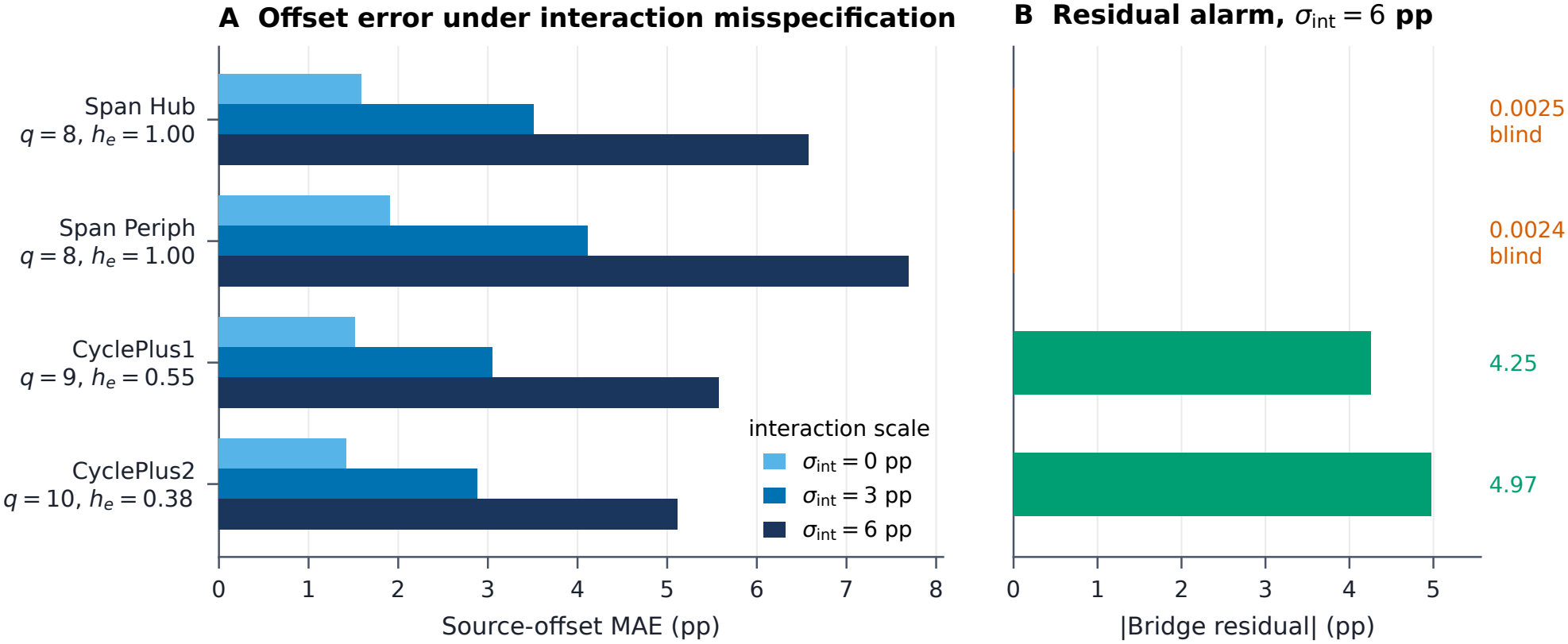
Gate 1: Equal-Budget Bridging of the Disconnected All-Dosed PNPLA3 **Graph. A**. Source-offset MAE under equal-budget (18-observation) bridging at three interaction scales; *q* is cycle rank and *h*_*e*_ bridge leverage. **B**. Mean absolute bridge residual at *σ*_int_ = 6 pp: minimal spanning bridges reflect only 10^*−*4^ ridge regularization (blind; Theorem 2), whereas redundant cycles trigger residual alarms. **Alt text:** At equal budget, redundant cycles expose discrepancies that single bridges absorb.

#### S5.3 Original family-weighted comparisons

All 450 scheduled historical fits yielded finite predictions, and all five Track 1 folds passed the original isolation checks. Under Equal-Family weighting across 45 families (Table S18), `M1_ModGNN_Full` (24.626 ± 0.373 pp) exceeds `B4_Pos1D_SeqMod` (23.491 ± 0.497) by +1.1357 pp (simultaneous 95% CI [+0.5888, +1.6826]) and `M3_ModGNN_NoCrossEdge` (matched to `B4` in active parameters) (23.544 ± 0.448) by +1.0820 pp ([+0.5828, +1.5811]). Both lower limits clear the +0.50 pp margin, establishing `MATERIAL_INFERIORITY` conditionally on the executed 31,138-row benchmark *d*_*j*_(*H*) and split certificates (48-family reweighting lowers the bounds to +0.4851 and +0.4322 pp; Supplementary Note S1.1). `B3_MLP_SeqMod` achieved the lowest Family-Macro MAE (22.580 ± 0.438), while `M1`−`M2` (+0.0357, [−0.515, +0.587]) was inconclusive. By design, the five models operate in a tightly bunched, low-signal regime (22.58–24.63 pp vs. 27.62 pp for B0_ConstMedian; Track 2 and per-seed tables in Supplementary Tables S1 and S9).

**Table S16:** Gate 2: Fixed-test-set comparisons of three deletion policies. Ridge (`B2` − `B1`, 20 matched seeds) ran on the 31,139-row Linux roster; neural contrasts (9 prime seeds/arm; 97.5% marginal *t*_8_ CIs using *t*_8,0.9875_ = 2.7515236, not multiplicity-adjusted across the nine contrasts) ran on the 31,138-row Windows roster (differing by 1 `PNPLA3/FAM_12` row; Supplementary Note S1.1). Notation maps to Eq. (2) as 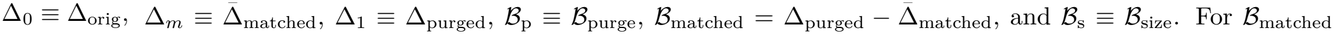, brackets give neural intervals and ± gives the Ridge seed SD (Ridge intervals in Supplementary Table S7).

| **Contrast** | **Metric** | Orig Δ<sub>0</sub> | Match Δ<sub>*m*</sub> | Purg Δ<sub>1</sub> | ℬ<sub>p</sub> | ℬ<sub>matched</sub> **(CI or SD)** | ℬ<sub>s</sub> |
|---|---|---|---|---|---|---|---|
| Ridge B2−B1 | Fam-Macro | −1.8254 | −1.5540 ± 0.1638 | −1.0763 | +0.7491 | **+0.4777 ± 0.1638** | +0.2714 |
| Ridge B2−B1 | Row-Wtd | −0.1362 | −0.1065 ± 0.0657 | **+0.3994** | +0.5356 | **+0.5060 ± 0.0657** | +0.0296 |
| Ridge B2−B1 | MedAE | −1.8977 | −1.8392 ± 0.0858 | −0.8983 | +0.9994 | **+0.9409 ± 0.0858** | +0.0586 |
| M1−B4 | Fam-Macro | +1.3142 ± 0.3641 | +1.0976 ± 0.9131 | +1.1357 ± 0.5963 | −0.1784 | +0.0381 [−0.9523, +1.0285] | −0.2165 |
| M1−B4 | Row-Wtd | +0.5130 ± 0.5147 | +0.7521 ± 0.3465 | +0.1549 ± 0.7504 | −0.3582 | **−0.5972** [−1.0693, −0.1252] | +0.2390 |
| M1−B4 | MedAE | +0.2629 ± 0.8527 | +0.4867 ± 0.5093 | **−0.2068 ± 0.7617** | −0.4697 | **−0.6935** [−1.0561, −0.3310] | +0.2238 |
| B4−B3 | Fam-Macro | +1.4839 ± 0.9084 | +1.1300 ± 0.5836 | +0.9108 ± 0.6572 | −0.5731 | −0.2193 [−1.0797, +0.6411] | −0.3538 |
| B4−B3 | Row-Wtd | +0.7342 ± 0.7655 | +0.6447 ± 0.8284 | +0.4347 ± 0.4587 | −0.2995 | −0.2100 [−0.9165, +0.4965] | −0.0895 |
| B4−B3 | MedAE | +0.6403 ± 0.7713 | +0.5132 ± 0.7906 | +0.2426 ± 0.4341 | −0.3977 | −0.2706 [−0.7490, +0.2078] | −0.1271 |
| M1−B3 | Fam-Macro | +2.7980 ± 0.8260 | +2.2277 ± 0.4941 | +2.0465 ± 0.4972 | −0.7515 | −0.1812 [−0.8810, +0.5186] | −0.5704 |
| M1−B3 | Row-Wtd | +1.2473 ± 0.4605 | +1.3968 ± 0.6012 | +0.5895 ± 0.6419 | −0.6577 | −0.8072 [−1.6552, +0.0408] | +0.1495 |
| M1−B3 | MedAE | +0.9032 ± 0.5114 | +0.9999 ± 0.4862 | +0.0358 ± 0.5752 | −0.8674 | **−0.9641** [−1.7260, −0.2023] | +0.0967 |

**Figure S4:**
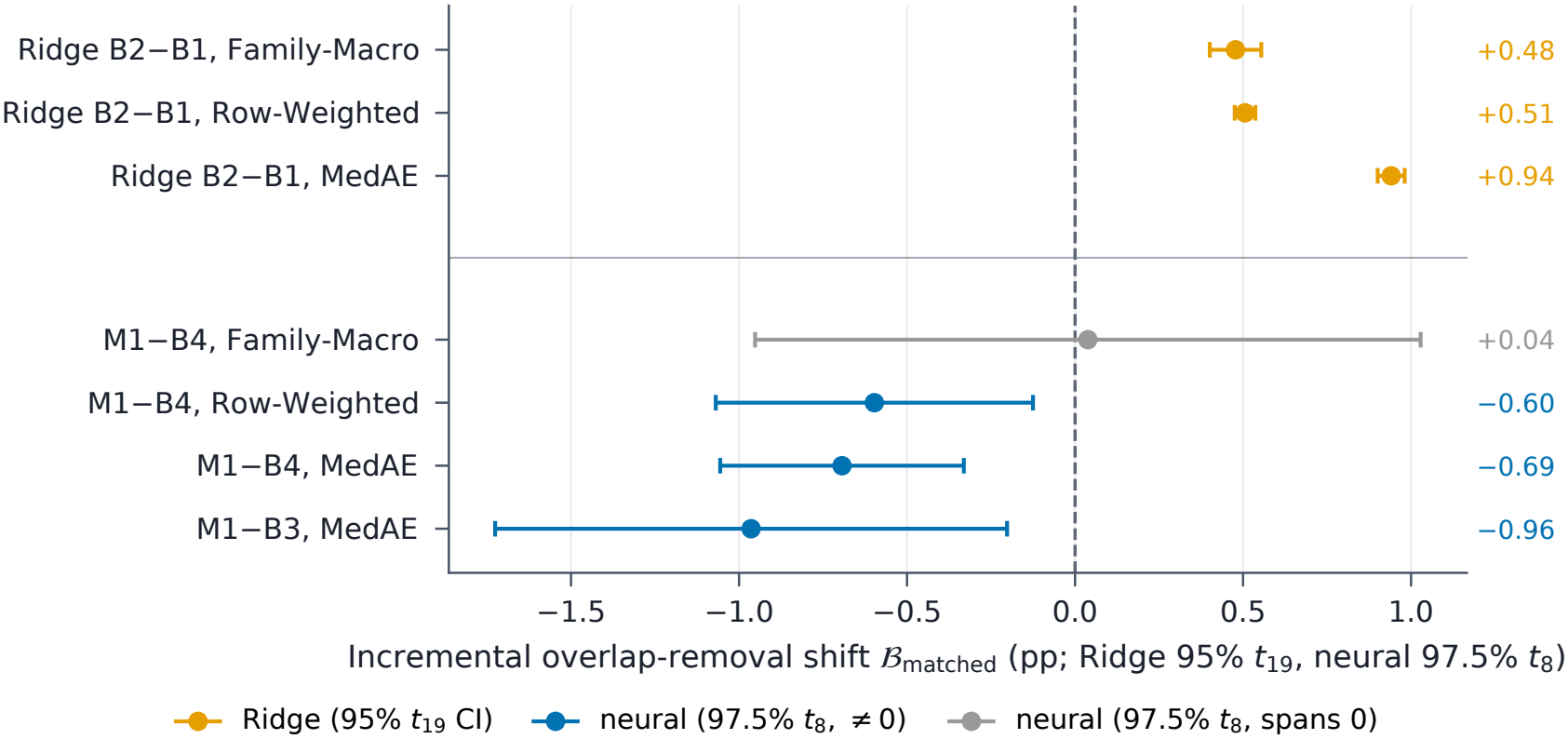
Gate 2: Incremental Overlap-Removal Shift on a Fixed Test Set. 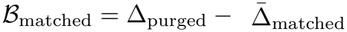 (Eq. 2) for Ridge (20-seed *t*_19_ 95% CIs; Supplementary Table S7) and selected neural contrasts (primary `M1`−`B4` plus `M1`−`B3` MedAE; exploratory 97.5% marginal *t*_8_ CIs across 9 seeds; all nine neural contrasts in Table S16). **Alt text:** Overlap removal shifts Ridge contrasts upward. Neural shifts vary by metric and model pair.

*Pairwise order*. Within a fixed candidate set, a strict ranking survives reweighting exactly when every pair retains its order. In a post hoc count under the original parser (Table S17), 5*/*10 distinct pairs changed order across the three MAE weightings. All 4 comparisons involving `M1` changed, compared with only 1*/*6 among the remaining models (`B4` versus `M3`). Report which pairs change alongside any change of leader.

*Candidate set*. Adding single-run references `B0`–`B2` moves `M1` from 5/4/1 of five to 6/5/1 of eight (family/row/cluster) without changing any original pairwise contrast. Among five eligible third-party `siRBench` predictors, the MAE leader survives reweighting even though second and third place swap (Supplementary Table S12).

##### When does the order survive reweighting?

Equation (3) holds to 0.0000 pp for the audited contrasts. For deterministic Ridge (`B2`−`B1`), the shift *c* = +2.1092 pp exceeds the magnitude of the original gap and reverses the order (−1.6803 → +0.4289 pp). For `M1`−`B4`, the shift *c* = −0.981 pp offsets 86.4% of the gap without reversing it (Figure S5B, same 90 frozen Track 1 fits).

Equal-Family MAE gives +1.136 pp [+0.589, +1.683]. The lower limit exceeds the +0.50 pp margin. Under Equal-Row MAE, `B4` still has lower error, but the contrast is +0.155 pp [−0.533, +0.843]. Under Equal-Cluster MAE, `M1` has lower error (−0.508 pp [−0.901, −0.115]). This interval excludes zero but straddles −0.50 pp. Both sensitivity intervals are inconclusive under the prespecified margin. Row MedAE gives −0.207 pp. With the original parser, `M1` ranks fifth, fourth and first under the three MAE weightings, respectively (Table S17).

##### Four-Interval Uncertainty Comparison (Owen Guardrail)

All four intervals use the same frozen Track 1 predictions and do not estimate performance after refitting on new families. For `M1`−`B4` (20,000 draws per bootstrap, Figure S5A), conditional training uncertainty (*t*_8_ width 1.094 pp; seed-only bootstrap 0.731 pp) is dwarfed by evaluation-population uncertainty: family-only bootstrap width (3.469 pp, [−0.322, +3.147]) is 4.74× the seed-only width and 93.5% of the crossed pigeonhole bootstrap width (3.709 pp, [−0.433, +3.277]). These are width ratios, not an additive variance decomposition.

**Table S17:**
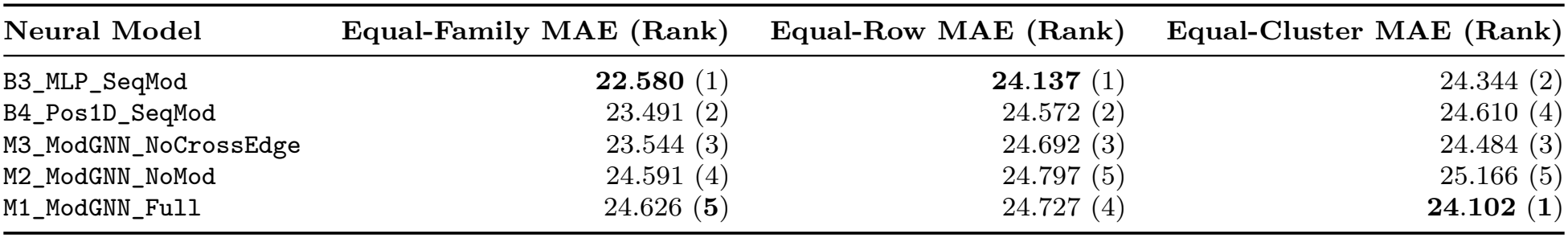
Gate 3: Track 1 Rankings Under the Original Parser. (mean MAE in pp and rank out of 5 across 9 seeds; identical 225 frozen Track 1 fits across five models and five folds from `sap_unblinded_analysis.json`). See Table S20 for the post hoc repair.

### S5.4 Influence and precision weighting in the original panel

Complete 45-family LOFO diagnostics on the frozen predictions isolate one extreme-leverage singleton: `FAM_10` (*n*_10_ = 1, 0.0032% of rows) receives 1*/*45 = 2.22% Equal-Family weight, an amplification of Λ_10_ = 31,138*/*45 ≈ 692× (Eq. 4). Deleting `FAM_10` cuts `M1`−`B4` by 68.6% (+1.1357 → +0.357 pp, [−0.105, +0.819], `INCONCLUSIVE`; implied *d*_10_ = +35.41 pp) and `M1`−`M3` by 53.7% (+1.0820 → +0.501 pp, [+0.103, +0.900], `INCONCLUSIVE`; *d*_10_ = +26.64 pp). By the Binomial multiplicity law (Eq. 5), `FAM_10` alone accounts for 74.25% (`M1`−`B4`) and 67.40% (`M1`−`M3`) of family-only bootstrap variance; both margins survive 37/45 family deletions but only 2/9 seed deletions (detailed draw breakdown in Supplementary Note S4.3).

**Table S18:**
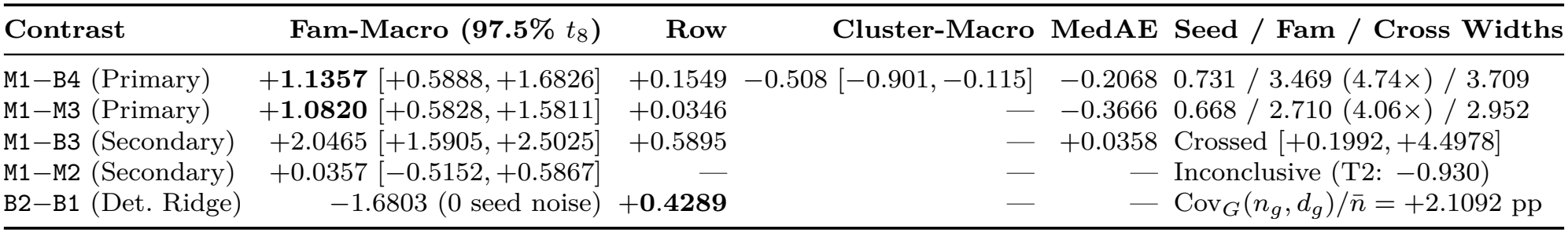
Gate 3: Locked Track 1 Confirmatory Contrasts, Alternative Weighting Targets, and 4-Interval Widths. (`sap_unblinded_analysis.json` and `sap_report.json`, MedAE is the paired per-seed MedAE contrast; widths computed before rounding; 450/450 finite runs; 97.5% marginal *t*_8_ intervals give Bonferroni simultaneous 95% coverage for the two primary Equal-Family contrasts only). The deterministic Ridge row (`B2 − B1`) comes from the 31,138-row Windows Track 1 roster (`diagnostics_summary.json`, 34,406 purged positions) and therefore differs from the 31,139-row Linux fixed-*λ* Exp. 1 purged arm in Table S16 (−1.0763 / +0.3994 pp).

| **Contrast** | **Fam-Macro (97.5%** *t*<sub>8</sub>**)** | **Row** | **Cluster-Macro** | **MedAE** | **Seed / Fam / Cross Widths** |
|---|---|---|---|---|---|
| M1−B4 (Primary) | +**1.1357** [+0.5888, +1.6826] | +0.1549 | −0.508 [−0.901, −0.115] | −0.2068 | 0.731 / 3.469 (4.74×) / 3.709 |
| M1−M3 (Primary) | +**1.0820** [+0.5828, +1.5811] | +0.0346 | — | −0.3666 | 0.668 / 2.710 (4.06×) / 2.952 |
| M1−B3 (Secondary) | +2.0465 [+1.5905, +2.5025] | +0.5895 | — | +0.0358 | Crossed [+0.1992, +4.4978] |
| M1−M2 (Secondary) | +0.0357 [−0.5152, +0.5867] | — | — | — | Inconclusive (T2: −0.930) |
| B2−B1 (Det. Ridge) | −1.6803 (0 seed noise) | +**0.4289** | — | — | Cov<sub>*G*</sub>(*n<sub>g</sub>*, *d<sub>g</sub>*)/*n̄* = +2.1092 pp |

#### Pairwise order

Within a fixed candidate set, a strict ranking survives reweighting exactly when every pair retains its order. In a post hoc count under the original parser (Table S17), 5*/*10 distinct pairs changed order across the three MAE weightings. All 4 comparisons involving `M1` changed, compared with only 1*/*6 among the remaining models (`B4` versus `M3`). Report which pairs change alongside any change of leader.

#### Candidate set

Adding single-run references `B0–B2` moves `M1` from 5/4/1 of five to 6/5/1 of eight (family/row/cluster) without changing any original pairwise contrast. Among five eligible third-party `siRBench` predictors, the MAE leader survives reweighting even though second and third place swap (Supplementary Table S12).

#### When does the order survive reweighting?

Equation (3) holds to 0.0000 pp for the audited contrasts. For deterministic Ridge (`B2 − B1`), the shift *c* = +2.1092 pp exceeds the magnitude of the original gap and reverses the order (− 1.6803 → +0.4289 pp). For `M1 − B4`, the shift *c* = − 0.981 pp offsets 86.4% of the gap without reversing it (Figure S5B, same 90 frozen Track 1 fits).

Equal-Family MAE gives +1.136 pp [+0.589, +1.683]. The lower limit exceeds the +0.50 pp margin. Under Equal-Row MAE, `B4` still has lower error, but the contrast is +0.155 pp [− 0.533, +0.843]. Under Equal-Cluster MAE, M1 has lower error (− 0.508 pp [− 0.901, − 0.115]). This interval excludes zero but straddles − 0.50 pp. Both sensitivity intervals are inconclusive under the prespecified margin. Row MedAE gives − 0.207 pp. With the original parser, `M1` ranks fifth, fourth and first under the three MAE weightings, respectively (Table S17).

#### Four-Interval Uncertainty Comparison (Owen Guardrail)

All four intervals use the same frozen Track 1 predictions and do not estimate performance after refitting on new families. For `M1 − B4` (20,000 draws per bootstrap, Figure S5A), conditional training uncertainty (*t*_8_ width 1.094 pp; seed-only bootstrap 0.731 pp) is dwarfed by evaluation-population uncertainty: family-only bootstrap width (3.469 pp, [− 0.322, +3.147]) is 4.74× the seed-only width and 93.5% of the crossed pigeonhole bootstrap width (3.709 pp, [− 0.433, +3.277]). These are width ratios, not an additive variance decomposition.

### S5.4 Influence and precision weighting in the original panel

Complete 45-family LOFO diagnostics on the frozen predictions isolate one extreme-leverage singleton: `FAM_10` (*n*_10_ = 1, 0.0032% of rows) receives 1*/*45 = 2.22% Equal-Family weight, an amplification of Λ_10_ = 31,138*/*45 ≈ 692× (Eq. 4). Deleting `FAM_10` cuts `M1 − B4` by 68.6% (+1.1357 → +0.357 pp, [− 0.105, +0.819], `INCONCLUSIVE`; implied *d*_10_ = +35.41 pp) and `M1 − M3` by 53.7% (+1.0820 → +0.501 pp, [+0.103, +0.900], `INCONCLUSIVE`; *d*_10_ = +26.64 pp). By the Binomial multiplicity law (Eq. 5), `FAM_10` alone accounts for 74.25% (`M1 − B4`) and 67.40% (`M1 − M3`) of family-only bootstrap variance; both margins survive 37/45 family deletions but only 2/9 seed deletions (detailed draw breakdown in Supplementary Note S4.3).

**Figure S5:**
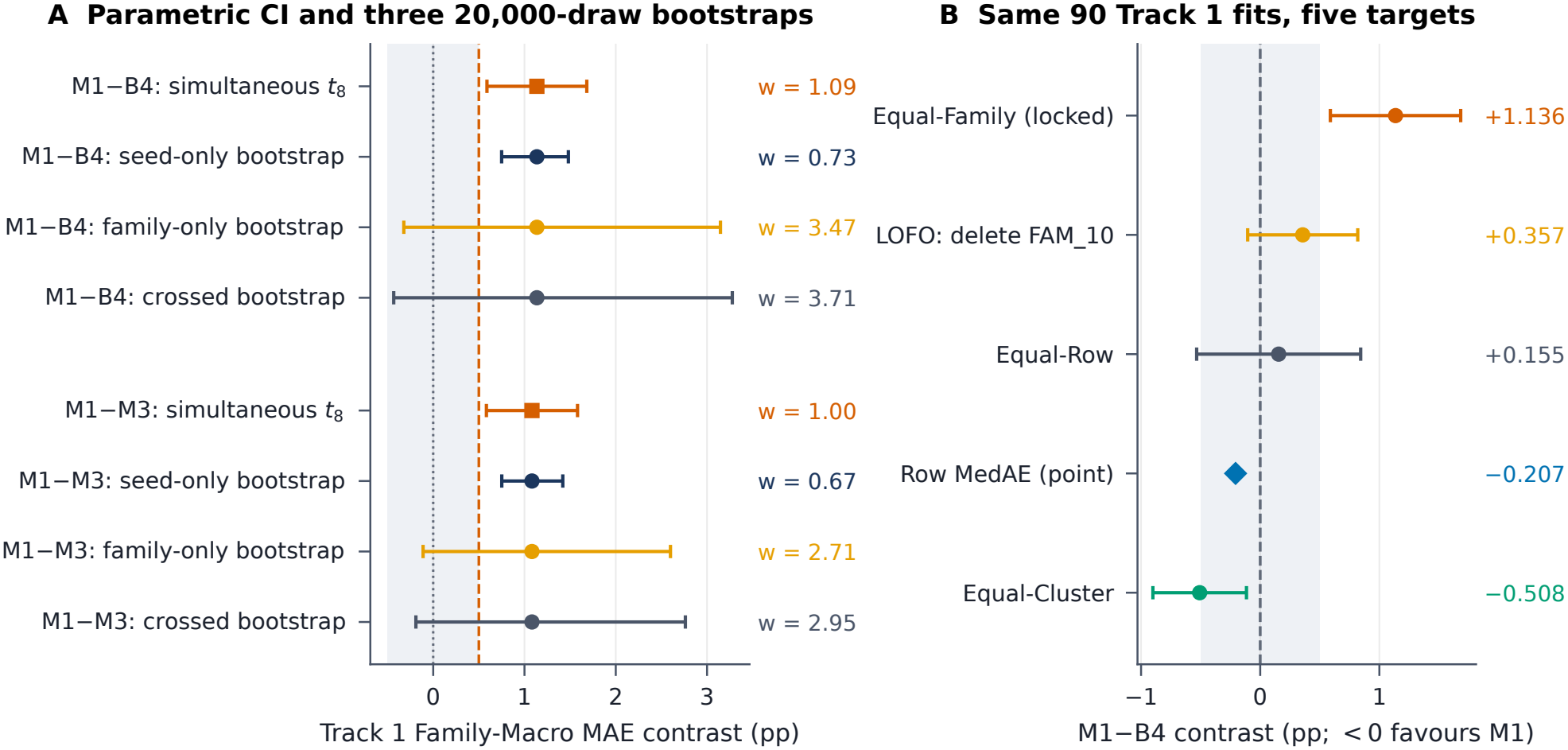
Gate 3 Uncertainty Anatomy and Estimand Reversal. **A**. Four-interval forest plot comparing conditional seed uncertainty (simultaneous *t*_8_ and seed-only bootstrap) against family-level and crossed resampling; *w* is interval width (pp), shaded band is ± 0.50 pp, dashed line marks +0.50 pp. **B**. Same 90 frozen Track 1 fits with the original parser for `M1 − B4` under different weighting targets and single-family deletion. **Alt text:** Family resampling gives wider intervals than seed resampling. Row weighting preserves the M1 versus B4 order but loses the inferiority decision. Cluster weighting reverses the order.

Applying Proposition 1 post hoc across the same 135 frozen Track 1 fits without refitting (selected points in Supplementary Table S10, full curve in Figure S2 and details in Note S4.3) confirms three effects. First, at the DerSimonian–Laird [15] estimate 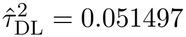, `FAM_10`’s leverage drops from 691.96× to 42.48× (share 2.2222% → 0.1364%; computed at full internal precision, the exact leverage-cap inverse for Λ_10_ ≤ 42.48 is *τ* ^2^ = 0.05149586804068377, whereas evaluating at the six-decimal rounded DL estimate 0.051497 yields unrounded leverage 42.4808×; Supplementary Note S4.3). Second, observed 20,000-draw family-bootstrap widths narrow by 52.2% for `M1−B4` (3.403 → 1.627 pp) and 43.8% for `M1−M3` (2.719 → 1.529 pp). Third, estimand sensitivity persists: at 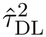 both contrasts shrink to span zero (+0.2578 pp [−0.1559, +0.6715] for `M1−B4`; +0.2419 pp [−0.1513, +0.6352] for `M1−M3`; simultaneous *t*_8_ coverage is pointwise at fixed *τ* ^2^ and omits weight-estimation uncertainty).

### S5.5 Historical transfer and third-party predictions

Outside the three core gates, SAP §12 designated three models (`M1, M2, B4`) for frozen zero-shot transfer before accessing `siRBench` labels. Across 135 matched historical Track 1 fits of these three models, the differences in aggregate held-out MAE per fit were max |ΔMAE| = 0.0246 pp (mean |ΔMAE| = 0.0006 pp). All 45 checkpoints per model were evaluated zero-shot on guide-15-mer-disjoint Zenodo v4 `siRBench` (*N*_*B*_ = 4,094; fixing log_10_(dose) = 0 and canonical unmodified 19-nt complements; Table S19, Figure S6). Zero-shot prediction requires no target-label fitting, whereas concordance scoring (*A*_*h*_, *τ*_*b*_) necessarily uses the held-out target outcomes: within each eligible stratum *h*, among unequal-outcome pairs (*y*_*i*_ ≠ *y*_*j*_), 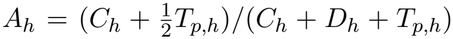 counts concordant (*C*_*h*_), discordant (*D*_*h*_), and prediction-tied (*T*_*p,h*_) pairs (excluding outcome ties and averaging equally over eligible strata, so a constant predictor scores 0.5); only the separate supervised recalibration step fits *y* ≈ *a* + *bŷ* (*b* ≥ 0, L1 loss) within 15-mer cluster-blocked 5-fold cross-fitting.

**Table S19:** External Validity on Authoritative Zenodo v4 siRBench. (*N* = 4,098; guide-15-mer-disjoint *N*_*B*_ = 4,094; 4 overlapping rows = 0.10%). All 5/5 models were replayed under the unified 31,138-row Windows RTX 4080 CUDA roster and exact `sap_evaluator.transfer.fit_l1_affine` solver (zero fallback; `ext_b_all5_unified_replay.json`). Zero-shot prediction uses no target-label fitting. Concordance (*A*_*h*_, *τ*_*b*_) is scored against target labels for each of 45 frozen fits. The target median, L1 shift and affine maps share identical folds under **15-mer Union-Find cluster-blocked 5-fold cross-fitting** (target median MAE = 16.51 pp, with *G*_pred_ reported as a point estimate only; ensemble affine reference: `M2` 14.37, `M1` 14.85, `B4` 15.43, post hoc `B3` 14.72, post hoc `M3` 15.38 pp). The bottom two rows complete all 5/5 neural models as zero-tuning **post hoc exploratory (outside SAP §12)** transfers. All-rows metrics agree to *<* 0.0005 in *A*_*h*_*/τ*_*b*_ and ≤ 0.02 pp in MAE.

| **Model (***N<sub>B</sub>* = 4,094**)** | **Zero-Shot** *A<sub>h</sub>* | *τ<sub>b</sub>* | **Per-Fit Raw** | **Per-Fit Shift** | **Per-Fit Affine** | *G*<sub>cal</sub> **/** *G*<sub>pred</sub> |
|---|---|---|---|---|---|---|
| M2_ModGNN_NoMod | **0.6256 ± 0.0200** | +**0.2389** | 19.15 ± 2.83 | 16.57 ± 0.93 | **15.11 ± 0.37** | +**4.03** / +**1.39** |
| M1_ModGNN_Full | 0.6036 ± 0.0223 | +0.1963 | 16.82 ± 1.10 | 16.35 ± 0.87 | 15.54 ± 0.38 | +1.27 / +0.97 |
| B4_Pos1D_SeqMod | 0.5699 ± 0.0387 | +0.1330 | 17.47 ± 1.06 | 16.58 ± 0.91 | 15.95 ± 0.47 | +1.52 / +0.56 |
| B3_MLP_SeqMod (post hoc) | 0.6158 ± 0.0274 | +0.2201 | **16.56 ± 1.37** | **15.80 ± 0.88** | 15.38 ± 0.41 | +1.18 / +1.13 |
| M3_ModGNN_NoCrossEdge (post hoc) | 0.5735 ± 0.0334 | +0.1390 | 17.16 ± 0.77 | 16.41 ± 0.70 | 15.90 ± 0.46 | +1.26 / +0.61 |

Two findings emerge (with full 15-mer-component bootstrap, 11/11 leave-one-stratum-out sign checks, and a post hoc `LightGBM_L1` non-neural control reproducing the same reversals in Supplementary Table S11 and Note S4.4):

#### 1. Cross-dataset, cross-metric rank reversal and calibration masking

On unmodified `siRBench`, descriptive scale-free ranking reverses to `M2` (*A*_*h*_ = 0.6256 ± 0.0200) *>* `M1` (0.6036 ± 0.0223) *>* `B4` (0.5699 ± 0.0387; `M2–M1` +0.0221, 95% CI [+0.0063, +0.0378]). Yet under uncalibrated raw MAE, `M2` appears *worst* (19.15 ± 2.83 pp) and gains 4.03 pp in MAE with affine calibration (2.58 pp shift-only). Cross-fitted L1 affine recalibration gives `M2` the lowest MAE (15.11 ± 0.37 pp, *G*_pred_ = +1.39 pp vs. the 16.51 pp target-median baseline). Post hoc unified 5/5 replay confirms `M2` still leads `B3` on *A*_*h*_ (0.6256 vs. 0.6158, CI spanning zero) and affine MAE (15.11 vs. 15.38 pp, CI excluding zero), while `M3` tracks `B4`.

#### 2. Zero-training third-party audit on official siRBench v4 predictions

Auditing official `siRBench` v4 baseline predictions (`grouped` test panel, *N* = 3,051, 7 studies, `Huesken` 77.4%; Supplementary Table S12) shows Equal-Row MAE is lower than Equal-Source MAE by 7.8–9.0 pp. Leading with the five primary-eligible predictors (excluding both `iscore_2007` variants due to `Huesken` training overlap [8]), loss-based weighting preserves Rank 1 (`guide_thermodynamic_ridge`) while swapping Ranks 2 and 3 under Equal-Source MAE (1 tabulated loss-based inversion), and switching to within-source *A*_*h*_ produces 2 metric-shift inversions dropping Rank 1 (0.7073) to Rank 3 behind `guide_ridge` (0.7096) and `thermodynamic_ridge` (0.7078). Full 7-predictor archive sensitivity adds Rank 1/2 flips (6 tabulated loss-based and 8 *A*_*h*_ inversions; Supplementary Note S4.4).

**Figure S6:**
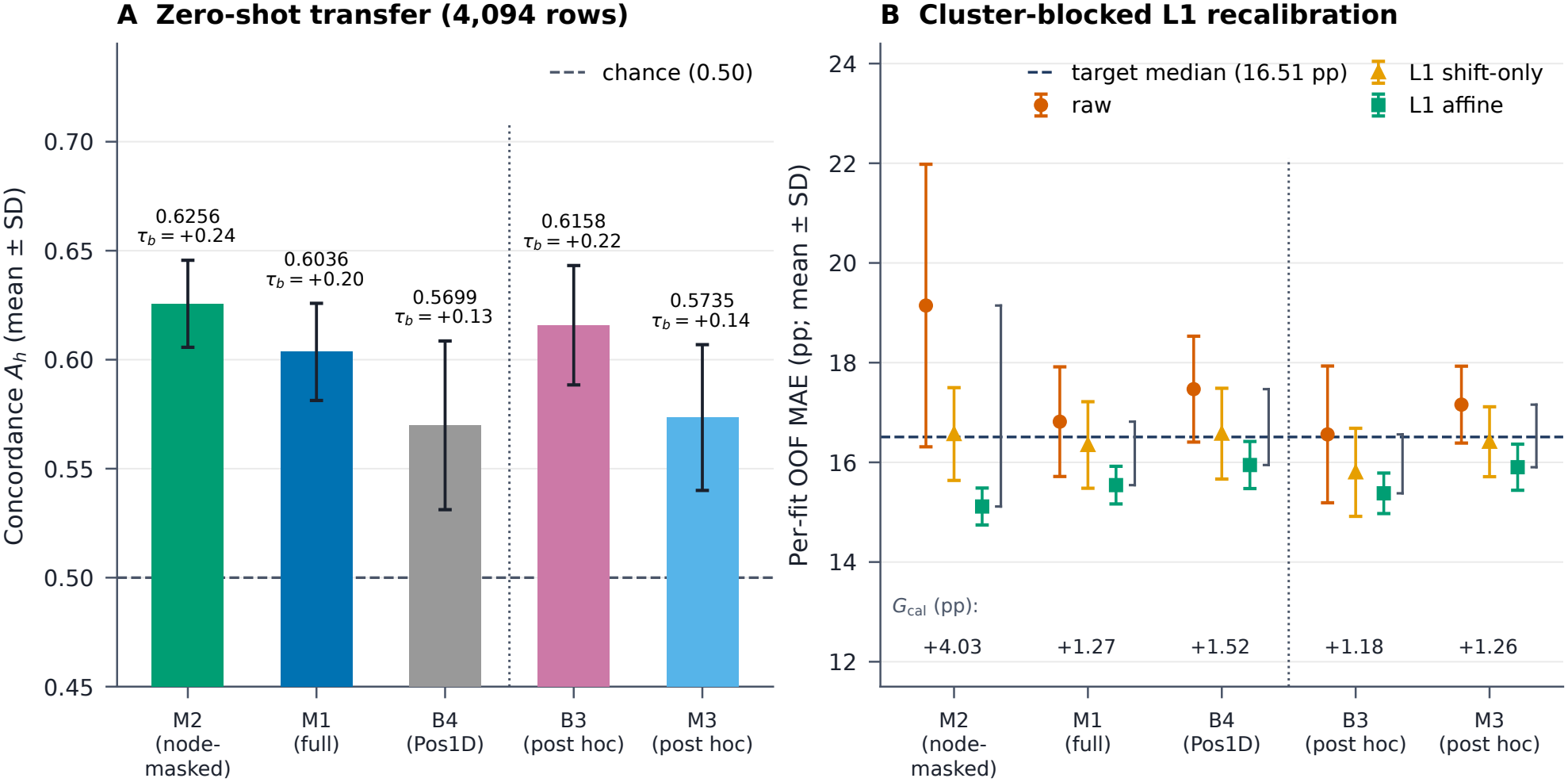
External Validity on Zenodo v4 siRBench (*N* = 4,094 Disjoint Rows, All 5/5 Models). **A**. Scale-free zero-shot concordance *A*_*h*_ (locked SAP §12 ordering `M2` *>* `M1` *>* `B4`; post hoc `B3`, `M3` right of dotted line). **B**. Per-fit MAE before (raw) and after separate cluster-blocked 5-fold L1 shift-only and affine recalibration (mean ± SD across 45 frozen fits); *G*_cal_ = MAE_raw_ − MAE_affine_ exposes calibration masking of M2. **Alt text:** `M2` has the highest mean concordance and the largest raw error. Its mean error is lowest after affine recalibration.

### S5.6 Representation errors and repairs on the original folds

Following unblinding, a post hoc audit (leaving the locked `v1.2.2` record unmodified) uncovered two duplex-parsing defects in the locked preprocessing code. First (*Bug #1*), base extraction fell back to the cleaned sequence before `ModMapper` tokens, shifting positions 7–20 by 1 nt around the `7*Abasic` site in singleton `FAM_10` (Watson–Crick pairs 10*/*19 → 18*/*19). Second (*Bug #2*), zero-offset 25-nt truncation misaligned cross-strand edges on 1,882*/*31,138 (6.04%) Windows rows (rows with *<* 15 Watson–Crick pairs drop from 1,917 to 56), led by 1,605 26/26-nt rows of `FAM_06`.

Jointly repairing both bugs (`ModMapper`-first parsing, 27-nt slots, 2D antiparallel alignment) across all five models in Arm A (locked *y*, 225 fits) and four models in Arm B (order-invariant ukey group-mean *y*, 180 fits; Table S20, Supplementary Table S13, row-level OOF SHA-256 `80a5356c…`) moves descriptive Arm A Equal-Family contrasts from +1.14 to −0.27 pp (marginal 97.5% CI [−0.55, +0.01], inconclusive) for `M1−B4` and from +1.08 to −0.33 pp ([−0.77, +0.11]) for `M1−M3`, while `M1−M2` shifts to −1.12 pp ([−1.67, −0.57]). Under nine-seed mean MAE, `B3` now ranks 1st/5 across all three weightings in Arm A (and 1st/4 in Arm B), though `B3−M1` Equal-Family (−0.469 pp, 97.5% CI [−1.204, +0.267]) does not establish uniform superiority, and `M1`’s locked 5th-to-1st reversal collapses to 2nd/5 (Equal-Family) vs. 3rd/5 (Equal-Row and Equal-Cluster). The `M1−B4` Equal-Cluster advantage shrinks from − 0.51 to +0.02 pp ([− 0.43, +0.47]), while `M1 − M3` Equal-Cluster and Equal-Row remain inconclusive.

Arithmetic 45-family decomposition assigns 70.4% of the `M1 − B4` Equal-Family shift and 64.7% of `M1 − M3` to `FAM_10` (`M1` MAE 63.46 → 13.89 pp; without a factorial repair design, separate causal shares of Bugs #1 and #2 are unidentified). Notably, `FAM_10` is a preprocessing-created singleton merging two distinct `CN114685585A` conjugates (`GLY-Ac` vs. `GLY-iBu`, 92.43% vs. 93.14%) whose normalized tokens coincide. Comparing active nodes and typed cross-edges, 18/45 families were unchanged on both dimensions yet still shifted under refitting (including `FAM_44` (*n* = 43; `M1 − B4` +10.51 → − 1.93 pp)). Under the revised parser on the fixed folds, 178 Track 1 test rows shared a guide 15-mer and 600 shared a passenger 15-mer with outer development sets (624 rows in the union); excluding these 624 rows from scoring alone, without re-splitting or refitting, retained all 45 families, kept B3 first everywhere, and shifted Arm A `M1` ranks to 2/4/2 (full nine-point and Arm B audit in Supplementary Note S4.5).

**Table S20:** Post hoc Track 1 rankings under joint repair. MAE (pp) averaged over nine seeds, followed by the rank of the mean within each column. A retains the locked outcomes. B uses group means and omits `M2`. See Table S17 for the locked ranking. Scores are rounded once from the archived predictions. The lowest mean need not establish superiority.

| **Model** | **A Fam** | **A Row** | **A Clust** | **B Fam** | **B Row** | **B Clust** |
|---|---|---|---|---|---|---|
| B3 | **22.544** (**1**) | **24.184** (**1**) | **24.355** (**1**) | **22.411** (**1**) | **24.156** (**1**) | **24.280** (**1**) |
| B4 | 23.279 (3) | 24.699 (2) | 24.598 (2) | 23.286 (3) | 24.598 (2) | 24.550 (3) |
| M3 | 23.339 (4) | 24.776 (5) | 24.637 (4) | 23.350 (4) | 24.734 (4) | 24.630 (4) |
| M2 | 24.131 (5) | 24.759 (4) | 25.335 (5) | — | — | — |
| M1 | 23.012 (2) | 24.736 (3) | 24.619 (3) | 23.096 (2) | 24.697 (3) | 24.505 (2) |

## Supplementary Note S6: Rebuilt evaluation and selection boundaries

### S6.1 Retrospective panel (Arm C)

This is a joint reanalysis following the representation audit in Note S5. The original SAP and its historical record are unchanged. We required a patent identifier, at least 15 cleaned bases on each strand, a positive molar concentration and inhibition between 0 and 100. Within a key comprising patent, both cleaned sequences, both modification strings, normalized concentration, cell type and administration time, we averaged inhibition and took the record with the smallest identifier as the representative. The key does not distinguish every conjugate. For example, the two conjugates in `CN114685585A` still yield a single evaluation record. The historical identifier `FAM_10` applies only to the old grouping.

We linked patents sharing a title of at least eight characters or at least five distinct guide sequences, taking connected components. Outcome agreement was excluded from family linkage. This choice leaves the eligibility filter and outcome aggregation in place. We retained the largest component by number of families in the family–dose graph. The revised representation uses 27 positions per strand and antiparallel alignment. We formed a single set of 15-mers per record by pooling cleaned and parsed versions of both strands. Sharing any member generated a link, including links between different strand roles. Connectivity was transitive.

We assigned families in decreasing size order to the least populated fold, then purged development records in test clusters. The execution report records 34,685 deletions out of 124,556 nominal development positions. The same record can contribute in several folds. Within development sets, approximately 15% of the retained clusters were held out for validation per seed. Cluster assignments separated fitting and validation rows. Standardization for tabular and dose covariates used the outer development set, including validation covariates. The separation claim concerns cluster membership. Outer test rows did not enter that standardization. The models used the historical optimization settings in Note S2, with epoch selection by validation MAE.

**Table S21:** Rebuilt five-model panel. Entries are nine-seed mean MAE in pp. The final column omits one aggregated family from Equal-Family scoring without refitting. Lower is better. The lowest mean in a column does not establish material superiority.

| Model | Family | Row | Cluster | Family without singleton |
|---|---|---|---|---|
| B3 | 23.3080 | 24.7098 | 24.7295 | 22.9051 |
| B4 | 23.1408 | 24.6910 | 25.3519 | 23.4073 |
| M1 | 23.3151 | 25.0229 | 25.3077 | 23.6919 |
| M2 | 24.2070 | 24.9488 | 25.3447 | 24.5092 |
| M3 | 23.2413 | 24.7606 | 25.4711 | 23.5096 |

#### Complete 48-family leave-one-family-out (LOFO) survival audit

Holding the 1,401,255 out-of-fold predictions fixed and omitting each of the 48 families in turn from Equal-Family scoring (without refitting) assesses four distinct outcomes: the top-two shortlist ({B4, M3}) changes in 8*/*48 deletions (`FAM48_06`, `FAM48_11`, `FAM48_14`, `FAM48_16`, `FAM48_26`, `FAM48_30`, `FAM48_35, FAM48_39`); the winner (B4) changes in 4*/*48 (`FAM48_11` [*n* = 1 → B3], `FAM48_26` [*n* = 4 → B3], `FAM48_30` [*n* = 12 → M1], `FAM48_38` [*n* = 984 → M3]); the B3 minus B4 point difference flips sign (*<* 0) in 2*/*48 (`FAM48_11`: − 0.5023 pp [− 1.0999, +0.0953]; `FAM48_26`: − 0.0779 pp [− 0.9652, +0.8095]); and the B3 minus B4 materiality decision remains `INCONCLUSIVE` in all 48*/*48 deletions (`M1 − B4` changes decision in 1*/*48). Across the 47 non-singleton families, B3 minus B4 spans [− 0.0779, +0.4825] pp (median +0.1628 pp), whereas omitting the singleton `FAM48_11` alone shifts B3 minus B4 by − 0.6695 pp (+0.1672 → − 0.5023 pp). As a fixed-prediction deletion check, this LOFO audit quantifies scoring sensitivity rather than new-family generalization or alternative-split stability.

### S6.2 What the endpoints certify

Let *S* be a proposed top-*k* set and *W* a finite set of candidate weight vectors over a common panel, with convex hull conv(*W*). For model *i* let *l*_*i*_ be its fixed vector of absolute errors averaged across seeds, with *L*_*i*_(*w*) = *w*^*⊤*^*l*_*i*_ and *d*_*ij*_(*w*) = *L*_*i*_(*w*) − *L*_*j*_(*w*) = *w*^*⊤*^(*l*_*i*_ − *l*_*j*_). Strict selection of *S* throughout conv(*W*) is equivalent to *d*_*ij*_(*w*) *<* 0 for every *i* ∈ *S, j ∉ S* and *w* ∈ *W*. Indeed each difference at a convex combination is the corresponding convex combination of the differences. Necessity follows by considering the original weight vectors. Ties within *S* do not change its membership. A tie across its boundary precludes unique selection. Defining the minimal selection margin

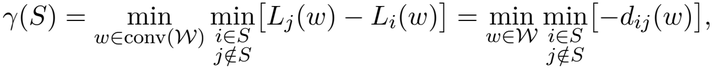

we obtain strict survival throughout conv(*W*) iff *γ*(*S*) *>* 0, a boundary tie when *γ*(*S*) = 0, and failure for at least one weighting when *γ*(*S*) *<* 0. Among the five eligible `siRBench` predictors, the archived MAEs give *γ*({winner}) ≈ 0.0599 pp. The criterion is exact on unrounded losses. The reported gap reflects score precision and measures neither statistical significance nor practical utility.

For two endpoints with opposite signs the tie occurs at *λ* = *d*_*ij*_(0)*/*(*d*_*ij*_(0) − *d*_*ij*_(1)), using the endpoint index as shorthand. We enumerated all ten model pairs, sorted their interior crossings and compared the selected sets on each successive open interval. Only three of six crossings on this path affected first place or the top-two set. We computed Figure 2A from mean losses over exported predictions before rounding the means for Table S21; the algebraic crossing equations are exact on unrounded losses, whereas displayed crossing percentages are rounded. For panel B, we subtracted losses within seeds before rounding.

### S6.3 Margins and reproducibility

Among the three MAE units, the rebuilt M1 minus B4 interval lies entirely inside the historical tolerance only under cluster weighting (− 0.0442 pp, [− 0.4298, +0.3415]). M1 minus M3 also falls within the band for one exploratory precision weighting (+0.0133 pp, [− 0.3813, +0.4079]) using the historical fixed *τ* ^2^ = 0.051497. No endpoint in the report equals the margin, so strict and inclusive equivalence thresholds classify these intervals identically. Neither comparison supports a common practical verdict across all reported rules. For B3 minus B4 (Figure 2B), the nine paired per-seed differences across seeds 101, 103, 107, 109, 113, 127, 131, 137 and 139 are +1.5540, − 0.6706, − 0.3343, +0.0265, − 0.0945, +1.7884, +0.0546, +0.2396, − 1.0590 pp under Equal-Family; +1.4546, +0.2232, − 0.7902, +0.1783, − 0.4660, − 0.6007, − 0.2823, +0.2744, +0.1782 pp under Equal-Row; and − 0.0042, − 0.2051, − 0.5194, − 1.1044, − 0.7300, − 0.8531, − 0.8236, − 0.9715, − 0.3897 pp under Equal-Cluster.

We checked all 1,401,255 exported predictions against 225 fold-level output files. Reconstructing the test sets from the family sizes reproduced every held-out index. Summing, for each record, the number of other folds containing its cluster gave the same minimum purge as the execution report (34,685*/*124,556). These checks establish agreement of the exported outer test assignments and the outer-test-derived minimum deletion count. Runtime inner fitting and validation memberships were not archived row by row during GPU training; instead, `reviewer/reconstruct_arm_c_inner_splits.py` deterministically replays the canonical trainer’s cluster-blocked inner splitter (`random.Random(seed*1009+f*37)`) on `arm_c_splits_manifest.csv.gz`, reconstructing all 45/45 fold–seed splits with zero inner-cluster, outer-cluster, or outer-family overlap (archived as `arm_c_inner_splits_reconstructed_summary.csv`, explicitly labeled reconstructed).

The public numerical extract includes seed-level mean errors for three weighting rules, together with reported contrasts for these rules, singleton omission and precision weighting. The CPU check (`verify_arm_c.py`) reconstructs the five paired intervals under each of the three main rules, checks the midpoint and margin classification of the remaining intervals, and hard-fails on `--verify-splits` or `--oof` if either manifest is absent. The historical row-level replay in Note S3 covers a different panel.

## References

[1] Sicheng He, Cheng Chen, et al. CMsiRNAdb: a database of chemically modified siRNA silencing efficiency for nucleic acid drug design. BMC Bioinformatics, 27:33, 2026. doi: 10.1186/s12859-025-06359-y.

[2] Roman Joeres, David B. Blumenthal, and Olga V. Kalinina. DataSAIL: data splitting against information leakage. Nature Communications, 16:3337, 2025. doi: 10.1038/s41467-025-58606-8.

[3] Alfred Ferrer Florensa, Jose Juan Almagro Armenteros, Henrik Nielsen, Frank Møller Aarestrup, and Philip Thomas Lanken Conradsen Clausen. SpanSeq: similarity-based sequence data splitting method for improved development and assessment of deep learning projects. NAR Genomics and Bioinformatics, 6(3):lqae106, 2024. doi: 10.1093/nargab/lqae106.

[4] Hongxuan Liu, Roman Bushuiev, Ivy Lightheart, Mrunali Manjrekar, Anton Bushuiev, Magdalena Lederbauer, Filip Jozefov, Yinkai Wang, Soha Hassoun, Josef Sivic, James Taylor, Runzhong Wang, David Healey, Tomáš Pluskal, and Connor W. Coley. MassSpecGym in the wild: Uncovering and correcting evaluation pitfalls in AI-driven molecule discovery. arXiv preprint 2606.19624, 2026.

[5] Zahra Khodagholi and Niloofar Yousefi. Representable but unlearned: Encoding rank and the interaction-prediction floor. arXiv preprint 2609.36208, 2026.

[6] Brennan C. Kahan, Fan Li, Andrew J. Copas, and Michael O. Harhay. Estimands in cluster-randomized trials: choosing analyses that answer the right question. International Journal of Epidemiology, 52(1):107–118, 2023. doi: 10.1093/ije/dyac131.

[7] Olivier Binette and Jerome P. Reiter. Improving the validity and practical usefulness of AI/ML evaluations using an estimands framework. arXiv preprint 2406.10366, 2024.

[8] Dimosthenis Tzimotoudis, Antonios Tsiorvas, Panagiotis Alexiou, and Michalis Aivaliotis. siR-Bench: a reproducible benchmark and reference models for siRNA efficacy prediction. Bioinformatics, 42(12):btag819, 2026. doi: 10.1093/bioinformatics/btag819.

[9] R. A. Bailey and Peter J. Cameron. Combinatorics of optimal designs. In Surveys in Combinatorics 2009, volume 365, pages 19–73. Cambridge University Press, 2011.

[10] Koen Jochmans and Martin Weidner. Fixed-effect regressions on network data. Econometrica, 87(5):1543–1560, 2019. doi: 10.3982/ECTA14605.

[11] Yilan Bai, Haochen Zhong, Taiwei Wang, and Zhi John Lu. OligoFormer: an accurate and robust prediction method for siRNA design. Bioinformatics, 40(10):btae577, 2024. doi: 10.1093/bioinformatics/btae577.

[12] Dimosthenis Tzimotoudis, Antonios Tsiorvas, Panagiotis Alexiou, and Michalis Aivaliotis. siR-Bench: datasets, predictions and trained models (version 4). Zenodo, 10.5281/zenodo.23457018, 2026.

[13] Michael Schlichtkrull, Thomas N. Kipf, Peter Bloem, Rianne van den Berg, Ivan Titov, and Max Welling. Modeling relational data with graph convolutional networks. In European Semantic Web Conference (ESWC), pages 593–607, 2018.

[14] Art B. Owen. The pigeonhole bootstrap. The Annals of Applied Statistics, 1(2):386–411, 2007. doi: 10.1214/07-AOAS122.

[15] R. DerSimonian and N. Laird. Meta-analysis in clinical trials. Controlled Clinical Trials, 7(3): 177–188, 1986. doi: 10.1016/0197-2456(86)90046-2

